# Parvalbumin-positive interneurons mediate social recognition memory and social place preference through distinct hippocampal and delta opioid receptor mechanisms

**DOI:** 10.64898/2026.12.23.776016

**Authors:** Rachel S. Clein, Elizabeth Gould

## Abstract

Social cognition encompasses social recognition and the ability to integrate social cues with broader contextual features into multidimensional representations. Although hippocampal area CA2 has been implicated in both processes and is characterized by a relative abundance of parvalbumin-positive (PV+) cells, the contribution of this cell type to social information processing has been underexplored. Here, we used chemogenetic, histological, and pharmacological approaches to investigate inhibitory mechanisms underlying discrete components of social cognition. Our findings highlight a functional distinction between dCA2 and dCA1 PV+ cells and identify dCA2 PV+ cells as critical mediators of both social recognition and social place preference. We demonstrate that optimal levels of delta opioid receptor (DOR) signaling are required for both social memory processes. Further, we show that social recognition and social place preference involve distinct, but overlapping hippocampal mechanisms, and directly implicate dCA2 DOR-PV signaling in social recognition. Collectively, these findings establish a framework for further elucidating how opioid signaling shapes hippocampal circuit function to bind social and contextual information during complex experience.

## Introduction

Adaptive social behavior requires the ability to detect social novelty, discriminate between social partners, and integrate incoming sensory information with other environmental cues into unified representations of social experience. A fundamental component of social cognition involves social recognition, or the ability to discriminate between individuals (Gheusi et al., 1994; Seyfarth & Cheney, 2015). A separate, albeit related, dimension of social cognition involves learned associations between social encounters and related contextual elements, including emotional valence, memories of prior social experiences, and spatial location (Rubin et al., 2014; Clein & Gould, 2026). Because social interactions occur with in specific locations, the ability to bind social and place information is especially critical for sociocognitive functioning. The hippocampus has been implicated in both social recognition (Kogan et al., 2000; Clein & Gould, 2026) and contextual learning (O’Keefe & Nadel, 1978), but whether social recognition and social place associative learning engage overlapping or distinct hippocampal mechanisms has not been clearly demonstrated.

In addition to its well-established role in acquisition, consolidation, and retrieval of social recognition memories (Hitti & Siegelbaum, 2014; Stevenson & Caldwell, 2014; Smith et al., 2016; Meira et al., 2018; Oliva et al., 2020), emerging evidence also implicates hippocampal area CA2 in encoding multiple episodic elements, including social identity, emotional valence, and spatial and temporal information (Mankin et al., 2015; Alexander et al., 2016; Donegan et al., 2020; MacDonald & Tonegawa, 2021; Hassan et al., 2023; Boyle et al., 2024; Kassraian et al., 2024; Radzicki et al., 2024). Unlike neighboring hippocampal subregions, CA2 exhibits a unique cellular, molecular, and physiological profile, and altering these properties can disrupt hippocampal network activity and social recognition (Mercer et al., 2007; Botcher et al., 2014; Kohara et al., 2014; Dudek et al., 2016; Boehringer et al., 2017; Alexander et al., 2018, 2025; Brown et al., 2020; He et al., 2021a; Piskorowski & Chevaleyre, 2023; Radzicki et al., 2023). Area CA2 acts as a critical node for social information processing by integrating its extensive intrahippocampal projections with neuromodulatory input from extrahippocampal regions that target both excitatory and inhibitory neurons (Pimpinella et al., 2021; Robert et al., 2021). The dorsal CA1 (dCA1) is a primary target of dCA2 (Kohara et al., 2014), and although this region is not necessary for social recognition (Meira et al., 2018; Oliva et al., 2020), emerging evidence suggests that coordinated activity between dCA2 and its dCA1 projections enable multidimensional representations of social experience (Brown et al., 2020; MacDonald & Tonegawa, 2021; Kassraian et al., 2024; Radzicki et al., 2024). Neuronal ensemble activity in dCA1 has also been implicated in binding distinct dimensions of socio-contextual experience, including social identity and reward expectation, and are thought to encode the spatial location in which aversive social experiences occur (Kong et al., 2023; Kassraian et al., 2024; La Greca et al., 2026). Additionally, dCA1 pyramidal neurons dynamically respond to conspecific location and changes in distance between self and other social partners (Danjo et al., 2018; Sarel et al., 2022; Zhang et al., 2024). Taken together, these findings suggest that interactions among dCA2 and dCA1 support the integration of social and contextual information, though the precise mechanisms that enable learned associations between environmental features and social experience remain poorly understood.

One proposed mechanism involves parvalbumin-positive (PV+) interneurons, a class of fast-spiking inhibitory cells that provide extensive perisomatic inhibition over hippocampal principal cells (Topolnik & Tamboli, 2022).

PV+ cells are thought to support learning and memory by regulating the timing and probability of action potentials among principal neurons (Topolnik & Tamboli, 2022). Additionally, PV+ interneuron activity orchestrates hippocampal network oscillations, including high frequency gamma rhythm and sharp-wave ripples (SWRs) (Stark et al., 2014; Topolnik & Tamboli, 2022; Hadler et al., 2024), which have been linked to both social (Oliva et al., 2020; Tao et al., 2022; Laham et al., 2024) and place memory (Ognjanovski et al., 2017; Vancura et al., 2023). Given the established role of PV+ cells in controlling synchronous network activity and the importance of network oscillations and interregional synchrony in binding episodic elements of experience (Ognjanovski et al., 2017; Xia et al., 2017; Topolnik & Tamboli, 2022), it is possible that CA2 PV+ cells are especially relevant for social place associative learning. However, despite the relative abundance of PV+ cells in CA2 (Mercer et al., 2012; Botcher et al., 2014) and importance of area CA2 in social information processing (Clein & Gould, 2026), the contribution of CA2 PV+ cell activity to social cognition remains largely unexplored.

Within the hippocampus, opioid signaling is an important mediator of activity in inhibitory circuits (Nasrallah et al., 2015; He et al., 2021b; Caccavano et al., 2025). Delta opioid receptors (DORs) are predominately expressed by PV+ interneurons (Erbs et al., 2012), and DOR activation blocks PV+ signaling by suppressing GABA release (Piskorowski & Chevaleyre, 2013; He et al., 2021b). Pharmacological blockade of DORs in CA2 (Leroy et al., 2017) or genetic deletion of CA2 DORs can disrupt social recognition (Domínguez et al., 2019), and DOR-mediated inhibition of CA2 PV+ cells has been indirectly implicated in social recognition (Leroy et al., 2017, 2022; Loisy et al., 2022, 2023; Rey et al., 2022). However, the potential role of DOR activation on social place associative learning, as well as the functional relationship between DOR signaling and CA2 PV+ cells during social experience has not been fully characterized.

Here, we used a battery of social recognition tests and a social place preference paradigm, which provides a behavioral readout of social associative learning (Cunningham et al., 2006; Monari et al., 2024), to characterize CA2 and dCA1 PV+ cell involvement in distinct components of social cognition. We combined behavioral and chemogenetic approaches with complementary histological analyses to reveal disparate contributions of CA2 and dCA1 in social cognition. While our pharmacological manipulations demonstrated that CA2 DOR signaling is involved in social recognition and social place preference, subsequent integrated chemogenetic and pharmacological experiments suggest that social recognition and social place preference require separate hippocampus-dependent mechanisms.

## Results

### Chemogenetic inhibition of PV+ cells in dCA2, but not dCA1, impairs long-term social recognition

To explore the role of dCA2 PV+ cells in social information processing, we performed bilateral stereotaxic injections of either Cre-dependent inhibitory DREADD virus (dCA2-Gi) or control virus (dCA2-Ctrl) in adult PV-Cre mice (Fig.1A). After sufficient time for viral expression, mice underwent behavioral testing to assess social and nonsocial recognition (Fig.1B). The density of mCherry+ cells in dCA2 was similar between groups, indicating comparable viral transduction in dCA2-Ctrl and dCA2-Gi mice (Table S1). CNO efficacy was verified with immunolabeling for cFos and pPDH, markers for neuronal activation and inactivation, respectively (Fig.S1A-E).

**Figure 1.**
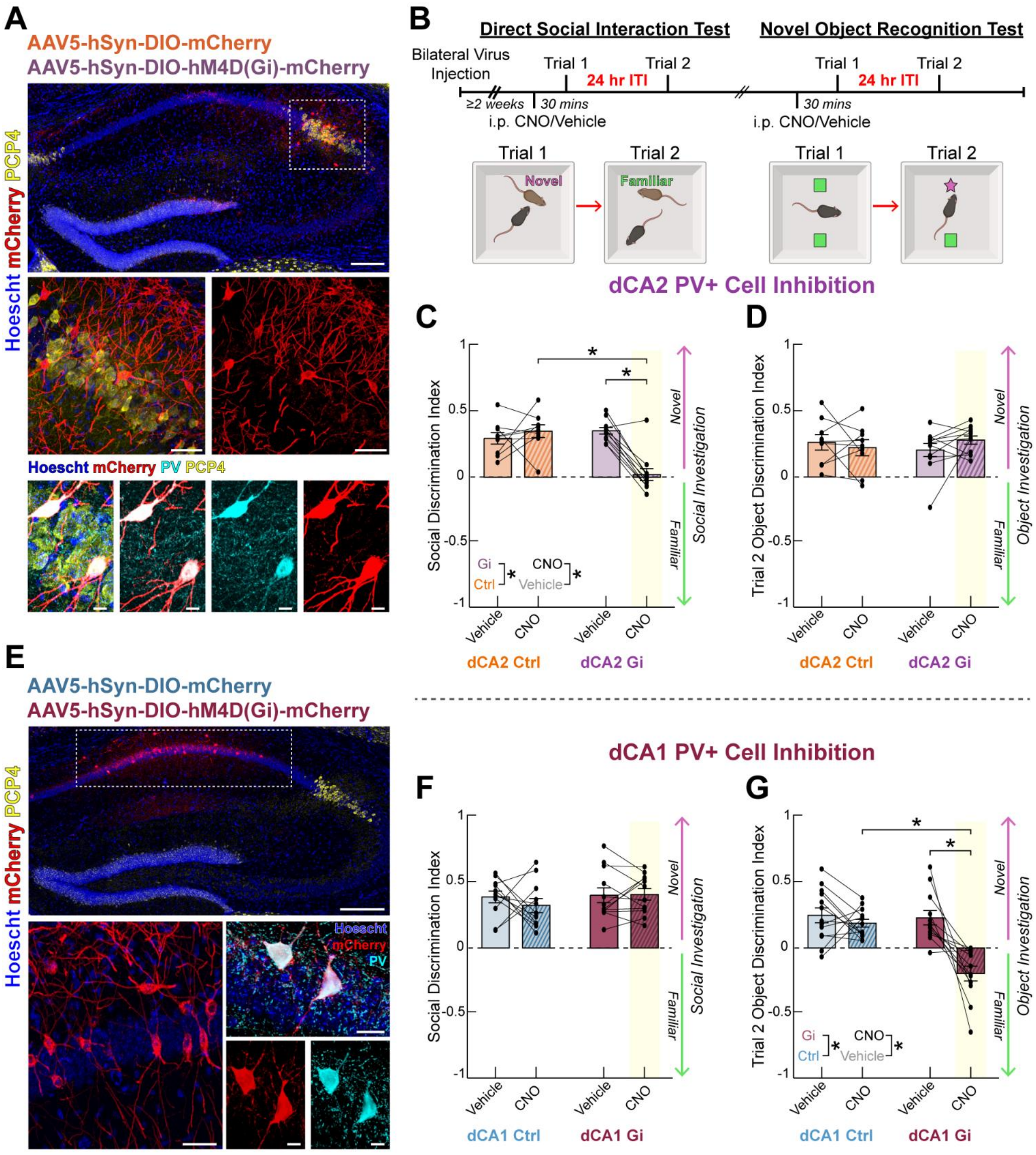
Chemogenetic inhibition of PV+ cells in the dCA2, but not dCA1, impairs social recognition. **A**. To selectively inhibit dCA2 PV+ cells, PV-Cre mice received stereotaxic injections of either a Cre-dependent inhibitory DREADD virus (dCA2 Gi) or control virus (dCA2 Ctrl). Top: Confocal image of coronal section illustrating viral-induced expression of mCherry localized to dCA2 (delineated with PCP4+ labeling; dashed box). Scale bar = 200 µm. Middle: Confocal image of Gi-mCherry+ expression in dCA2. Scale bar = 50µm. Bottom: High magnification confocal image demonstrating viral infection in dCA2 PV+ cells. Scale bar = 20 µm. **B**. Timeline of behavioral testing. A direct social interaction task (DSIT) with a 24-hour inter-trial interval (ITI) was used to assess long-term social recognition, and the novel object recognition task (NORT) was used to assess long-term nonsocial recognition. **C**. dCA2 PV+ cell inhibition prior to Trial 1 of the DSIT resulted in significantly lower social discrimination indices (dCA2 Ctrl n = 9; dCA2 Gi n = 11). Values above 0 reflect higher investigation times during Trial 1. **D**. dCA2 PV+ cell inhibition did not affect Trial 2 object discrimination indices (dCA2 Ctrl n = 9; dCA2 Gi n = 11). Values above 0 reflect higher investigation times of the novel object. **E**. A separate cohort of PV-Cre mice received bilateral virus injections of either Cre-dependent inhibitory DREADD virus (dCA1 Ctrl) or Cre-dependent inhibitory DREADD virus (dCA1 Gi) targeting dCA1. Top: Confocal image illustrating viral-induced expression of mCherry in dCA1 (delineated by dashed box). Scale bar = 200 µm. Bottom left: Confocal image of Gi-mCherry+ expression in dCA1. Scale bar = 50 µm. Bottom right: mCherry+/PV+ co-labeling in dCA1. Scale bar = 20 µm. **F**. dCA1 PV+ cell inhibition did not impair social recognition (dCA1 Ctrl n = 11; dCA1 Gi n = 12). **G**. dCA1 PV+ cell inhibition reduced object discrimination indices (dCA1 Ctrl n = 13; dCA1 Gi n = 12). Data points represent individual mice. In panels C, D, F, and G, lines connect repeated measures from the same mouse. Significant main effects are indicated within relevant panels, and asterisks indicate significant post hoc comparisons (\**p*<0.05). Data are presented as mean ± SEM. See Tables S1, S2, and S4 for related statistical analyses.

We used the innate social novelty preference of mice to assess social recognition with a long-term (24-hour inter-trial interval; ITI) direct social interaction test (DSIT). Chemogenetic inhibition of dCA2 PV+ cells during a novel social encounter impaired subsequent social recognition, as evidenced by significantly lower social discrimination indices in dCA2 Gi mice treated with CNO prior to Trial 1 (Fig.1C). CNO administration did not affect locomotion in dCA2 Ctrl or dCA2 Gi mice (Fig.S1F,G). Additionally, CNO administration before Trial 1 did not affect novel investigation time, but dCA2 Gi+CNO mice spent significantly more time investigating a familiar social stimulus, relative to dCA2 Gi mice treated with vehicle (Fig.S2A).

Because DREADD-mediated effects of systemic CNO administration can persist for approximately 8-10 hours (Alexander et al., 2009; Campbell & Marchant, 2018), we timed CNO administration to selectively disrupt social memory acquisition and consolidation, or retrieval (Fig.S2). Chemogenetic inhibition of dCA2 PV+ cells across all three phases resulted in increased investigation time of the familiar stimulus mouse during Trial 2 but did not affect novel mouse investigation time (Fig.S2B). CNO administration prior to Trial 2 alone had no effect on investigation time, suggesting that chemogenetic inhibition during exposure to a familiar social partner had no effect on social recognition (Fig.S2C). Taken together, these results suggest that dCA2 PV+ cell activity during novel social encounters supports social memory acquisition and consolidation but is not required for retrieval after a 24-hour ITI.

To determine if dCA2 PV+ cells are also required for nonsocial recognition, we tested object memory with the novel object recognition task (NORT). Chemogenetic inhibition of dCA2 PV+ cells had no effect on object investigation time in Trial 1 or Trial 2 (Table S1) and did not affect object discrimination indices in Trial 1 (Table S1) or Trial 2 (Fig.1D). Thus, dCA2 PV+ cell inhibition impaired social recognition without disrupting object memory function.

We next performed a series of parallel experiments in dCA1, a primary target of dCA2 (Kohara et al., 2014) to determine if this role was unique to dCA2 PV+ cells. A separate cohort of PV-Cre mice were injected with either Cre-dependent control virus (dCA1-Ctrl) or Cre-dependent inhibitory DREADD virus (dCA1-Gi; Fig.1E). Consistent with previous reports (Deng et al., 2019), we found that selective inhibition of dCA1 PV+ cells did not impair long-term social recognition (Fig.1F) and had no effect on social investigation time in the DSIT (Table S2). However, dCA1-Gi mice treated with CNO prior to Trial 1 of the NORT had significantly lower Trial 2 object discrimination indices (Fig.1G) and reduced novel object investigation time (Table S2,S4). dCA1 PV+ cell inhibition did not alter investigation time during Trial 1 of the NORT (Table S2), indicating deficits in nonsocial novelty discrimination, rather than a deficit in general exploratory behavior.

### Chemogenetic inhibition of dCA2 PV+ cells prevents social discrimination

Given that social recognition deficits were observed with PV+ cell inhibition in dCA2, but not in dCA1, we conducted three short-term (10-minute ITI) social recognition assays in dCA2-Ctrl and dCA2-Gi mice to better understand the effect of dCA2 PV+ cell inhibition on sociocognitive function. We used a two-trial social choice task to directly assess sociability and short-term social recognition (Fig.S3A). dCA2 PV+ cell inhibition did not alter sociability (Fig.S3B), but dCA2 Gi+CNO mice failed to discriminate between novel and familiar social stimuli (Fig.S3C). Taken together with results from the DSIT and NORT, these findings suggest that inhibition of dCA2 PV+ cells impairs both short- and long-term social recognition, while sparing sociability and nonsocial recognition.

Lower discrimination indices in social choice assays may reflect changes in social novelty preference rather than social recognition deficits. To explore this possibility, we conducted two variations of serial social habituation-dishabituation tasks (Fig.S4). In the five-trial social habituation-dishabituation task, mice in all groups demonstrated a progressive reduction in social investigation time across four presentations of the same social stimulus (Fig.S4B;Table S1,S4). We also quantified a trial 1 (novel) vs. trial 4 (familiar) discrimination index and found that all mice had positive discrimination indices, indicating a reduction in investigation time after repeated exposures interleaved with short ITIs (Fig.S4C), These findings suggest that inhibition of dCA2 PV+ cells does not impair social novelty detection or the ability to habituate to a social stimulus. We next assessed whether dCA2 PV+ cell inhibition affects social dishabituation by quantifying a trial 5 (novel) vs. trial 4 (familiar) discrimination index. T5 vs. T4 discrimination indices for Gi+CNO mice were higher than controls, suggesting that they investigated the first novel mouse more than the second novel mouse presented after four presentations of the same mouse (Fig.S4D). Controls showed comparable investigation times during trials 1 and 5, indicating that novelty discrimination was not disrupted after serial presentations of the first mouse (Fig.S4B,E). However, Gi+CNO mice failed to recognize the second mouse as novel after habituation to the first mouse (Fig.S4B,E). Together, these results indicate that social dishabituation is attenuated by dCA2 PV+ cell inhibition.

Social recognition memories are sensitive to retroactive interference during early consolidation (Perna et al., 2015). In nonsocial learning, hippocampal PV+ cells are thought to support discrimination ability by preventing memory interference (Donato et al., 2015; Xia et al., 2017). To assess whether dCA2 PV+ cells play a similar role in social recognition, we used a three-trial cagemate interference task in which a competing social stimulus is introduced during the presumptive consolidation window immediately following a novel social encounter (Fig.S4F). In this modified version of the task, we introduced a familiar cagemate as the interfering social stimulus (Trial 2). dCA2 PV+ cell inhibition did not affect cagemate investigation time (Fig.S4G) nor novelty preference (Fig.S4H). However, dCA2 Gi+CNO mice spent significantly more time investigating a familiar social stimulus after the cagemate interference trial (Fig.S4G,I; Table S1,S4). Collectively, evidence from these short-term social recognition assays demonstrates that dCA2 PV+ cell inhibition does not disrupt social novelty preference but instead prevents dishabituation and increases susceptibility to memory interference.

### Chemogenetic inhibition of dCA2 and dCA1 PV+ cells impairs social place preference

Hippocampal PV+ cells have previously been implicated in the ability to form integrated representations of nonsocial multidimensional experiences (Donato et al., 2015; Ognjanovski et al., 2017; Xia et al., 2017) but it is unclear whether hippocampal PV+ cells mediate the ability to bind social and place information. To investigate this possibility, we used a modified conditioned social place preference paradigm (SPP) wherein mice learned to associate one chamber with social stimuli (social chamber) and the other with social isolation (nonsocial chamber) (Fig.2A). Successful social place preference learning is defined as increased preference for the social over the nonsocial chamber after training, as social experience is more rewarding than periods of isolation (Harda et al., 2022). Prior to SPP training, mice generally exhibited neutral chamber preference (Fig.2B-2E, Fig.S5A). After four days of training, when given a choice between either chamber, control mice preferred the chamber that was previously paired with cagemates over the nonsocial chamber (Fig.2B,C), indicating an ability to form learned associations between social experiences and place information.

**Figure 2.**
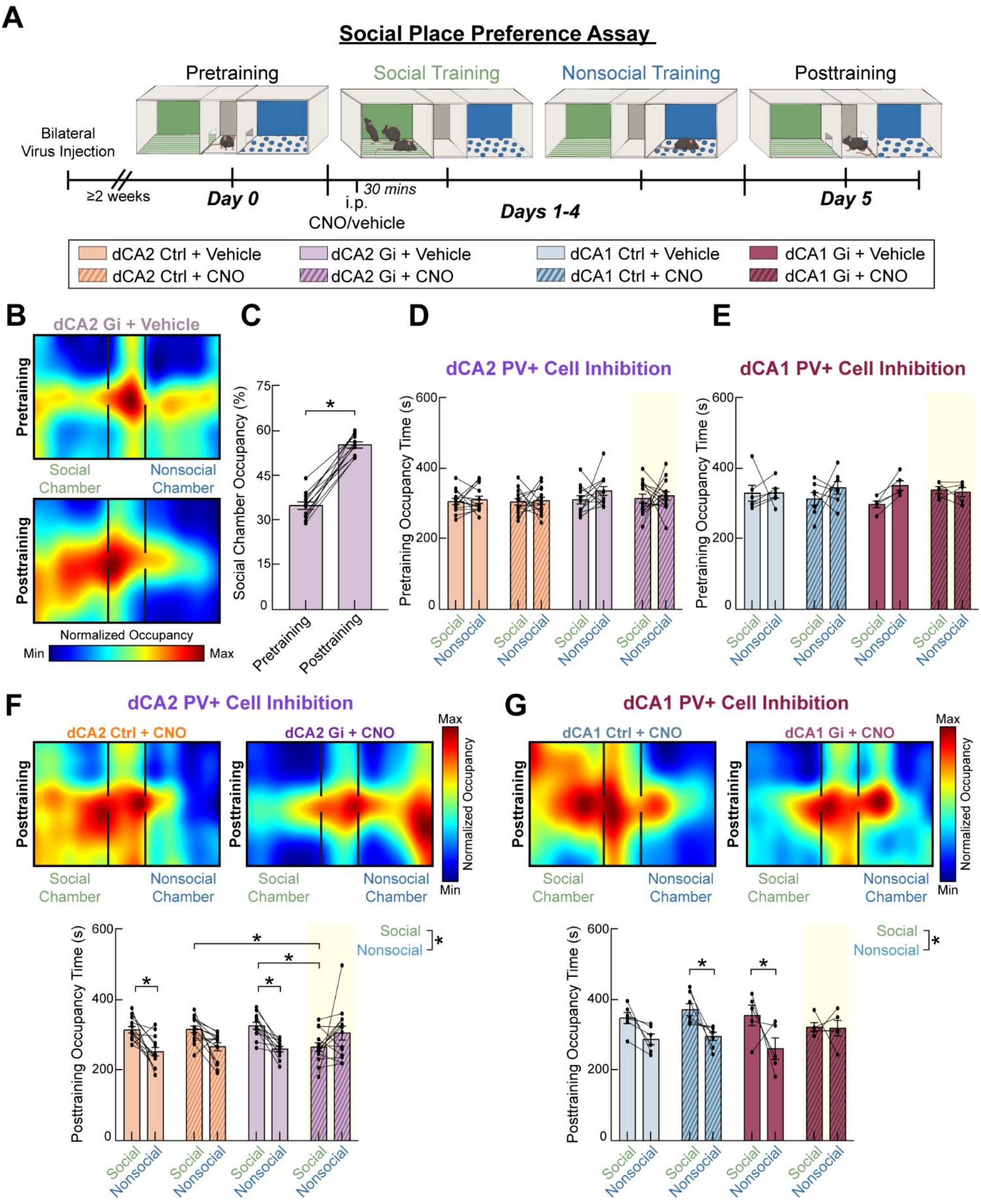
Chemogenetic inhibition of PV+ cells in the dCA2 or dCA1 disrupts social place preference. **A.** Timeline of behavioral testing. To probe social place associative learning, mice underwent a modified social place preference assay (SPP). Time spent in each chamber during pretraining testing and posttraining testing was used to assess changes in chamber preference before and after training. **B.** Top: Heatmap of chamber occupancy during pretraining in a control (dCA2 Gi+Vehicle) mouse. Bottom: Heatmap of chamber occupancy during the posttraining test in the same mouse. **C.** In controls (dCA2 Gi+Vehicle, n = 12), SPP training led to a significant increase in the proportion of time spent in the social chamber. **D:** Mice in all dCA2 groups (dCA2 Ctrl and dCA2 Gi) showed no preference for either chamber prior to training (dCA2 Ctrl+Vehicle n = 13; dCA2 Ctrl+CNO n = 14; dCA2 Gi+Vehicle n = 12; dCA2 Gi+CNO n = 14). **E.** Mice in all dCA1 groups (dCA1 Ctrl and dCA1 Gi mice) showed no preference for either chamber prior to testing. (dCA1 Ctrl+Vehicle n = 6; dCA1 Ctrl+CNO n = 7; dCA1 Gi+Vehicle n = 5; dCA1 Gi+CNO n = 5). **F.** Top: Heatmap of chamber occupancy during posttraining testing for dCA2 mice. Left: dCA2 Ctrl+CNO. Right: dCA2 Gi+CNO. Bottom: Unlike controls, dCA2 Gi+CNO mice did not show a preference for the social chamber during posttraining testing, and spent significantly less time in the social chamber, indicating impaired ability to pair social experience with place. (dCA2 Ctrl+Vehicle n = 13; dCA2 Ctrl+CNO n = 14; dCA2 Gi+Vehicle n = 12; dCA2 Gi+CNO n = 14). **G:** Top: Heatmap of chamber occupancy during posttraining testing for dCA1 mice. Left: dCA1 Ctrl+CNO. Right: dCA1 Gi+CNO. Bottom: While dCA1 Ctrl+CNO and dCA1 Gi+Vehicle spent significantly more time in the social chamber during posttraining testing, dCA1 Gi+CNO mice had no chamber preference. (dCA1 Ctrl+Vehicle n = 6; dCA1 Ctrl+CNO n = 7; dCA1 Gi+Vehicle n = 5; dCA1 Gi+CNO n = 5). Data points represent individual mice, and lines connect repeated measures from the same mouse. Significant main effects are indicated within relevant panels, and asterisks indicate significant post hoc comparisons (\**p*<0.05). Data are presented as mean ± SEM. See Tables S1, S2, and S4 for related statistical analyses.

After four days of SPP training, dCA2 control animals spent more time in the social chamber during posttraining testing (Fig.2F), even when CNO was administered prior to the posttraining test alone (Fig.S5B). However, chemogenetic inhibition of dCA2 PV+ cells during SPP training resulted in decreased preference for the social chamber during posttraining testing (Fig.2F), suggesting an impaired ability to form social place associative memories. Accordingly, the time spent in the social chamber did not increase after training, as evidenced by significantly lower social chamber index values in dCA2 Gi mice administered CNO during SPP training (Fig.S5C). Similar to our long-term social recognition experiment, we found that chemogenetic inhibition of dCA2 PV+ cells during presumptive retrieval of social place associative memories had no effect on posttraining performance (Fig.S5B,D).

As with dCA2 PV+ cell inhibition, chemogenetic inhibition of dCA1 PV+ cells during SPP training days disrupted posttraining performance. Although there were no significant effects of CNO treatment or virus type on chamber index values in dCA1 (Table S2), we found that, unlike dCA1 control mice, dCA1 Gi+CNO mice showed no preference for the social chamber during posttraining testing (Fig.2G). This suggests that activation of both dCA1 and dCA2 PV+ cells is required for social place preference. These results stand in contrast to social recognition, which is impaired by chemogenetic inhibition of dCA2, but not dCA1, PV+ cells (Fig.1).

### Distinct behavioral experiences differentially recruit PV+ and PV- populations in dCA2 and dCA1

Because we found that PV+ cell inhibition in dCA2 and dCA1 alters performance on social memory tasks, we next used cFos immunolabeling as a proxy for neuronal activation in dCA2 and dCA1 PV+ cells across different stages of the social recognition and social place preference tasks (Fig.3).

**Figure 3.**
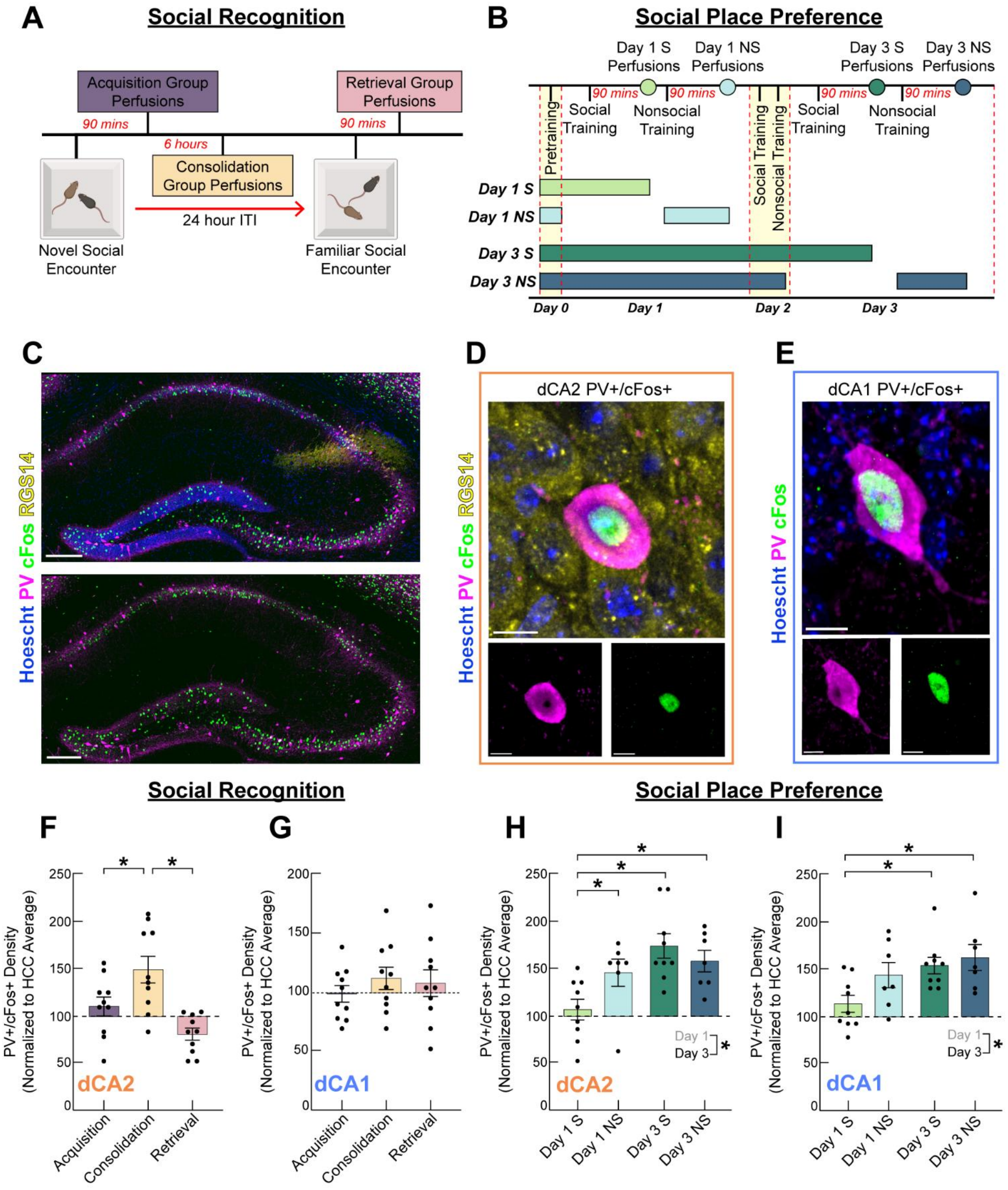
Direct social interaction and social place preference training are associated with distinct temporal patterns of cFos labeling in dCA2 and dCA1 PV+ cells. **A.** Timeline of experimental approach for assessing neuronal activation across discrete phases of social recognition. Mice were perfused 90 minutes after a novel social encounter (acquisition group; n = 10), 6 hours after a novel social encounter (consolidation group; n = 10), or 90 minutes after a familiar social encounter (retrieval group; n = 10). **B.** Timeline of experimental approach for assessing neuronal activation during social place preference training. Mice were perfused at distinct timepoints during the SPP paradigm to explore the effects of training chamber (social vs. nonsocial), training experience (single vs. multiple experiences) and their interaction on neuronal activation (day 1 social group n = 9; day 1 nonsocial n = 7; day 3 social n = 9; day 3 nonsocial = 7). **C.** Confocal image of coronal section through the dorsal hippocampus labeled with PV, cFos, and RGS14 from a mouse perfused 90 minutes after a novel social encounter. Scale bar = 200 µm. **D.** High magnification image of a PV+/cFos+ cell in dCA2. Scale bar = 10 µm. **E.** High magnification image of a PV+/cFos+ cell in dCA1. Scale bar = 10 µm. **F.** In dCA2, PV+/cFos+ cell density was significantly increased in mice perfused 6 hours after a novel social encounter. **G.** In dCA1, social interaction did not affect PV+/cFos+ density. **H.** In dCA2, PV+/cFos+ cell density during SPP training. PV+/cFos+ density increased with experience, and this effect was dependent on the training chamber. **I.** In dCA1, PV+/cFos+ density was modulated by training day but not training chamber. Data points represent individual mice. For H and I, significant main effects are indicated within the figure panel, and significant post hoc comparisons are indicated with an asterisk (*p<0.05). Data are presented as mean ± SEM. See Tables S3 and S4 for related statistical analyses.

To explore changes in PV+ cell activation across presumptive social memory acquisition, consolidation, and retrieval, we perfused mice at three distinct timepoints relative to a novel social exposure (Fig.3A). In dCA2, PV+/cFos+ density was highest during presumptive social memory consolidation (Fig.3F). This phase-specific increase is consistent with the social memory deficits observed following chemogenetic inhibition of dCA2 PV+ cells during presumptive social memory acquisition and consolidation (Fig.1,Fig.S2-S4). Conversely, dCA1 PV+/cFos+ labeling was unaffected by social investigation (Fig. 3G), in line with our finding that dCA1 PV+ cell inhibition does not influence social recognition (Fig.1F).

We performed a parallel experiment to investigate whether SPP training chamber and training experience differentially modulate dCA2 and dCA1 PV+ cell activity during SPP training (Fig.3B). Training experience significantly increased PV+/cFos+ cell density in both dCA2 and dCA1, but this effect was most prominent in mice exposed to the social, rather than nonsocial, chamber (Fig.3H,I). We found that neither social nor place novelty increased cFos labeling in dCA1 and dCA2 PV+ cells (Fig. S6A-H), but a single nonsocial training session was associated with higher PV+/cFos+ labeling in dCA1 and dCA2, relative to mice perfused from the home cage or after novel place exposure (Fig.S7A,B).

PV+ cell activity influences hippocampal circuits through connections with other inhibitory interneurons and principal cells (Topolnik & Tamboli, 2022). Thus, we next quantified cFos labeling in dCA1 and dCA2 PV- cells across behavioral conditions (Fig.S8). While some dCA2 RGS14+ cells expressed cFos (Fig.S8A), the majority did not, in line with previous reports of low cFos expression in CA2 pyramidal cells (Pimpinella et al., 2021). Although we did not systematically investigate the identity of all cFos+ cells, the PV-/cFos+ cells in dCA2 likely represent a heterogenous population of some pyramidal cells and other inhibitory interneurons. Novel social exposure increased the number of PV- cells labeled with cFos in dCA2 (Fig. S8B) and dCA1 (Fig.S8E), as reported previously (Diethorn et al., 2026; Pimpinella et al., 2021). However, while dCA2 PV-/cFos+ cell density selectively increased with novel social, but not place, exposure (Fig.S6I), dCA1 PV-/cFos+ cell density was enhanced by both novel social and novel place exposure (Fig.S6J).

While PV+/cFos+ density in both CA2 and dCA1 was lowest after a single social chamber training session (Fig. 3H,3I), there were differential effects of training experience and training chamber on dCA2 and dCA1 PV- cells. In dCA2, PV-/cFos+ cell density was significantly affected by the training chamber alone (Fig. S8C), while dCA1 PV-/cFos+ density was instead affected by training day and the interaction between training day and training chamber (Fig.S8F). As this indirectly suggests that dCA2 and dCA1 PV- cells differentially respond to multiplexed social and place information, we next investigated how SPP training chamber, rather than exposure to a novel place alone, affects PV-/cFos+ density in dCA2 and dCA1.

dCA2 PV-/cFos+ expression increased in response to a single SPP training session, regardless of training chamber, but was not significantly altered after novel place exposure (Fig.S7C). Relative to homecage controls, we found a significant increase in dCA1 PV-/cFos+ density after both novel place exposure and a single SPP training session in either training chamber (Fig.S7D). Thus, differences in cFos labeling may reflect distinct functional contributions of dCA1 and dCA2 during SPP. This pattern of results suggests that putative pyramidal neurons in dCA1 are selectively activated by novel place information while dCA2 neurons are sensitive to both social and place related aspects of experience, in line with previous work (Alexander et al., 2016; Kassraian et al., 2024; Mankin et al., 2015). Further, the low PV+/cFos+ density alongside elevated PV-/cFos+ density in both dCA1 and dCA2 after a single SPP training session suggests an inverse relationship PV+ cell and PV- cell activation during early SPP learning. This pattern may reflect PV+ cell mediated shifts in hippocampal network dynamics observed in nonsocial learning (Donato et al., 2015; Karunakaran et al., 2016; Topolnik & Tamboli, 2022; Vancura et al., 2023; Xia et al., 2017).

### dCA2 DOR signaling is required for social recognition and social place preference, but not object memory

While DOR-mediated opioid signaling has been implicated in both social and nonsocial learning (Le Merrer et al., 2013; Leroy et al., 2017, 2022; Singh & Iyengar, 2025), it is unclear whether DOR activation directly mediates long-term social recognition and social place preference. We explored the effects of systemic DOR blockade on social information processing by administering the selective DOR antagonist naltrindole to adult C57 mice. Systemic naltrindole treatment impaired both short-term and long-term social recognition, novel object recognition, and prevented social place preference learning (Fig.4, Fig.S9A,C). It is unlikely that these results are the related to global impairment, as naltrindole did not affect sociability or locomotion (Fig.S9B,D,E).

**Figure 4.**
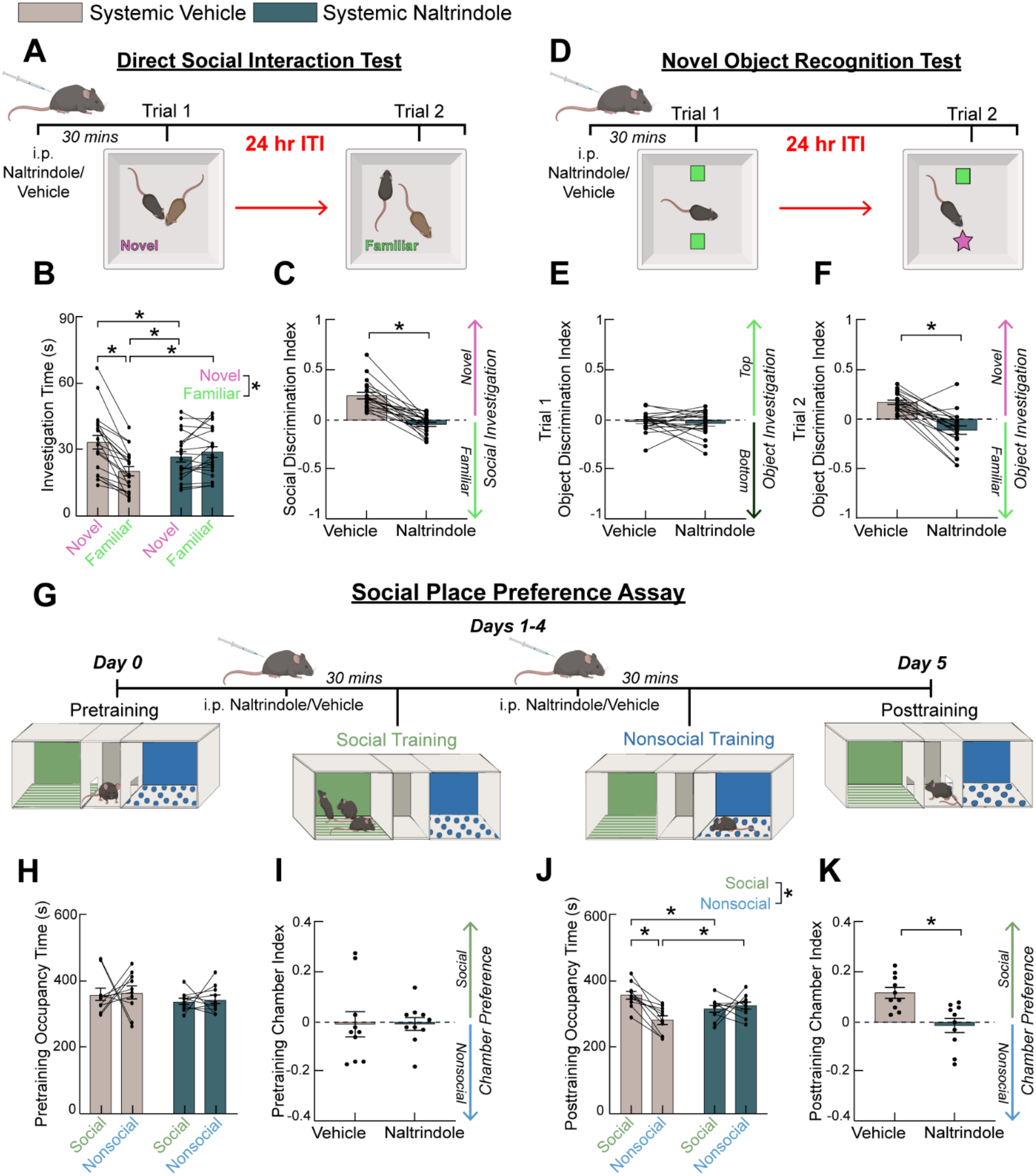
Systemic DOR blockade impairs social and nonsocial recognition, and social place preference. **A.** Timeline of naltrindole treatment and testing for social recognition using the DSIT with a 24 hr ITI. **B.** Investigation time during Trial 1 (Novel) and Trial 2 (Familiar). Naltrindole reduced investigation of a novel social stimulus and increased investigation of a familiar social stimulus (n = 20). **C.** DOR blockade reduced social discrimination indices. **D.** Timeline of drug treatment and testing for object recognition using the NORT with a 24-hour ITI. **E.** DOR blockade did not affect Trial 1 object discrimination indices (n = 20). **F.** DOR blockade significantly lowered Trial 2 object discrimination indices. **G.** Timeline of naltrindole treatment and social place preference testing. **H.** During pretraining testing, neither group showed a preference for either chamber (Vehicle n = 10; Naltrindole n = 10). **I.** There were no differences in pretraining chamber indices between groups. **J.** DOR blockade during SPP training altered posttraining chamber occupancy time such that no social preference was observed. **K.** Posttraining chamber indices were significantly higher in mice treated with vehicle. Significant main effects are indicated in individual figure panels. Lines connect repeated measures from the same mouse. Significant post hoc comparisons are indicated with asterisks (*p<0.05). Data are presented as mean ± SEM. See also Tables S2 and S4 for related statistical analyses.

Because systemic naltrindole likely blocks DORs throughout the brain (Portoghese et al., 1988), we explored the influence of CA2-specific DOR blockade by infusing naltrindole through bilateral cannula targeting dCA2 in adult C57 mice (Leroy et al., 2017). We verified cannula location with histology and confirmed that infusions were localized to dCA2 (Fig.S10A). Similar to systemic DOR blockade, intracranial delivery of naltrindole impaired short-term social recognition without affecting locomotion or sociability (Fig.S10B-F). Likewise, dCA2-targeted infusions of naltrindole impaired long-term social recognition, without affecting behavior during the sociability trial (Fig.5A-C). In contrast to systemic naltrindole administration, blockade of dCA2 DORs did not impair novel object recognition (Fig.5D-F). This pattern of results mirrors those observed with chemogenetic inhibition of dCA2 PV+ cells (Fig.1). dCA2 DOR blockade also attenuated social place preference (Fig.5G-K). During posttraining testing, mice infused with naltrindole during SPP training did not show a preference for either chamber (Fig.5K) but spent significantly more time in the nonsocial chamber than vehicle-treated controls (Fig.5J).

**Figure 5.**
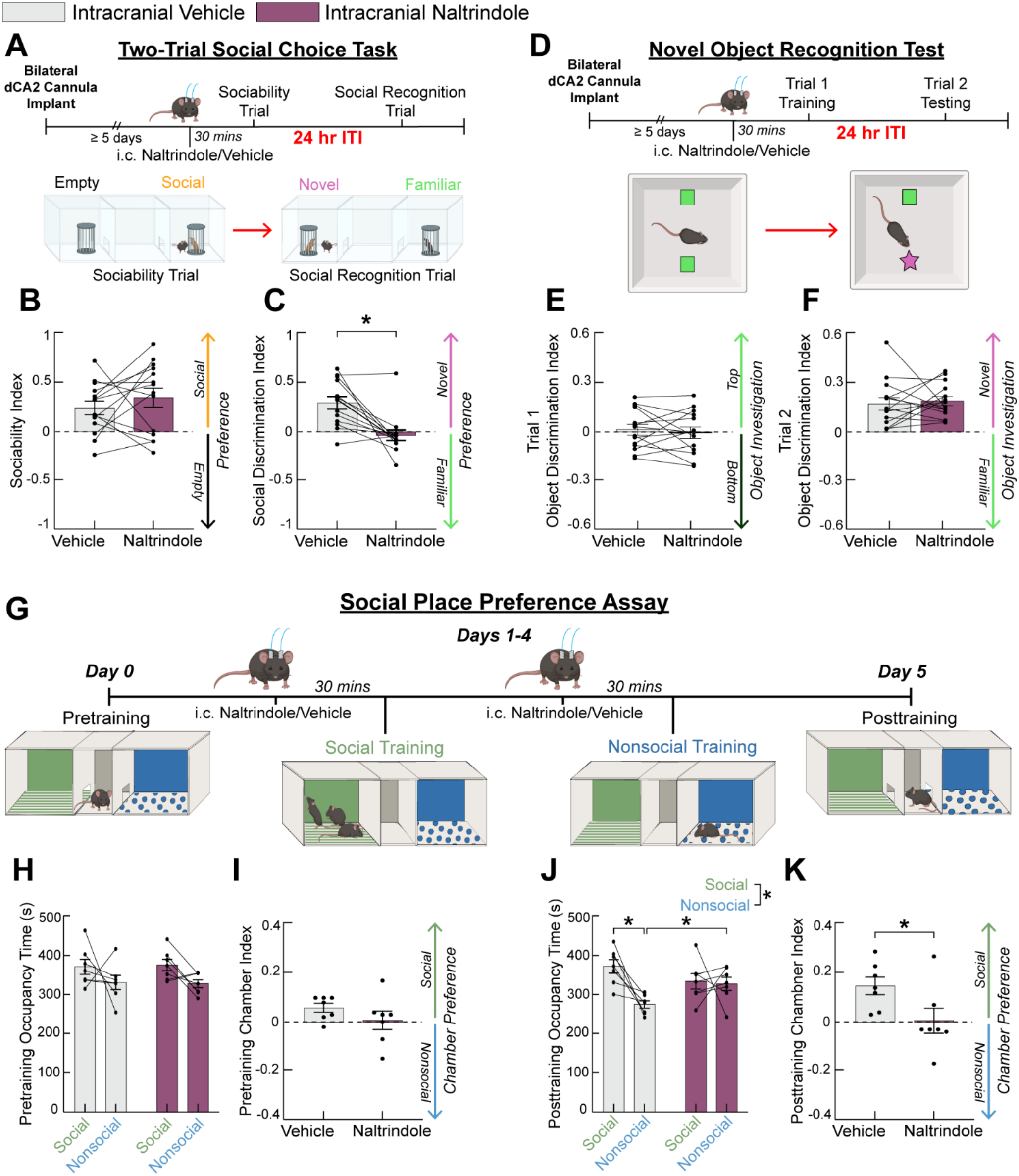
dCA2-targeted DOR blockade inhibits social, but not nonsocial, recognition and social place preference. **A.** Timeline of dCA2 naltrindole infusion and the two-trial social choice task with a 24 hour ITI used to assess sociability and long-term social recognition. **B.** dCA2 DOR blockade did not impair sociability (n = 14). **C.** dCA2 DOR blockade reduced social discrimination indices. **D.** Timeline of dCA2 naltrindole infusions and the NORT with a 24-hour ITI. **E.** Trial 1 object discrimination indices were not affected by dCA2 DOR blockade (n = 14). **F.** dCA2 DOR blockade did not impair Trial 2 object discrimination indices. **G.** Timeline of dCA2 naltrindole infusions and the SPP assay. **H.** During pretraining testing there were no significant differences between groups, and mice did not show a preference for either chamber. (i.c vehicle n = 7; i.c. naltrindole n = 7). **I.** Pretraining chamber indices did not differ between groups. **J.** dCA2 DOR blockade during SPP training altered posttraining chamber occupancy time. **K.** dCA2 DOR blockade impaired social place preference. Significant main effects are indicated in individual figure panels. Lines connect repeated measures from the same mouse. Significant post hoc comparisons are indicated with asterisks (*p<0.05). Data are presented as mean ± SEM. See also Tables S2 and S4 for related statistical analyses.

In the dCA2, release of the endogenous opioid enkephalin from vasoactive intestinal peptide expressing interneurons (VIP+ cells) is required for social recognition (Leroy et al., 2022). Thus, we also quantified cFos+ labeling in dCA1 and dCA2 VIP+ cells during different phases of social recognition testing and social place preference training (Fig.S11). We found that dCA2 and dCA1 VIP+/cFos+ labeling was increased in mice perfused immediately after a novel social encounter (Fig.S11C,D). These results are consistent with previous work demonstrating that dCA2 VIP+ activity increases during novel social interaction (Leroy et al., 2022).

While PV+/cFos+ labeling in both dCA2 and dCA1 was higher on day 3, compared to day 1, of social place preference training (Fig.3H,I), VIP+/cFos+ density showed the converse (Fig.S11E,F), indicative of a potential inverse relationship between VIP+ cell activity and PV+ cell activity. As previous work has demonstrated that hippocampal VIP+ cells release the endogenous opioid enkephalin (Leroy et al., 2022), which inhibits PV+ cells (Piskorowski & Chevaleyre, 2013; Caccavano et al., 2025), these results raise the possibility that dCA2 DOR signaling influences social information processing by modulating PV+ cell activity.

### Social recognition and social place preference involve distinct PV+ cell and DOR mechanisms

To test the possibility that DOR signaling modulates social information processing by inhibiting dCA2 PV+ cells, we attempted to override the effects of DOR agonism with simultaneous chemogenetic activation of dCA2 PV+ cells. Adult PV-Cre mice underwent surgery to inject a Cre-dependent excitatory DREADD virus (dCA2-Gq mice) and implant bilateral cannula (Fig.6A,B) to manipulate dCA2 DOR-PV signaling. We used cFos labeling to verify CNO efficacy in dCA2-Gq mice treated with systemic CNO or vehicle (Fig.S12A-C). To activate dCA2 DORs, we infused DPDPE, a selective DOR agonist (Caccavano et al., 2025), through bilateral cannula.

**Figure 6.**
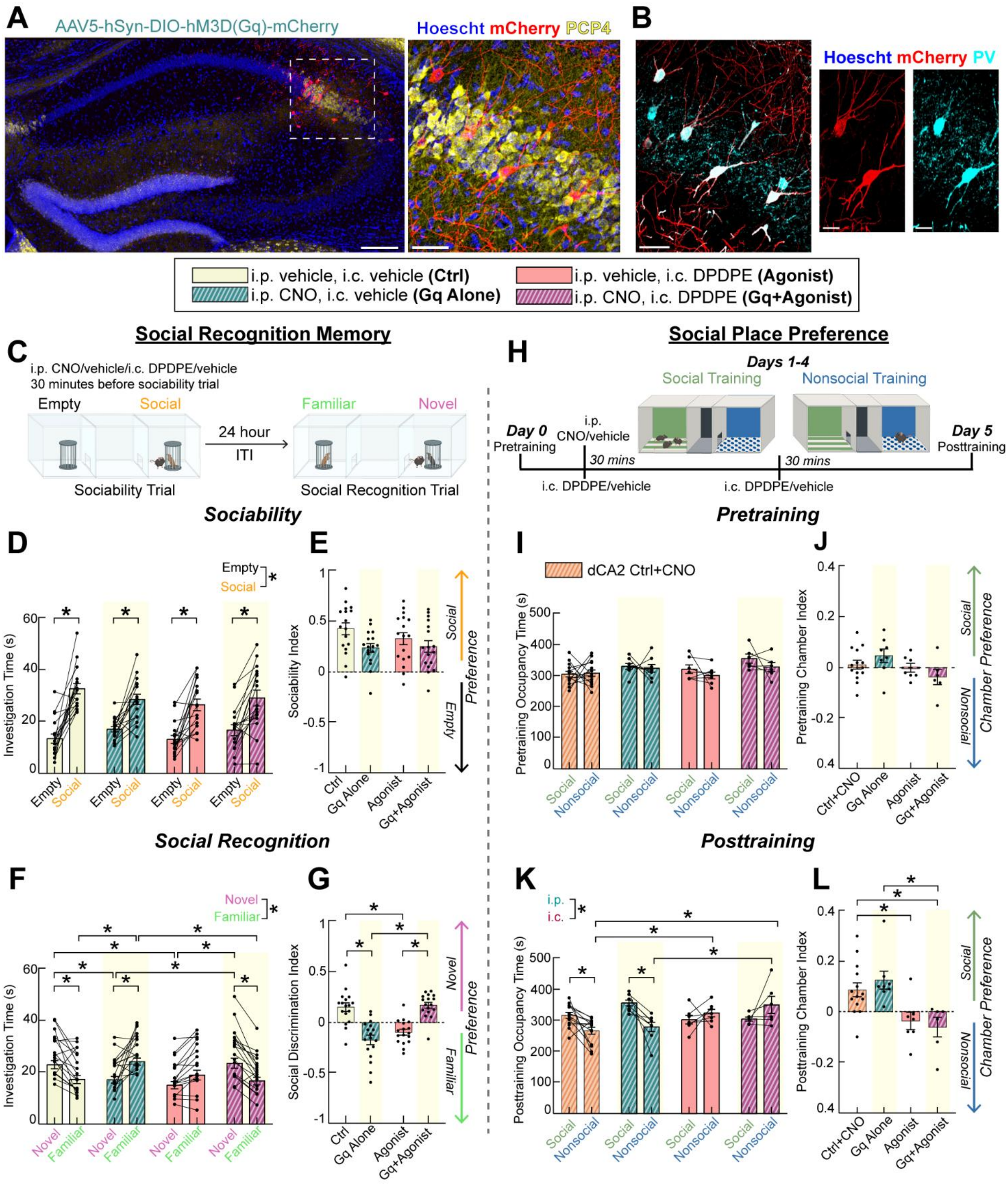
Combined manipulation of dCA2 PV+ cell activity and DOR signaling reveals dissociable mechanisms for social recognition and social place preference. **A.** Left: Confocal image of Gq-mCherry infection localized to dCA2. Dashed box indicates dCA2 region (delineated with PCP4+ staining). Scale bar = 200 µm. Right: Confocal image of Gq-mCherry infection in dCA2. Scale bar = 50 µm. **B.** mCherry+ infection was specific to dCA2 PV+ cells. Scale bars = 20 µm. **C.** Timeline of testing for sociability and social recognition using the two-trial social choice task with a 24-hour ITI. **D.** Sociability times were not affected by dCA2 PV+ cell activation, DOR agonism, or the combination (n = 17). **E.** Sociability indices were not affected by treatment condition. **F.** Ctrl and Gq+ DOR agonist mice showed intact social novelty preference while treatment with the DOR agonist alone attenuated novelty preference, and PV+ cell activation alone reversed novelty preference. **G.** The combination of DOR agonism and PV+ cell activation in dCA2 rescued impairments in social recognition. Ctrl and Gq+Agonist mice had significantly higher social discrimination indices than Gq alone and agonist alone mice. **H.** Timeline of the SPP paradigm with dCA2 PV+ cell and DOR manipulation. **I.** Mice had no preference for either chamber during the pretest. (dCA2 Ctrl+CNO n = 14; Gq Alone n = 8; Agonist n = 7; Gq+Agonist n = 6). **J.** Pretraining chamber indices were not affected by treatment condition. **K.** Activation of dCA2 PV+ cells permitted a preference for the social chamber during posttraining testing, but DOR agonist and Gq+ Agonist were impaired. **L.** Relative to Ctrl+CNO mice, posttraining chamber indices were significantly lower in Agonist and Gq+Agonist mice. dCA2 PV+ cell activation alone did not affect posttraining chamber index values. Significant main effects are indicated in individual figure panels. Lines connect repeated measures from the same mouse. Significant post hoc comparisons are indicated with asterisks (*p<0.05). Data are presented as mean ± SEM. See also Tables S2 and S4 for related statistical analyses.

To explore the function of DOR-PV signaling in long-term social recognition, we conducted a two-trial social choice assay with a 24-hour ITI (Fig.6C). Sociability was not affected by PV+ cell activation, DOR agonism, nor the combination (Fig.6D,E). Additionally, neither PV+ cell activation alone, DPDPE alone, nor the combination affected locomotion (Fig.S12D,E). However, PV+ cell activation and DOR agonism each disrupted social recognition separately, while the combination of treatments restored function (Fig.6F,G). Notably, chemogenetic activation of dCA2 PV+ cells reversed social novelty preference (Fig.6F). This contrasts with our dCA2 PV+ cell inhibition and DOR manipulation, which appear to disrupt social recognition by abolishing, rather than reversing, novelty preference. Taken together, these findings suggest that while increased activation of dCA2 PV+ cell alone disrupts social discrimination, increasing PV+ cell activity can counteract the effects of excessive DOR activation. These results lend further support to the possibility that changes in PV+ cell activity are downstream of DOR agonism during social recognition learning.

We next investigated whether successful SPP performance involves a similar dCA2 DOR-PV mechanism (Fig.6H). Mice in all groups showed neutral chamber preference during the pretraining test (Fig.6I,J). The performance of dCA2-Gq mice treated with CNO alone during social place preference did not differ from that of controls. Mice administered DPDPE only or co-administered CNO and DPDPE failed to show a preference for the social chamber during posttraining testing (Fig.6K,L). These results suggest that while DOR activation likely facilitates dCA2 PV+ cell mediated disinhibition in support of social recognition, social place preference involves multiple, potentially competing, mechanisms. Taken together, our bidirectional dCA2-targeted DOR manipulations demonstrate that an optimal level of DOR activation is required for social recognition and social place preference as both DOR blockade and agonism alone impair performance. However, unlike social recognition, increased dCA2 PV+ cell activity is not sufficient to override the impairing effects of DOR agonism on social place preference. While social recognition appears to require interactions between DORs and dCA2 PV+ cells, our social place preference results suggest that DOR signaling and dCA2 PV+ cell activity may instead act in parallel to support social place associative learning.

## Discussion

Here, we identify distinct contributions of hippocampal PV+ cells to social recognition and social place preference. dCA2 PV+ cells are critical for both social recognition and social place preference, while dCA1 PV+ cells are involved in object memory and social place preference, but not social recognition. Both chemogenetic inhibition and activation of dCA2 PV+ cells impair social recognition, but with differential effects on social novelty preference, while chemogenetic inhibition of dCA2 PV+ cells, but not activation, disrupts social place preference. Our pharmacological experiments demonstrate that while global DOR blockade disrupt social and nonsocial memory, dCA2 DOR signaling mediates social recognition and the binding of social and place information. Finally, our combined chemogenetic and pharmacological manipulations suggest that dCA2 DOR signaling likely works by acting on PV+ cells to support social recognition, whereas the role of DORs in social place preference involves additional hippocampal mechanisms.

### dCA2 PV+ cell function in social cognition

In nonsocial learning paradigms, precisely timed PV+ cell mediated inhibition coordinates synchronous firing across hippocampal-cortical networks and dynamically reshapes existing ensemble representations when task contingencies change (Stark et al., 2014; Ognjanovski et al., 2017; Xia et al., 2017 Topolnik & Tamboli, 2022; Vancura et al., 2023;). Our results identify a critical role for dCA2 PV+ cells in both social recognition and social place preference. Chemogenetic inhibition of dCA2 PV+ cells during novel social exposure and the post-experience consolidation window impairs subsequent social recognition, while dCA2 PV+ cell inhibition restricted to familiar social exposure alone has no effect on social memory retrieval. This contrasts with previous work implicating ventral CA1 PV+ cells in social memory retrieval (Deng et al., 2019), suggesting that PV+ cell populations across hippocampal subregions may contribute to distinct phases of social recognition.

We also found that dCA2 PV+ cell inhibition spares sociability, social novelty detection, and habituation, but disrupts social recognition after exposure to an interfering social stimulus, which may reflect the well-established role of hippocampal PV+ cells in sharpening representational specificity and preventing memory interference during nonsocial memory consolidation (Donato et al., 2015; Karunakaran et al., 2016; Ognjanovski et al., 2017; Topolnik & Tamboli, 2022).

Our results also indicate that dCA2 PV+ cell activity is required during social place preference training, but not during retrieval of social-place memories, as dCA2 PV+ cell chemogenetic inhibition during posttraining testing alone has no effect on social place preference. Taken together, these findings suggest that state-dependent dCA2 PV+ activity enables social recognition and social place preference. Our cFos findings corroborate a role for dCA2 PV+ cell activity in the consolidation of both social recognition information and social-place associations, as cFos labeling in this cell population is highest six hours after a novel social encounter, and scales with social place preference training experience. Despite the limited temporal resolution of chemogenetics and cFos-based mapping of neuronal activity, our findings raise the possibility that dCA2 PV+ cells selectively support the consolidation of social memories. Previous work has demonstrated that population activity in dCA2 is sensitive to environmental changes and social novelty, and neuronal ensembles rapidly reorganize during learning and post-experience consolidation (Mankin et al., 2015; Alexander et al., 2016; Brown et al., 2020; Donegan et al., 2020; Oliva et al., 2020; Hassan et al., 2023; Zhu et al., 2023; Boyle et al., 2024; Robson et al., 2025). SWR-associated reactivation during post-experience rest has also been causally implicated in successful social recognition (Oliva et al., 2020; Tao et al., 2022). Given the well-established role of hippocampal PV+ cells in coordinating network activity, including SWRs, during nonsocial learning and memory consolidation (Stark et al., 2014; Karunakaran et al., 2016; Ognjanovski et al., 2017; Xia et al., 2017; Topolnik & Tamboli, 2022; Vancura et al., 2023), our findings raise the possibility that dCA2 PV+ cell activity supports social memory consolidation through their role in SWR generation, though this has not yet been directly examined Our bidirectional manipulations of dCA2 PV+ cell activity also reveal a non-linear relationship between PV+ cell activity and distinct components of social cognition. While chemogenetic inhibition of dCA2 PV+ cells impairs social recognition and social place preference, chemogenetic activation disrupts social recognition without compromising social place preference. Furthermore, although dCA2 PV+ cell inhibition abolishes social novelty preference, chemogenetic activation reverses social novelty preference. These opposing effects may reflect distinct consequences of altering PV+ cell control over dCA2 pyramidal cells (Nasrallah et al., 2015, 2019; Piskorowski et al., 2016; Boehringer et al., 2017; He et al., 2021a; Loisy et al., 2022, 2023; Rey et al., 2022; Piskorowski & Chevaleyre, 2023). Excessive PV+ cell activity may suppress pyramidal cell recruitment and limit the ability to encode novel information, whereas PV+ cell inhibition may result in less selective pyramidal cell firing, thus reducing precision and specificity of neuronal representations (Topolnik & Tamboli, 2022).

Because social place preference is impaired by chemogenetic inhibition, but not activation, our results also suggest that social recognition requires more precisely calibrated dCA2 PV+ cell activity than social place preference.

### DOR-dependent signaling and social information processing

Our pharmacological manipulations suggest that both insufficient and excessive DOR signaling can disrupt social cognition. We demonstrate that dCA2-targeted infusion of DOR antagonist impairs both social recognition and social place preference without disrupting novel object recognition. Similarly, dCA2-targeted infusion of DOR agonist impairs social recognition and social place preference. Together, these results indicate that an optimal level of dCA2 DOR activation is necessary for both social recognition and social place preference. A defining feature of dCA2 PV+ cells is their susceptibility to a DOR-mediated form of synaptic plasticity, termed inhibitory long-term depression (iLTD) (Piskorowski & Chevaleyre, 2013).

Electrophysiological studies have demonstrated that DOR activation induces a long-term depression of feedforward inhibition through persistent weakening of PV+ cell synapses onto CA2 pyramidal neurons (Piskorowski & Chevaleyre, 2013; Nasrallah et al., 2015; Domínguez et al., 2019; Loisy et al., 2022, 2023). During novel social encounters, CA2/CA3 VIP+ cells release the endogenous opioid enkephalin, which induces DOR-dependent depression of feedforward inhibition onto CA2 pyramidal neurons (Leroy et al., 2022). Our findings provide further causal evidence for the role of dCA2 DOR-PV signaling in social recognition, as increased PV+ cell activation is sufficient to prevent DOR agonist induced social recognition impairments.

However, the combination of dCA2 PV+ cell activation and DOR agonism does not rescue deficits in social place preference. These opposing behavioral effects suggest that DOR signaling modulates social cognition in a task-dependent fashion and raise the possibility that while the acquisition of social recognition information requires iLTD, iLTD may not be sufficient for social place preference. Although DOR-mediated suppression of dCA2 PV+ cell activity may permit increased neuronal activity during novel social experiences to support social memory acquisition, social place preference likely requires diverse signaling mechanisms to support the integration of social and place information, including coordinated activity across hippocampal subregions (Rubin et al., 2014; Clein & Gould, 2026).

### Distinct contributions of inhibitory circuits to social place preference

Because social recognition and social place preference involve distinct cognitive processes (Gheusi et al., 1994; Clein & Gould, 2026), the task-dependent effects of dCA2 PV+ activation and DOR agonism and selective dCA1 engagement during social place preference likely reflect divergent recruitment of dorsal hippocampal PV+ cells across different components of social cognition. Consistent with previous findings (Deng et al., 2019), we found that dCA1 PV+ cells are required for novel object, but not social, recognition, while dCA2 PV+ cells are required for social, but not object, recognition. Conversely, chemogenetic inhibition of PV+ cells in either dCA2 or dCA1 attenuates chamber preference during posttraining testing. In line with these results, our cFos findings suggest that PV+ cells in both dCA1 and dCA2 are altered by social place preference training, while dCA1 PV+ cell cFos labeling is unaffected by social novelty alone.

Previous work has demonstrated that dCA1 and dCA2 pyramidal neurons dynamically encode social information during associative learning and represent distinct components of sociospatial experience (Hassan et al., 2023; Kong et al., 2023; Kassraian et al., 2024; Zhang et al., 2024; La Greca et al., 2026), while dCA2 projections to ventral CA1 have been causally implicated in social recognition (Meira et al., 2018; Cope et al., 2023). dCA2 PV+ cells indirectly modulate CA1 output by gating excitatory transmission from CA2 to CA1 and shaping downstream PV+ cell mediated feedforward inhibition onto CA1 pyramidal neurons (Nasrallah et al., 2015, 2019). Through its excitatory projections, dCA2 output directly shapes dCA1 network activity (Boehringer et al., 2017; Alexander et al., 2018; Robert et al., 2021), and social novelty driven activation of CA2-CA1 projections may promote synaptic plasticity and associative learning (Bin Ibrahim et al., 2025). dCA2 projections to dCA1 have also been implicated in social decision-making after social defeat (Radzicki et al., 2024), and targets downstream of dCA1, including the nucleus accumbens and anterior cingulate cortex, have been implicated in linking contextual representations with salient information during nonsocial conditioned place preference paradigms (Sjulson et al., 2018; Trouche et al., 2019). While this has not been directly examined in social place preference, our findings and these converging lines of evidence raise the possibility that coordinated PV+ cell activity across dCA2 and dCA1 may regulate how social information is incorporated into multidimensional representations of experience.

Our findings also highlight a potentially distinct contribution of dCA2 DOR signaling to social-place associations, as mu opioid receptor (MOR) signaling, but not DOR signaling has been implicated in the rewarding properties of social interaction (Trezza et al., 2011), and genetic knockdown or MORs and DORs in dopamine receptor D1-expressing neurons throughout the brain does not impair conditioned social place preference (Harda et al., 2020). These disparate findings may reflect distinct, task-dependent contributions of opioid signaling across brain regions and distinct cell populations.

### Implications for social cognitive dysfunction

Our findings may have translational relevance, as sociocognitive dysfunction is a hallmark of several neuropsychiatric disorders, including autism spectrum disorder (ASD), schizophrenia, and Alzheimer’s disease (Cotter et al., 2018). Postmortem tissue studies of schizophrenia and ASD have revealed changes in PV+ cell density across brain regions (Lawrence et al., 2010; Konradi et al., 2011; Zhang & Reynolds, 2002).

Complementary preclinical studies have implicated changes in PV+ cell density, aberrant hippocampal network dynamics, and disrupted inhibitory signaling and experience-dependent plasticity mechanisms in the social recognition deficits observed in multiple mouse models of social dysfunction (Piskorowski et al., 2016; Donegan et al., 2020; Cope et al., 2022, 2023; Kalinowska et al., 2022; Rey et al., 2022; Piskorowski & Chevaleyre, 2023; Černotová et al., 2025). Area CA2 may be particularly affected, as human postmortem tissue studies have demonstrated selective reductions in CA2 PV+ interneurons in schizophrenia (Zhang & Reynolds, 2002; Knable et al., 2004), and mouse models of schizophrenia, ASD, and Alzheimer’s disease exhibit CA2-specific abnormalities in PV+ interneuron density and inhibitory synaptic plasticity, and network activity (Piskorowski et al., 2016; Donegan et al., 2020; Rey et al., 2022; Piskorowski & Chevaleyre, 2023; Černotová et al., 2025). Notably, several reports have demonstrated that rescuing CA2-specific impairments or PV+ cell mediated dysfunction can restore sociocognitive deficits (Piskorowski et al., 2016; Cope et al., 2022, 2023; Rey et al., 2022; Piskorowski & Chevaleyre, 2023; Diethorn et al., 2026). Although social place associative learning has rarely been examined in models of social dysfunction (Pearson et al., 2012), many models of social dysfunction show impaired associative learning (Cotter et al., 2018), which may reflect a compromised ability to bind discrete components of multiplexed experiences. Interpreting social place preference deficits in disease models may be challenging, as underlying alterations in social motivation or social reward processing could present confounds. Thus, complementary investigation of sociability, social memory, and social associative learning processes, including social place preference, in preclinical models of social dysfunction presents an avenue for further mechanistic understanding.

## Conclusions

Collectively, these findings reveal a functional role of dCA2 PV+ cells in social recognition and social place preference and demonstrate that social recognition and social place associative learning rely on distinct, yet overlapping, hippocampal inhibitory mechanisms, with both behaviors involving balanced DOR and PV activity. Our findings also provide direct evidence of a role for CA2 opioid signaling in both social recognition and social place preference. Given that coordinated activity across hippocampal subregions likely enables multidimensional representations of social experience, an important remaining question is how opioid-mediated plasticity at inhibitory synapses shapes excitatory-inhibitory interactions to support these processes. More broadly, elucidating how hippocampal networks integrate social identity and contextual information may provide insight into the neural basis of social cognition and its disruption in disease.

## Methods

### Mice

All animal procedures were approved by the Princeton University Institutional Animal Care and Use Committee and were in accordance with the National Research Council Guide for the Care and Use of Laboratory Animals. B6 Pvalb-IRES-Cre (PV-Cre; JAX stock #071320) mice were bred in house, and after weaning, were socially housed with same-sex littermates. Adult male and female C57/BL6J (JAX stock #000664) were purchased from the Jackson Laboratories and were housed in same-sex groups (2-5 mice per cage) upon arrival. All mice were maintained on a reverse 12-hour light/dark cycle in a temperature-controlled vivarium and were given *ad libitum* access to food and water. Stimulus mice used in social recognition experiments were socially housed, unoperated, age- and sex-matched C57 mice.

### Surgical procedures

Mice were deeply anesthetized with isoflurane (3-5%) and placed in a stereotaxic apparatus (Kopf) on a thermal blanket. All mice received subcutaneous injections of Carprofen (Dechra Veterinary Products, 20 mg/kg) and saline prior to surgery. Anesthesia was maintained with isoflurane delivered intranasally (1-3%) throughout the procedure. The skull was leveled using bregma, lambda, and medial-lateral reference points. PV-Cre mice received bilateral injections of either Cre-dependent inhibitory DREADD virus (AAV5-hSyn-DIO-hM4D(Gi)-mCherry; Addgene, #44362), Cre-dependent excitatory DREADD virus (AAV5-hSyn-DIO-hM4D(Gq)-mCherry; Addgene, #44361) or a Cre-dependent control virus (AAV5-hSyn-DIO-mCherry; Addgene, #50459). The following stereotaxic coordinates were used to target dCA2: -1.85 AP, ±2.12 ML, -1.70 DV. A separate cohort of PV-Cre mice received bilateral injections of either inhibitory DREADD virus or control virus to selectively inhibit dCA1 PV+ cells (stereotaxic coordinates: -2.00 AP, ±1.30 ML, -1.35 DV). Viruses were delivered using a 10 µL syringe (World Precision Instruments, Nanofil) with a 33-gauge beveled needle (World Precision Instruments, #NF33BV) controlled by an electronic microinjection pump (World Precision Instruments, #UMP3T-1). Viruses were injected at a rate of 20 nL/minute (100 nL per hemisphere). The needle remained in place for an additional 5 minutes to prevent backflow and limit virus diffusion. After injection, craniotomies were sealed with bone wax (Fisher Scientific, #501180260) and the incision was closed with non-absorbable monofilament sutures (Fisher Scientific, #NC1985424). Oral Rimadyl tablets (Bio-Serv, #MD150-2) were provided once a day for 72 hours after the procedure for postoperative analgesia.

To manipulate delta opioid receptor (DOR) signaling in dCA2, mice underwent stereotaxic surgery for bilateral cannula placement. Two bone screws (FST, #19010-00) were implanted anterior to bregma, and the guide cannulas were secured using superglue (Loctite, #234790, Metabond (Parkell, Inc, #S380), and dental cement (Keystone Industries, #0921900). To reduce damage to the hippocampus, guide cannulas targeting dCA2 (P1 Technologies; #C315G-SPC) were lowered to -1.20 DV after touching brain, and a 33-gauge dummy cannula with a 0.5 mm projection (P1 Technologies; #C315DC-SPC) was inserted into each guide. The dummy cannulas remained affixed to the guide cannulas, except during intracranial drug delivery. For combined chemogenetic and pharmacological experiments, PV-Cre mice received bilateral virus injections and underwent cannula placement during the same surgical procedure.

Mice were socially housed during postoperative recovery and behavioral testing. For experiments involving intracranial infusions in C57 mice, behavioral testing began at least five days after surgery. For all chemogenetic experiments, behavioral testing began at least two weeks after surgery to allow sufficient time for viral expression.

### Systemic drug administration

Stock solutions were prepared by dissolving the compound in 100% DMSO (Fisher Scientific, #S1361) and dividing the resultant solution into single-use aliquots stored at -20°C. Prior to injection, aliquots were thawed and diluted with 0.9% saline to prepare a 1 mg/mL working solution of the compound containing 2% DMSO (v/v). For control experiments, the vehicle solution was prepared by dissolving an equivalent volume of DMSO in 0.9% saline. All i.p. injections were administered 30 minutes prior to behavioral testing (Alexander et al., 2009; Campbell & Marchant, 2018).

To activate DREADDs, mice received i.p. injections of CNO (10 mg/kg; Cayman Chemicals, #25780). To pharmacologically block global DOR signaling, the selective delta opioid receptor antagonist naltrindole hydrochloride (10 mg/kg; Sigma-Aldrich, #N115) was delivered via i.p. injection (Portoghese et al., 1988; Skoubis et al., 2001). For vehicle trials, mice were administered an equivalent volume of vehicle solution alone via i.p. injection.

### Intracranial drug infusion

Intracranial infusions were performed under light anesthesia (3% isoflurane, 1% oxygen), and drugs were delivered via bilateral cannula targeting dCA2. After anesthesia induction, dummy cannula were removed and replaced with 33-gauge injection cannulas projecting 0.5 mm beyond the guide cannula tip (P1 Technologies, #C315I). Drugs were bilaterally infused over three minutes (100 nL per hemisphere, ∼33.34 nL/min) using 1 µL glass syringes (Hamilton Company, #80100) mounted to an automatic syringe pump (Harvard Apparatus, #70-4501). Injection cannula were left in place for two minutes after infusion to limit diffusion and prevent backflow. Dummy cannulas were replaced after the infusion.

To block dCA2 DORs, mice received a 20 mM solution (modified from Leroy et al., 2017) of naltrindole hydrochloride dissolved in 5% DMSO and saline. To activate dCA2 DORs, mice received a 2 mM solution of the selective DOR agonist d-Pen2,Pen5 enkephalin (DPDPE; Thermo-Fisher Scientific, #J66293.LB0, modified from Hebb et al., 2005). The DPDPE solution was prepared by dissolving DPDPE in 5% DMSO and saline. In control experiments, mice received an infusion of a vehicle solution (5% DMSO in saline).

### Behavioral testing

All behavioral testing was performed during the dark phase of the light cycle. Mice were transported from the colony room to the behavioral testing room in their home cages under a dark cover and were allowed to acclimate to the room for 30 minutes. Immediately before the first trial of each social recognition assay, the test mouse was placed in the empty apparatus for a three-minute habituation session. Locomotion during habituation sessions was scored with Anymaze (Stoetling). Behavioral data were recorded using a GoPro Hero8 Black (GoPro Inc, #CHDHX-801).

Apart from the social place preference task, mice performed each task under all relevant treatment conditions in a repeated measures design. The order of treatment conditions was counterbalanced across mice. Because DREADD manipulation of neurons is transient and returns to baseline within 8-12 hours of CNO administration (Alexander et al., 2009; Campbell & Marchant, 2018), tests were interleaved by a minimum two-day washout period.

To mitigate the effects of repeated behavioral testing and ensure social novelty across the battery of social recognition assays, stimulus mice were only used in a single behavioral assay. Several cages of stimulus mice were maintained to ensure that simultaneously and/or serially presented stimulus mice were housed separately. To control for inherent spatial preferences, stimuli positions in social choice and novel object recognition tasks were randomized, and the location of the social chamber in the social place preference test was counterbalanced across cages of test mice. Between trials, each apparatus was cleaned with 70% ethanol.

#### Direct social interaction test (DSIT)

Long-term social recognition was assessed with a direct social interaction test (DSIT) with a 24-hour inter-trial-interval (ITI). The DSIT was conducted in a 12x12x12 inch plexiglass chamber illuminated by an overhead LED lamp. After a three-minute habituation period, an age-matched and sex-matched novel social stimulus animal was introduced to the chamber, and mice were allowed to freely interact for five minutes (Trial 1). After this interaction period, mice were returned to their home cages. After a 24-hour ITI, experimental mice were re-exposed to the same stimulus mouse for five minutes (Trial 2).

A trained observer blinded to the treatment group manually scored each trial to quantify social investigation initiated by the experimental mouse. Social investigation was defined by periods longer than 0.10 seconds in which the experimental mouse engaged in sniffing, following, or allogrooming directed towards the stimulus mouse. Discrimination indices were calculated as follows: (trial 1 investigation time - trial 2 investigation time)/ (total investigation time), such that positive values indicated increased investigation time when interacting with a novel mouse, and negative values indicated increased investigation time during familiar social encounters.

#### Novel object recognition test (NORT)

The NORT was conducted in a plexiglass (12x12x12 inches) apparatus illuminated by an overhead LED lamp. For the first trial, two identical objects were centered horizontally and placed three inches from the top or bottom edge of the apparatus such that the object centers were separated by nine inches. The objects were secured with removable adhesive and cleaned with 70% ethanol between trials. Experimental mice were allowed to freely traverse the apparatus and explore the objects for 10 minutes (Trial 1). After a 24-hour ITI, one of the objects was replaced with a similarly sized and shaped novel object (Trial 2). The position of the novel object (i.e. top or bottom of the apparatus) was randomized and counterbalanced across animals.

Data were scored using Anymaze. A three-centimeter investigation zone around each object was defined and the frequency and duration of object investigation was quantified for both trials. To ensure that tracking errors did not confound our variables of interest, a trained experimenter simultaneously scored investigation time. Periods in which the experimental mouse’s centroid was in an investigation zone were excluded from the total investigation time, as these events often indicated the mouse was climbing on the object rather than investigating it. After calculating investigation time with Anymaze, object discrimination indices were calculated for Trial 1 (defined as top object investigation time-bottom object investigation time/total) and Trial 2 (defined as novel object investigation time-familiar object investigation time/total investigation time).

#### Two-trial social choice tasks

To directly investigate social recognition during simultaneous presentation of novel and familiar stimuli, a variation of the three-chamber task was used (Moy et al., 2004). This assay is especially useful for assessing discrimination function in social memory, as mice are simultaneously presented with novel and familiar social stimuli, thus eliminating the potential for stimulus mouse presentation order effects. This experimental design also allowed for the assessment of baseline sociability under PV+ cell and DOR manipulation. The two-trial social choice task was conducted in a 24x18x12 inch plexiglass chamber divided into three chambers. The side chambers were 9x18 inches, while the center chamber was 6x18 inches. The side chambers were separated with removable dividers, allowing for a 3x18 inch entryway into each chamber. Age and sex-matched stimulus mice were constrained under a wire cup while experimental mice were allowed to freely traverse the apparatus. The wire cups were secured with a sand weight and cleaned with 70% ethanol between trials.

Two variations of this task were conducted: one with a 10-minute ITI to assess short-term social recognition, and another with a 24-hour ITI to assess long-term social recognition. In both variations, mice were first habituated to the empty chamber for three minutes, followed by a sociability trial in which one chamber contained an empty cup, while a novel social stimulus was placed under a wire cup in the opposite chamber. After a 10-minute (short-term social recognition) or a 24-hour (long-term social recognition) ITI, experimental mice were re-exposed to the apparatus with another novel social stimulus and the now familiar social stimulus encountered in the previous trial. When ITIs were ten minutes long, the trial duration was one minute, while trial duration was five minutes if the test involved a 24-hour ITI.

Data were scored using Anymaze. Anymaze was used to create a three-centimeter investigation zone around the stimulus cup and applied the same criteria for investigation. Discrimination indices were calculated for both sociability and social recognition trials. For sociability trials, the index was calculated as follows: (time investigating novel cup-time investigating empty cup)/total investigation time. For social recognition trials, a social discrimination index was calculated as: (novel cup investigation time-familiar cup investigation time)/total investigation time.

#### Social habituation-dishabituation tasks

To assess social habituation and social memory interference, two modified versions of a serial social habituation-dishabituation task were used (Jacobs et al., 2016). Both variations were conducted in a 12x12x12 inch plexiglass chamber with an overhead LED lamp. Experimental mice were habituated to the chamber for three minutes before Trial 1. For the five-trial social habituation task, stimuli were presented for one-minute trials interleaved by 10-minute ITIs. One previously unencountered age-matched, sex-matched stimulus mouse was presented for four successive trials (stimulus mouse A; Trials 1-4), followed by a single trial with another novel age-matched, sex-matched conspecific (stimulus mouse B; Trial 5).

In a separate variation of the task, a cagemate interference trial (three-trial cagemate interference task) was incorporated. This task was characterized by the following stimulus presentation: novel stimulus mouse A (Trial 1), cagemate (Trial 2), now familiar mouse A (Trial 3). Trials were one minute long and interleaved by 10-minute ITIs. Data were scored in the same manner as the DSIT (described above). In addition to quantifying social investigation within each trial, changes in investigation behavior were assessed across trials by calculating discrimination indices.

#### Social place preference assay

A modified conditioned social place preference (SPP) paradigm (Panksepp & Lahvis, 2007) was used to assess social place learning in adult mice (Harda et al., 2022). The SPP is an associative learning assay in which successful performance is characterized by increased preference for the chamber paired with rewarding social stimuli during training (Panksepp & Lahvis, 2007; Harda et al., 2022; Monari et al., 2024).

The SPP assay was conducted in a separate three-chamber apparatus. The dimensions of the apparatus were the same as those used for two-trial social choice assays, but the SPP apparatus had a transparent floor, which allowed for a distinct visual cue beneath the floor in each side chamber, and counterbalanced chamber:cue pairings across different groups of experimental mice. Two distinct visual cues (Cunningham et al., 2006; Harda et al., 2022) were used: either a blue dotted pattern, or a green and white striped pattern. The visual cue associated with each chamber and the physical position of the chamber (i.e. left or right chamber) were randomly assigned for each cage of experimental mice before the start of the experiment. The apparatus was illuminated with an overhead LED lamp.

The SPP was performed over six days. On day 0, mice were assessed for baseline chamber preference. Each experimental mouse was placed in the center chamber alone with doors to the side chambers open and allowed to freely traverse the novel apparatus for 15 minutes, while behavior was recorded with an overhead GoPro Hero8 (pretraining test). On days 1-4, experimental mice underwent two 30-minute training sessions per day. During social training sessions, all cagemates were placed in the assigned social chamber and were allowed to freely behave for 30 minutes. At least 1.5 hours after the conclusion of the social training session, mice underwent nonsocial training sessions, consisting of 30 minutes of isolation in the opposite chamber. Because the SPP requires both training sessions to occur in the same apparatus, nonsocial training sessions were conducted in a serial fashion (i.e. one mouse at a time). During all training sessions, access to the center chamber was restricted and mice were confined to the training chamber. On day 5, the procedure performed on day 0 was repeated (posttraining test) by placing mice in the center chamber alone with the doors to the side chambers open, to determine whether mice developed a preference for the social chamber without stimuli present.

Pretraining and posttraining tests were scored using Anymaze to quantify cumulative and proportional chamber occupancy time. Social chamber discrimination indices were calculated as follows: (time in social chamber during posttraining-time in social chamber during pretraining)/total time in social chamber. Values above 0 indicate increased time spent occupying the social chamber after training, while values below 0 indicate a decrease in chamber occupancy time from pretraining to posttraining. To determine the preferred chamber before and after training, a within-test chamber discrimination index was calculated for the pretraining and posttraining tests as follows: (time in social chamber-time in nonsocial chamber)/(time in social chamber+time in nonsocial chamber) Positive values indicate a preference for the social chamber, while negative values indicate a preference for the nonsocial chamber, and values around 0 indicate neutral chamber preference.

To activate DREADDs during the SPP, CNO or vehicle was administered via i.p. injection 30 minutes prior to social training sessions on days 1-4. In a subset of mice, CNO/vehicle was administered prior to the posttest only to investigate dCA2 PV+ cell activity during social place memory retrieval. In systemic DOR blockade experiments, naltrindole or vehicle was delivered by i.p injection 30 minutes before each training session. In dCA2 DOR manipulation experiments, intracranial infusions of naltrindole/DPDPE or vehicle were performed 30-60 minutes before each social training session and before each nonsocial training session (two infusions per training day). In chemogenetic/DOR agonist experiments, systemic CNO/vehicle was administered by i.p. injection immediately before the first infusion of the day. As previous reports indicate that CNO-mediated DREADD activation persists for several hours following systemic administration (Alexander et al., 2009; Campbell & Marchant, 2018), both social and nonsocial training sessions were completed within 5 hours of systemic injection.

### cFos labeling experiments

To indirectly assess neuronal activity in the hippocampus during social information processing, immunolabeling with the protein product of the immediate early gene cFos was used. Separate cohorts of adult C57 mice were perfused 90 minutes after relevant behavioral experiences (Hoffman et al., 1993) to explore the temporal dynamics of PV+, PV-, and VIP+ cell activity in social information processing. A separate group of mice was perfused 6 hours (Katche et al., 2010) after a novel social experience to capture neuronal activation during presumptive social memory consolidation. To normalize cell density values across experimental groups, tissue from behaviorally naive adult C57 mice was also processed and analyzed (homecage control; HCC). The anatomical borders of dCA2 were delineated with staining for the CA2 specific marker RGS14.

#### Novel social exposure

Adult male and female C57 mice were perfused at different phases of a long-term social recognition test to investigate cfos labeling. One group of mice was perfused 90 minutes after a five-minute encounter with a novel social stimulus Trial 1 (acquisition group). A separate group of mice were returned to their homecage after the novel social encounter for six hours and then perfused to examine neuronal activity during presumptive social memory consolidation. 24 hours after the novel social encounter, a third group of mice were perfused 90 minutes after a five-minute exposure to the now-familiar social stimulus.

#### Novel place exposure

To compare cFos labeling in response to social vs. contextual novelty, a group of behaviorally naive mice were perfused 90 minutes after a single 5-minute exposure to the DSIT apparatus.

#### Social place exposure

To investigate whether SPP training chamber and SPP training time modulate dCA1 and dCA2 neuronal activity, mice were randomly assigned to one of four distinct behavioral conditions. Each mouse was habituated to the SPP apparatus for 15 minutes (pretraining test) on day 0. On day 1, two groups were perfused immediately after either a single 90-minute social training session (day 1 social), or a single 90-minute nonsocial training session (day 1 nonsocial). Mice in the other groups underwent social and nonsocial training sessions on days 1 and 2. On day 3, one group of mice were perfused immediately after a 90-minute social training session (day 3 social), while the last group was perfused after a 90-minute nonsocial training session (day 3 nonsocial).

### Immunohistochemistry

Experimental mice were given an overdose of Euthasol (Virbac, #710101) prior to transcardial perfusion with 4% paraformaldehyde (PFA; Electron Microscopy Sciences, #19200). Brains were postfixed for 48 hours in 4% PFA at 4°C, cryopreserved in 30% sucrose, and then frozen in embedding medium (Tissue-Tek; VWR, #25608-930) and stored at -80°C until sectioning. 40 µm sections were collected using a Leica CM3050S cryostat and were stored in phosphate buffered saline (PBS) with sodium azide at 4°C until immunostaining.

Dorsal hippocampus sections (2-3 per mouse) were used for each immunohistochemistry reaction. Sections were washed in 0.3% Triton-X 100 (Sigma-Aldrich, #X100) in PBS (PBS-T) for 15 minutes before incubating in a blocking solution. Unless otherwise indicated, sections were blocked with a solution containing 5% normal donkey serum for 1.5 hours at room temperature. Tissue was then incubated with primary antibody solution diluted in 0.3% PBS-T overnight at 4°C. The following primary antibodies and concentrations were used: rat anti-mCherry (Invitrogen, #M11217, 1:1000), goat anti-parvalbumin (PV; Swant, #PVG213, 1:2500), mouse anti-regulator of G protein signaling 14 (RGS14; Antibodies Inc, #N133/21, 1:500), rabbit anti-Purkinje cell protein 4 (PCP4; Sigma-Aldrich, #HPA005792, 1:500), rabbit anti-cFos (Cell Signaling Technology, #2250, 1:500), rabbit anti-vasoactive intestinal peptide (VIP; Immunostar, #20077, 1:2000), guinea pig anti-cFos (Synaptic Systems, #226308, 1:2000), and rabbit anti-phosphorylated pyruvate dehydrogenase (pPDH; CST, #37115S, 1:500). After washing with 0.3% PBS-T, sections were incubated with AlexaFluor-conjugated secondary antibodies raised in the host species of each primary antibody. Sections were counterstained with Hoescht 33342 (1:5000, Molecular Probes, #R37605), mounted on charged slides, and left to dry overnight. Dried slides were coverslipped with Vectashield Antifade Mounting Medium (Vector Laboratories, #101098-042) and sealed with clear nail polish.

For reactions with rabbit anti-pPDH, the blocking solution and primary and secondary antibody solutions also contained 2% bovine serum albumin (BSA; Sigma-Aldrich, #A7030). For reactions with rabbit anti-VIP, sections were blocked with 10% normal donkey serum and 2% BSA for 2 hours and were incubated in primary antibodies diluted in blocking solution for at least 24 hours at room temperature.

### Verification of viral infection

For dCA2 Gi DREADD experiments, only mice with evidence of bilateral dCA2 infection (using mCherry and PCP4 labeling) and without bilateral viral expression in dCA1 were included in the analysis. A total of 7 dCA2 Gi mice were removed from the study for failure to meet inclusion criteria. For dCA1 Gi DREADD experiments, only mice with bilateral dCA1 viral expression and no evidence of viral expression in dCA2 were included. Viral infection in dCA2 Gq mice was also assessed with immunolabeling against mCherry and PCP4. In this study, histological evidence was also used to confirm cannula placement in dCA2. All mice used in this experiment showed bilateral dCA2 viral expression without bilateral expression in dCA1, and evidence of cannula placement within dCA2.

### Verification of cannula placement

For experiments involving direct infusion of naltrindole to dCA2 in C57 mice, cannula placement was confirmed by infusing 100 nL (∼33.34 nL/minute) of a 20 mg/mL solution of the hydrophilic dye rhodamine dextran (Thermo-Fisher Scientific #D1824) dissolved in 1X PBS. After behavioral testing was complete, mice were lightly anesthetized and rhodamine dextran was bilaterally infused via injection cannula. 30 minutes after dye infusion, mice were given an overdose of Euthasol and perfused with 4% PFA as described above. To ensure cannula placement in dCA2, sections were immunolabeled with antibodies against PCP4. All mice included in the study had histological evidence of cannula placement in dCA2.

### Assessing CNO efficacy

To assess CNO efficacy in Gi DREADD experiments, a subset of dCA2 Ctrl and dCA2 Gi mice were perfused two hours (Zhan et al., 2019) after CNO administration. Immunohistochemistry for cFos and the inverse activity marker pPDH (Yang et al., 2024) was used to indirectly quantify neuronal activation in mCherry+ and mCherry- cells. CA2 was anatomically defined by the CA2-specific marker RGS14. Subsets of dCA2 Ctrl and dCA2 Gi mice were used to ensure that CNO did not alter locomotion. cFos labeling was also used to assess CNO efficacy in a subset of dCA2 Gq mice treated with either CNO or vehicle two hours before transcardial perfusion Locomotor activity during habituation to the two-trial social task apparatus was scored to assess the effects of PV+ cell activation and/or intracranial DPDPE on general locomotion (four testing sessions per mouse).

### Confocal microscopy and histological analysis

Z-stack images of dCA1 and dCA2 were acquired with a Leica SP8 confocal microscope using a 40X objective. Analyses were conducted with custom macros written in ImageJ. Background subtraction was performed using a 50 pixel rolling ball radius and z-stack images were Gaussian smoothed (radius = 0.5 pixels). When assessing CNO efficacy, the number of mCherry+ cells was manually counted, and the area of dCA2 within each section was calculated by drawing a polygon around the RGS14+ region to determine mCherry+ density (mm^3^). To determine the number of cFos+ cells, single channel images were segmented with the IsoData automated thresholding algorithm and semi-automated cell counting was performed with the built-in ImageJ Analyze Particles tool. Single channel images were subsequently merged to determine the number and percentage of mCherry+/cFos+ cells and mCherry-/cFos+ cells. Cell density was quantified by dividing the number of single or double labeled cells by the volume of the RGS14+ region (mm^3^). The number of pPDH+/mCherry+ cells was determined via manual counting. Values from individual sections were averaged to generate a single value per mouse.

For cFos labeling experiments, PV+/cFos+, PV-/cFos+, and VIP+/cFos+ density values were calculated by analyzing z-stack images of dCA1 and dCA2. To ensure that similar numbers of dCA2 and dCA1 PV+ and VIP+ cells were assessed for cFos expression, two z-stack images of dCA1 per section were used for quantification, as interneuron density is proportionally higher in dCA2 (Botcher et al., 2014). For dCA2 images, RGS14 staining was used to delineate anatomically defined CA2, and only cells within the RGS14+ region were included. As described for CNO verification experiments, the number of PV+ or VIP+ cells was counted in each z-stack. The ImageJ Analyze Particles tool was used to semi-automatically determine the number of cFos+ cells in the z-stack. For both double-labeled and single-labeled cFos+ cells, density values were averaged across all sections to produce a single value for both dCA1 and dCA2 for each mouse. For each measure of interest, all data were normalized to the average of a homecage control group.

### Statistical analysis

Power analyses were conducted with G*Power to determine the minimum sample size required for each experiment. Data were analyzed using GraphPad Prism 10. Our initial analyses revealed no significant effects of sex, so male and female data were pooled for all subsequent analyses. All datasets met the criteria for parametric statistics, so data were analyzed using paired t tests, one-way, two-way, or repeated measures factorial ANOVAs. Significant main effects and/or interactions were followed up with post hoc pairwise comparisons. Tukey’s HSD tests were used following one-way and two-way ANOVAs, whereas Holm-Šidák multiple comparisons tests were used following repeated measures ANOVAs. All data are presented as mean ± SEM, and asterisks indicate significant pairwise differences after correction for multiple comparisons (\**p* < 0.05).

## Acknowledgments

This work was supported by the National Institutes of Health, NIMH R01 MH186311 (EG) and T32MH065214 (RSC). The authors thank Vibha A. Bapat and Aarushi B. Rathaur for helpful comments on the manuscript and Emma J. Diethorn, Isha R. Gore, Eva Gurung, Manya Surti, and Samantha H. Wang for technical assistance. Figure schematics were made with assistance from Biorender.

---

**Figure S1.**
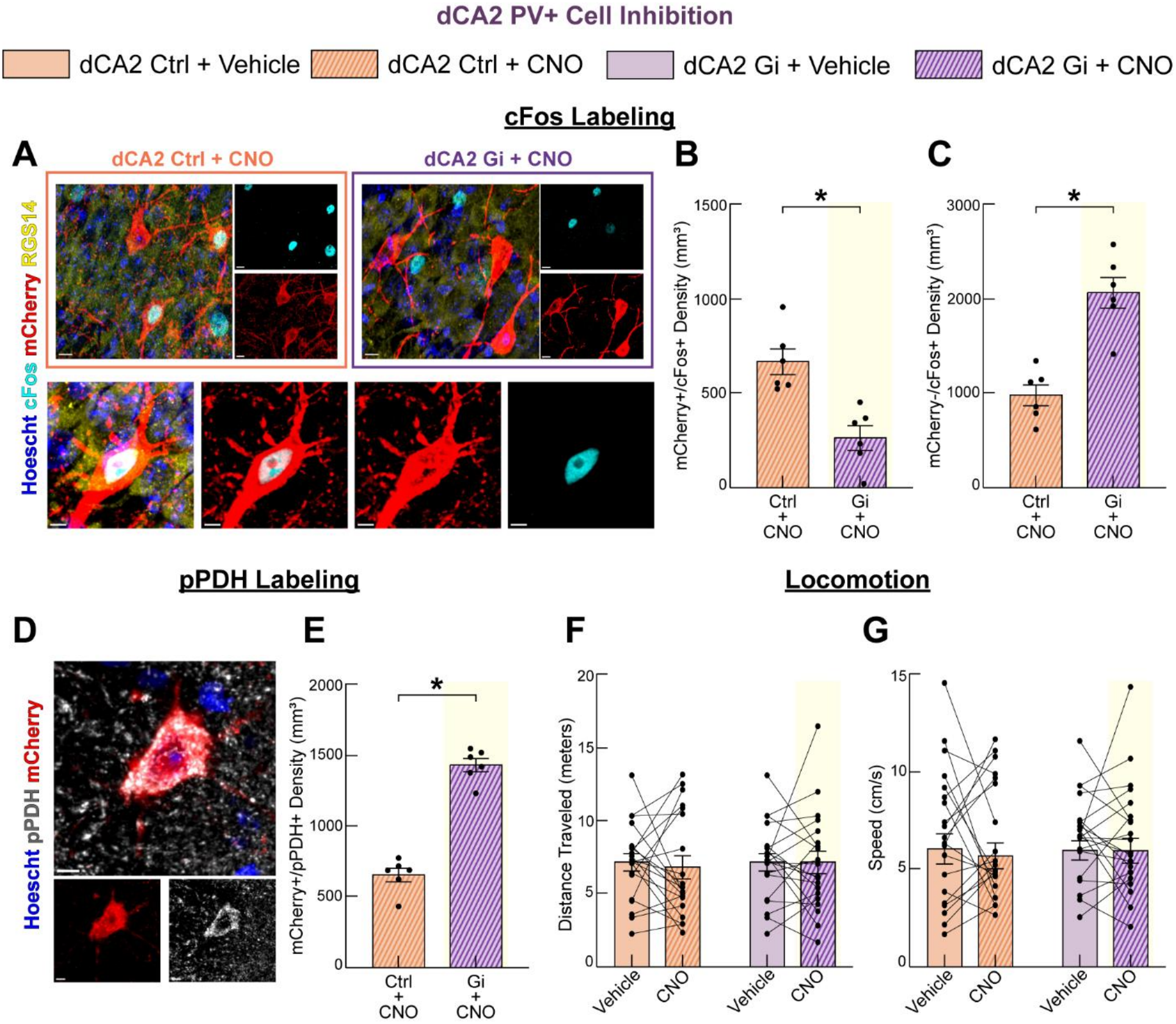
Assessment of CNO efficacy and locomotor behavior in dCA2 Gi mice. **A.** Top left: Confocal images of cFos+ cells in dCA2 mCherry+ cells in dCA2 Ctrl mouse treated with CNO. Scale bar = 10 µm. Top right: confocal image of cFos+ cells in dCA2 mCherry+ cells in dCA2 Gi mouse treated with CNO. Scale bar = 10 µm. Bottom: High magnification image of an mCherry+ cfos+ cell in dCA2. Scale bar = 5 µm. **B.** CNO administration reduces mCherry+/cFos+ cell density in dCA2 Gi mice (dCA2 Ctrl+CNO n = 6; dCA2 Gi+CNO n = 6). **C.** CNO administration increases mCherry-/cFos+ density in dCA2 Gi mice. **D.** High magnification example of a pPDH+/mCherry+ double labeled cell in CA2. Scale bar = 5 µm. **E.**CNO administration increases mCherry+/pPDH+ density in dCA2 Gi mice. **F.** Neither CNO treatment nor virus affected total distance traveled during behavioral habituation sessions (dCA2 Ctrl n = 20; dCA2 Gi n = 20). **G.** Neither virus nor CNO treatment affected speed during behavioral habituation sessions. Data points indicate individual mice, and lines connect repeated measures from the same mouse. Data are presented as mean ± SEM. \**p*<0.05. See also Tables S1 and S4.

**Figure S2.**
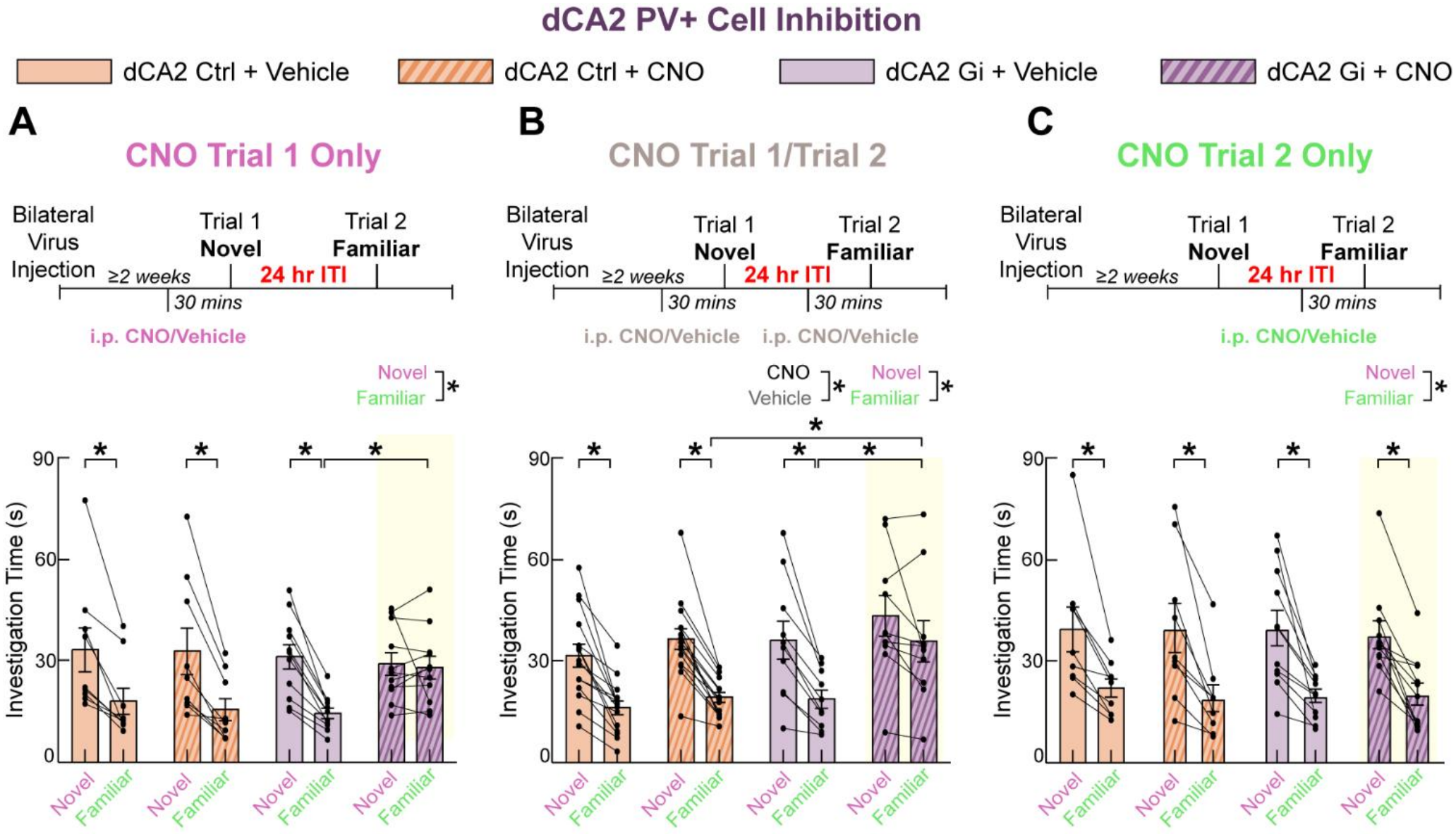
Chemogenetic inhibition of dCA2 PV+ cells during exposure to novel, but not familiar, mice disrupts social recognition. **A.** Top: Timeline of CNO injection prior to Trial 1 only. Bottom: In control mice, investigation time during Trial 1 was significantly higher than that of Trial 2, and dCA2 Gi+CNO mice spent significantly more time investigating a familiar social stimulus, relative to dCA2 Gi mice treated with vehicle (dCA2-Ctrl n = 9; dCA2-Gi n = 11). **B.** Top: Timeline of CNO injection prior to Trial 1 and Trial 2. Bottom: CNO injection did not affect investigation time during Trial 1, but Gi+CNO mice spent significantly more time investigating a familiar social stimulus during Trial 2, relative to Gi+Veh mice (dCA2-Ctrl n = 15; dCA2-Gi n = 10). **C.** Top: Timeline of CNO injection prior to Trial 2 only. CNO injection prior to Trial 2 only did not impair social recognition (dCA2-Ctrl n = 9; dCA2-Gi n = 11). Data points indicate individual mice, and lines connect repeated measures from the same mouse. Significant main effects are indicated within relevant panels, and asterisks indicate significant differences after post hoc correction (\**p*<0.05). Data are presented as mean ± SEM. See also Tables S1 and S4.

**Figure S3.**
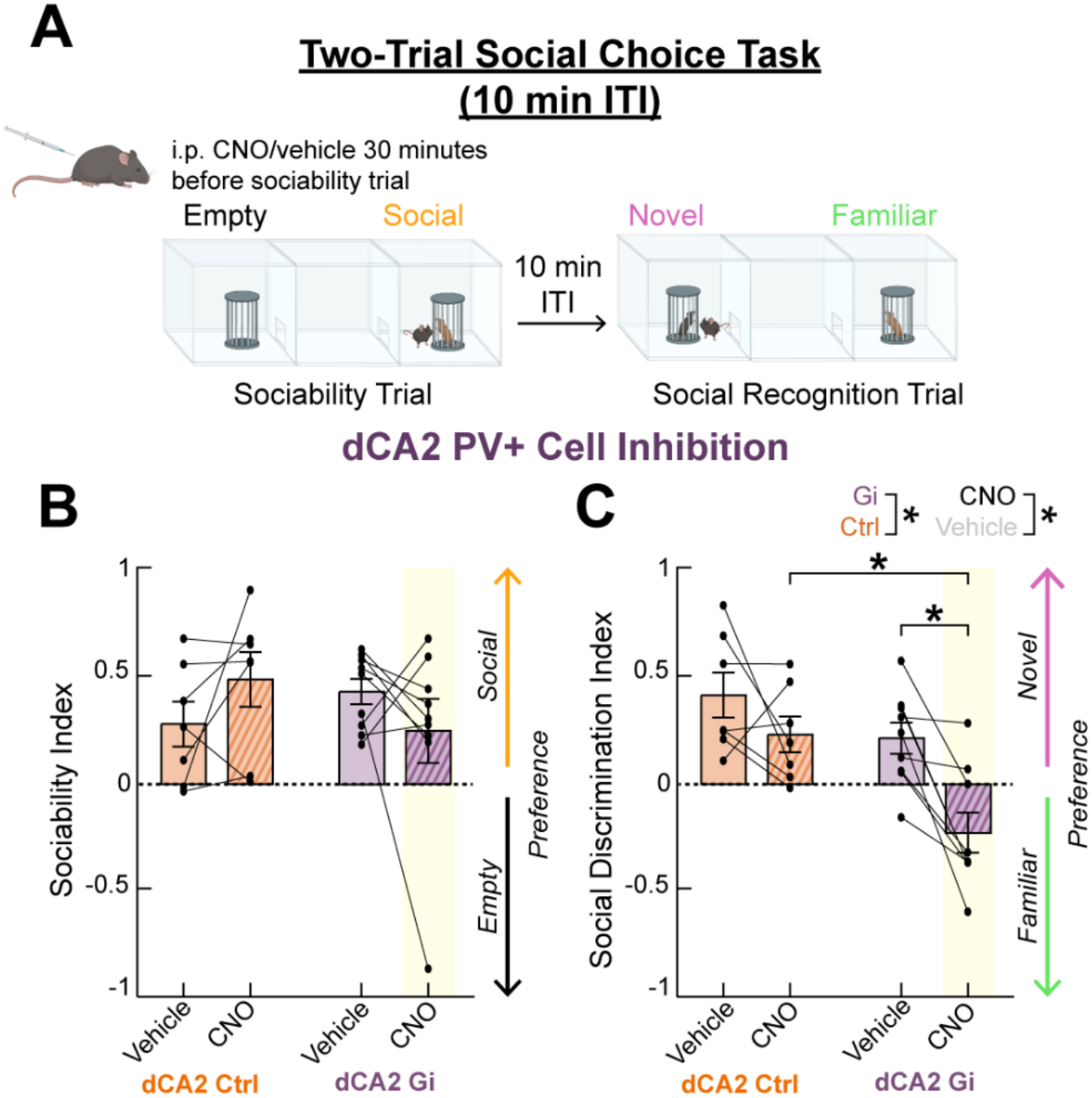
Chemogenetic inhibition of dCA2 PV+ cells impairs short term social recognition without affecting sociability. **A.** Schematic of two-trial social choice task used for investigating sociability and short-term social recognition. **B.** dCA2 PV+ cell inhibition did not affect sociability indices (dCA2-Ctrl n = 7; dCA2-Gi n = 9). **C.** dCA2 PV+ cell inhibition impaired the ability to discriminate between a novel and familiar mouse, even after a short ITI. Lines connect repeated measures from the same mouse. Significant main effects are indicated within relevant panels, and asterisks indicate significant differences after post hoc correction for multiple comparisons (\**p*<0.05). Data are presented as mean ± SEM. See also Tables S1 and S4.

**Figure S4.**
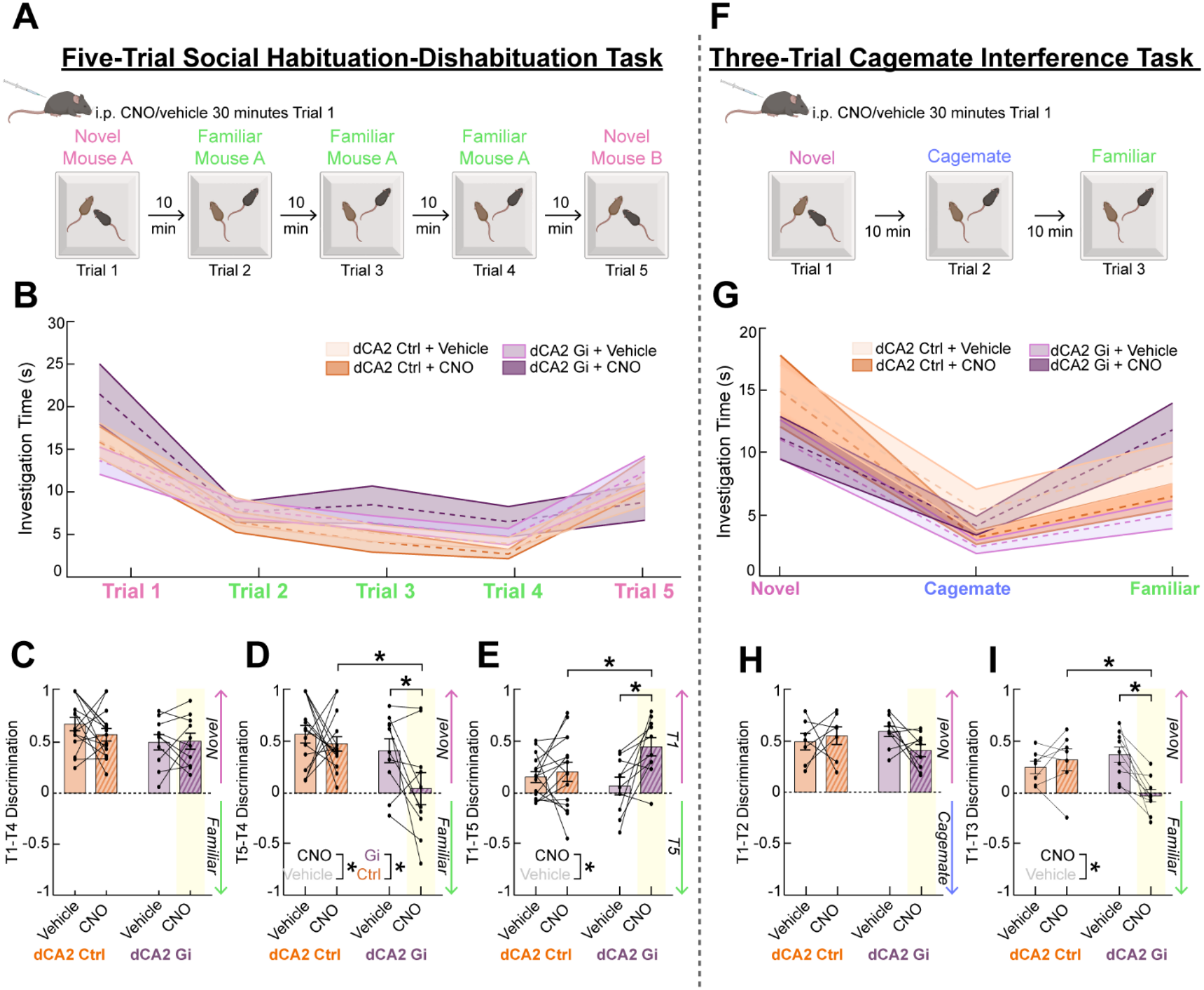
Chemogenetic inhibition of dCA2 PV+ impairs the ability to discriminate between social stimuli. **A.** Behavioral paradigm to investigate habituation and dishabituation to novel social stimuli. **B.** Investigation time across trials. Dashed lines and shading indicate mean and SEM, respectively. (dCA2 Ctrl n = 15; dCA2 Gi n = 10). **C.** dCA2 PV+ cell inhibition did not affect the ability to habituate to mouse A between Trial 1 and Trial 4. (T1 vs. T4 discrimination indices). **D.** dCA2 PV+ cell inhibition impaired dishabituation to social novelty after repeated presentations of a familiar social stimulus (T5 vs. T4 discrimination indices). **E.** dCA2 PV+ cell inhibition disrupted the ability to detect social novelty after repeated presentations of the same social stimulus (T1 vs. T5 discrimination indices). **F.** Behavioral paradigm to investigate susceptibility to interference. **G.** dCA2 PV+ cell inhibition disrupted recognition of a familiar stimulus after a cagemate interference trial (dCA2 Ctrl mice n = 7; dCA2 Gi mice n = 9). **H.** dCA2 PV+ cell inhibition did not affect social novelty preference or retrieval of a long-term social memory (i.e., for a cagemate). (T1 vs. T2 discrimination indices). **I.** PV+ cell inhibition disrupted social novelty detection after presentation of an interfering social stimulus (Trial 1 vs. Trial 3 discrimination indices). In panels C, D, E, H, and I, lines connect repeated measures from the same mouse. Significant main effects are indicated within individual panels. Asterisks indicate significant differences after post hoc correction (\**p*<0.05). Data are presented as mean ± SEM. See also Tables S1 and S4.

**Figure S5.**
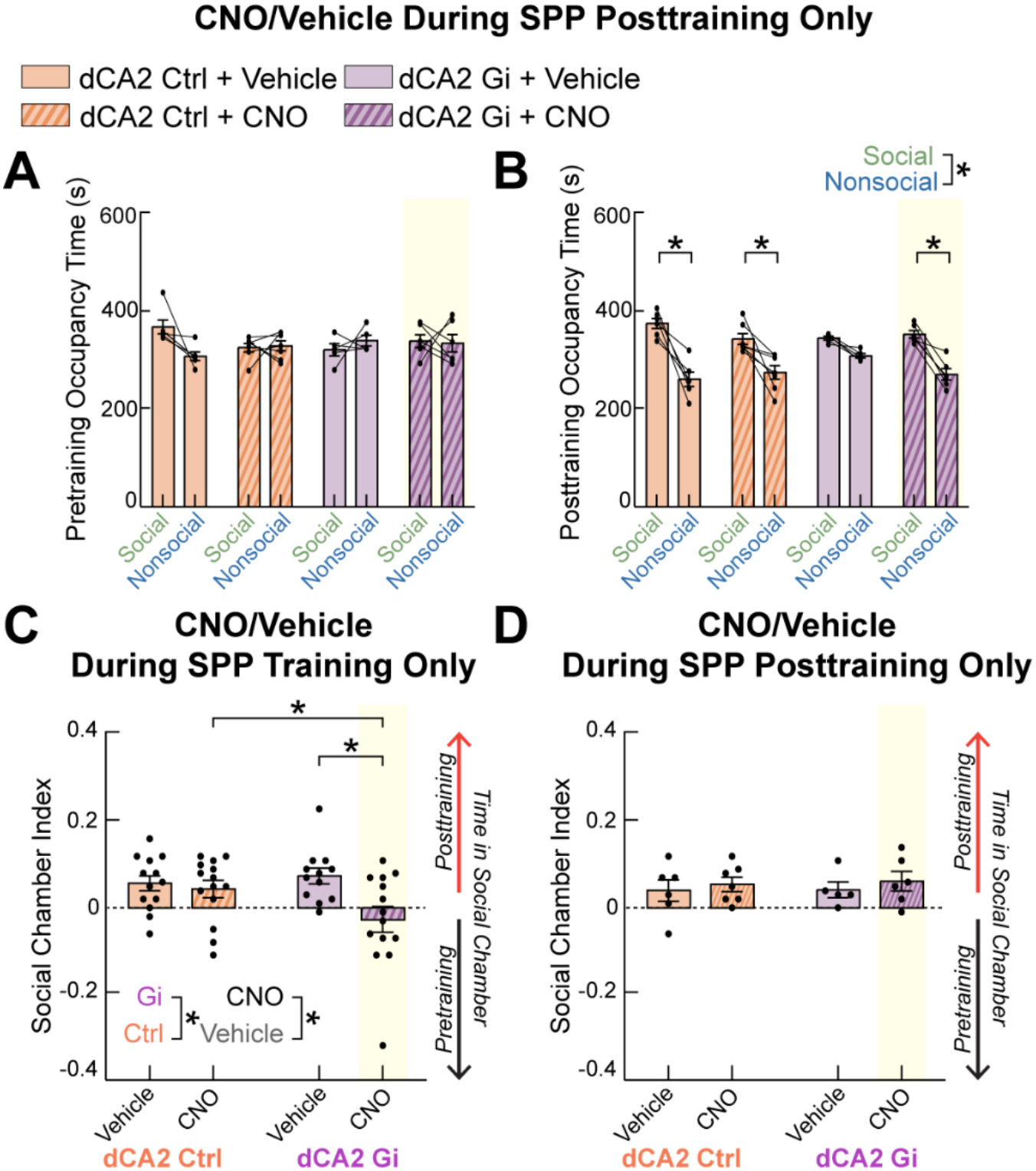
Chemogenetic inhibition of dCA2 PV+ cells during social place preference retrieval does not interfere with posttraining performance. **A.** Before SPP training, mice in all groups exhibited neutral chamber preference (dCA2 Ctrl+Vehicle n = 6; dCA2 Ctrl+CNO n = 7; dCA2 Gi+Vehicle n = 5; dCA2 Gi+CNO n = 6). **B.** dCA2 PV+ cell inhibition during posttraining testing alone did not impair social place preference. **C.** dCA2 PV+ cell inhibition during social place preference training resulted in reduced social chamber indices, reflecting a failure to form a learned association between social experience and place (dCA2 Ctrl+Vehicle n = 13; dCA2 Ctrl+CNO n = 14; dCA2 Gi+Vehicle n = 12; dCA2 Gi+CNO n = 14). **D.** dCA2 PV+ cell inhibition during posttraining testing alone had no effect on social chamber indices. (dCA2 Ctrl+Vehicle n = 6; dCA2 Ctrl+CNO n = 7; dCA2 Gi+Vehicle n = 5; dCA2 Gi+CNO = 6). In panels A and B, lines connect social and nonsocial chamber occupancy times in the same mouse. Significant main effects are indicated within figure panels, and significant post hoc comparisons are indicated with an asterisk (*p<0.05). Data are presented as mean ± SEM. See also Tables S1 and S4.

**Figure S6.**
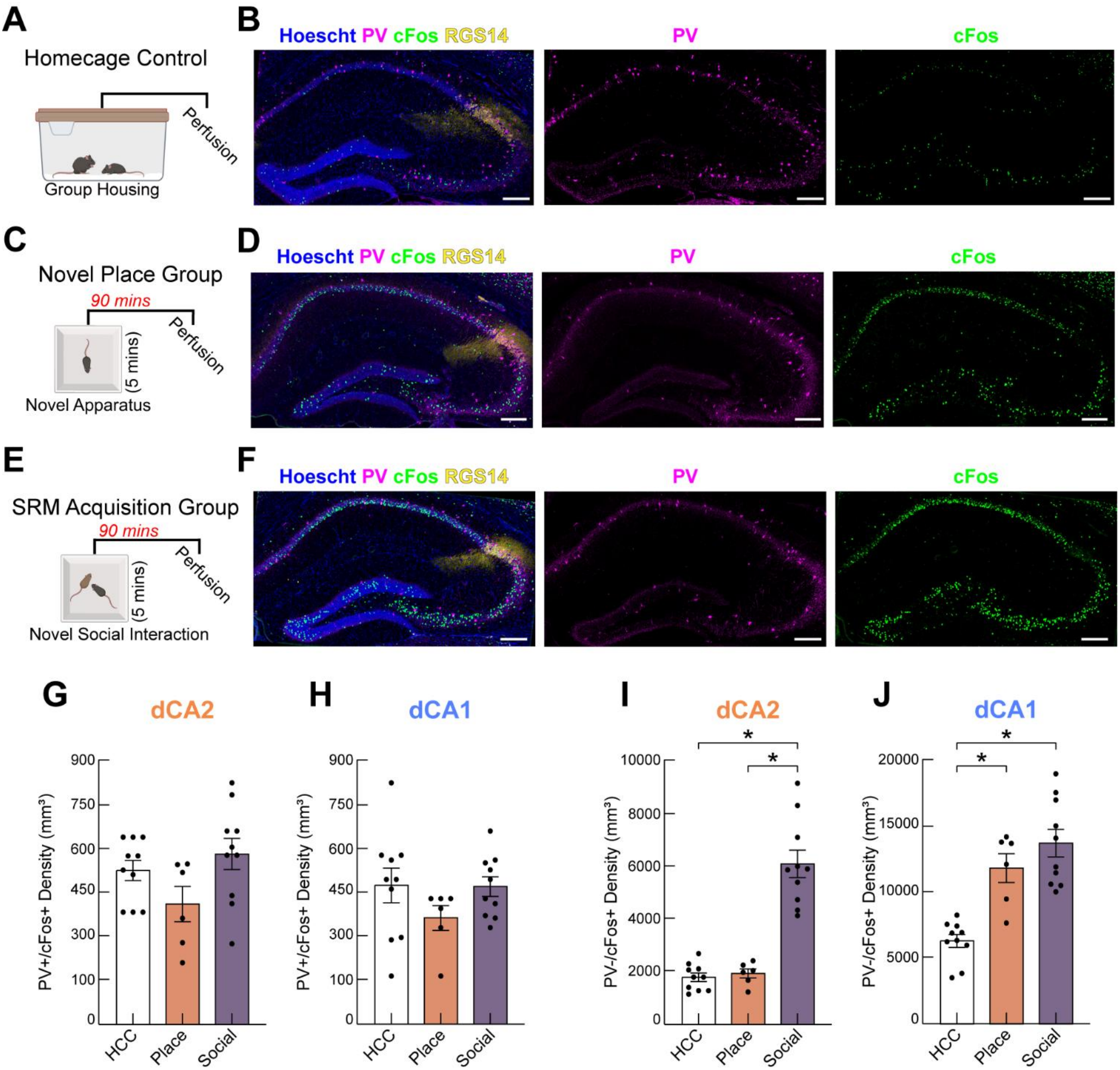
Social, but not nonsocial, novelty increases dCA1 and dCA2 PV-/cFos+ density. **A.** Behaviorally naive mice were perfused to serve as a homecage control group (HCC). **B.** Left: Low magnification confocal image of PV, cFos, and RGS14 labeling in a homecage control mouse (merged image). Middle: Single channel confocal image of PV labeling; Right: Single channel confocal image of cFos labeling. Scale bars = 200 µm. **C.** Mice were perfused 90 minutes after exposure to a novel behavioral apparatus. **D**. Left: Low magnification confocal image from a mouse perfused 90 minutes after novel place exposure. Middle: Single channel confocal image of PV labeling. Right: Single channel confocal image of cFos labeling. Scale bars = 200 µm. **E**. Mice were perfused 90 minutes after novel social exposure during social memory acquisition. **F.** Left: Confocal image from a mouse perfused 90 minutes after novel social exposure (during social memory acquisition). Middle: Single channel confocal image of PV labeling. Right: Single channel confocal image of cFos labeling. Scale bars = 200 µm. **G.** cFos labeling in dCA2 PV+ cells was not affected by social or place novelty. (HCC n = 10; Place n = 6; Social n = 10). **H.** cFos labeling in dCA1 PV+ cells was not affected by social or place novelty. **I.** dCA2 PV-/cFos+ cell density was significantly increased after exposure to social novelty. **J.** In dCA1, PV-/cFos+ cell density was significantly increased after exposure to place and social novelty. Data points indicate individual mice. Significant post hoc comparisons are indicated with an asterisk (*p<0.05). Data are presented as mean ± SEM. See also Tables S3 and S4.

**Figure S7.**
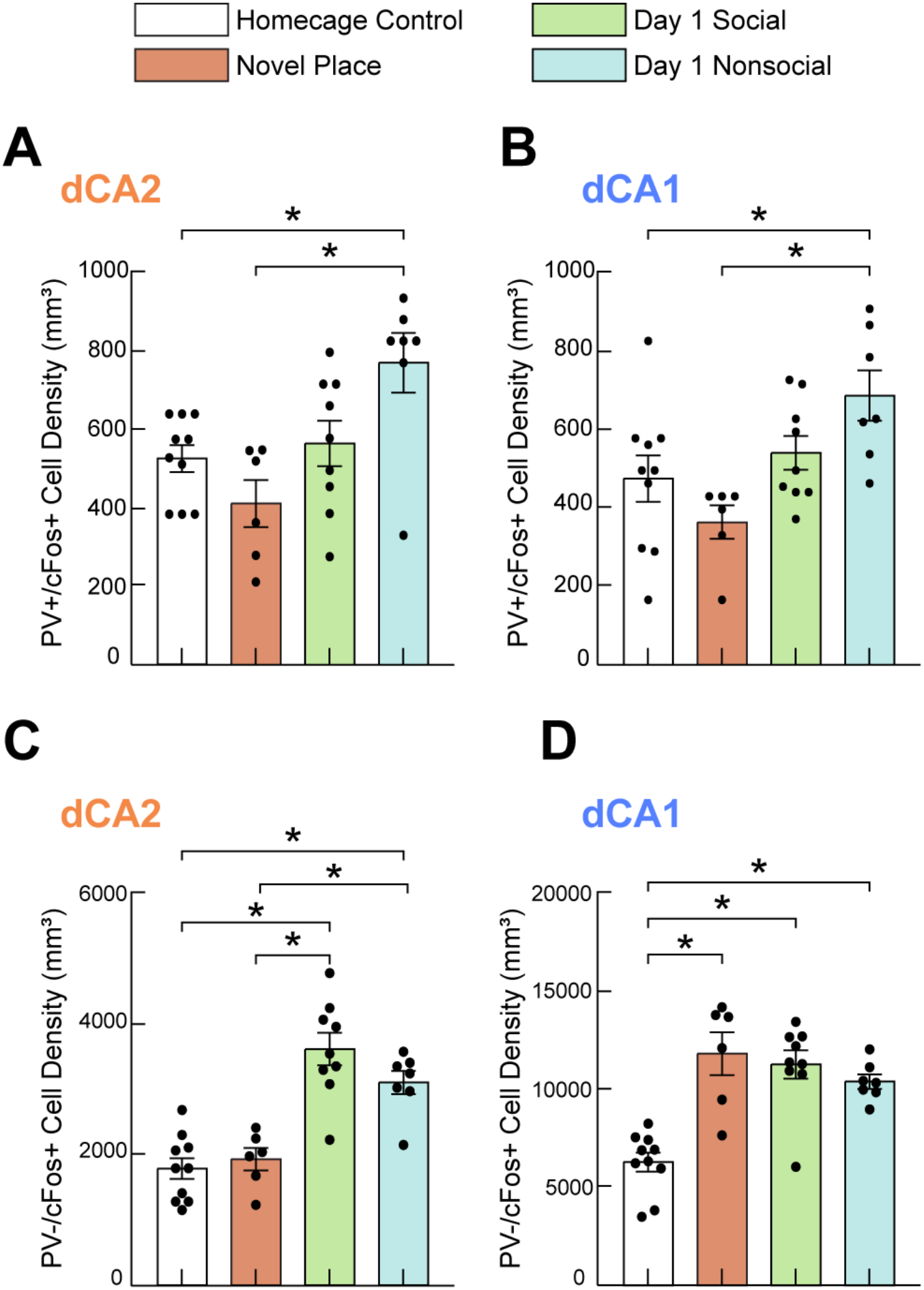
SPP training chamber differentially alters cFos labeling in dCA2 and dCA1 cells. **A.** dCA2 PV+/cFos+ density was significantly higher after a single nonsocial training session, relative to homecage controls and novel place exposed mice. (HCC n = 10; Place n = 6; Day 1 Social = 9; Day 1 Nonsocial = 7). **B.** Relative to homecage controls and novel place exposed mice, dCA1 PV+/cFos+ density was significantly higher after a single exposure to SPP chamber. **C.** dCA2 PV-/cFos+ density was significantly higher after a single exposure to either SPP training chamber relative to homecage controls and novel place group mice. **D.** Relative to homecage control mice, dCA1 PV-/cFos+ density was significantly higher after novel place exposure and SPP training exposure. Data points represent individual mice. Significant post hoc comparisons are indicated with an asterisk (*p<0.05). Data are presented as mean ± SEM. See also Tables S3 and S4. Values corresponding to homecage controls and novel place mice are also shown in Figure S6.

**Figure S8.**
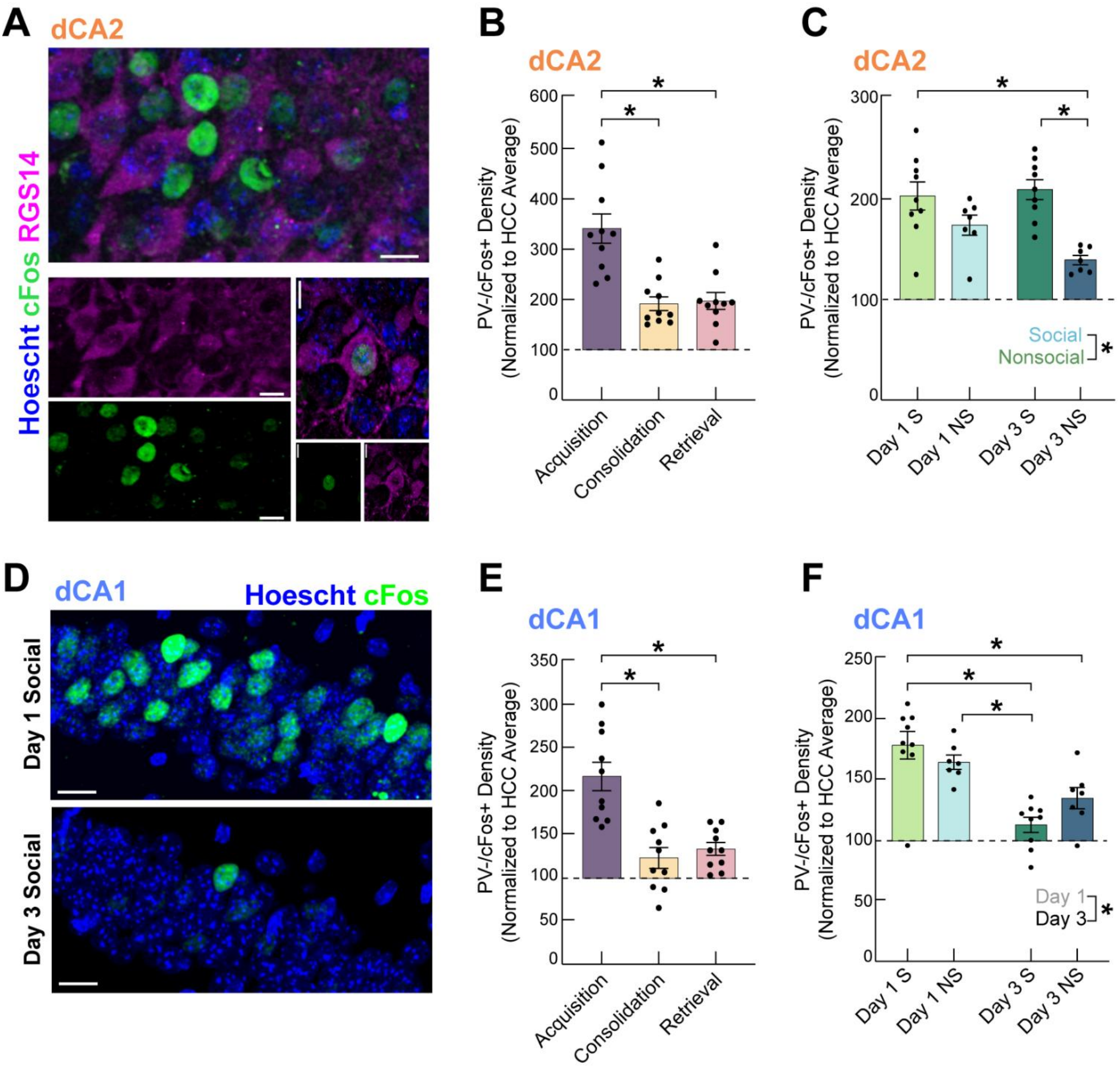
Novel social experience and social place preference training alter cFos labeling in dCA2 and dCA1 PV- cells. **A.** Confocal cFos labeling in dCA2 after exposure to a novel social stimulus. Scale bar = 20 µm. Inset shows cFos labeling in an RGS14+ cell. Inset scale bar = 5 µm. **B.** dCA2 PV-/cFos+ cell density was significantly higher 90 minutes after exposure to a novel mouse (i.e. after social acquisition), compared to six hours after exposure to a novel mouse (i.e. during social memory consolidation), and 90 minutes after exposure to a familiar mouse (i.e. during social memory retrieval) (homecage control mean = 100%). (Acquisition n = 10; Consolidation n = 10; Retrieval n = 10). **C.** In dCA2, the training chamber, rather than training time or the interaction, significantly modulated PV-/cFos+ density. (Day 1 Social n = 9; Day 1 Nonsocial n = 7; Day 3 Social n = 9; Day 3 Nonsocial n = 7). **D.** Confocal image of cFos labeling in dCA1 after a single social chamber exposure (top; Day 1 Social) and after multiple training sessions (bottom; Day 3 Social). **E.** dCA1 PV-/cFos+ cell density was highest during social memory acquisition. **F.** dCA1 PV-/cFos+ density was lower after training experience. Data points represent individual mice. Significant post hoc comparisons are indicated with an asterisk (*p<0.05). Data are presented as mean ± SEM. See also Tables S3 and S4.

**Figure S9.**
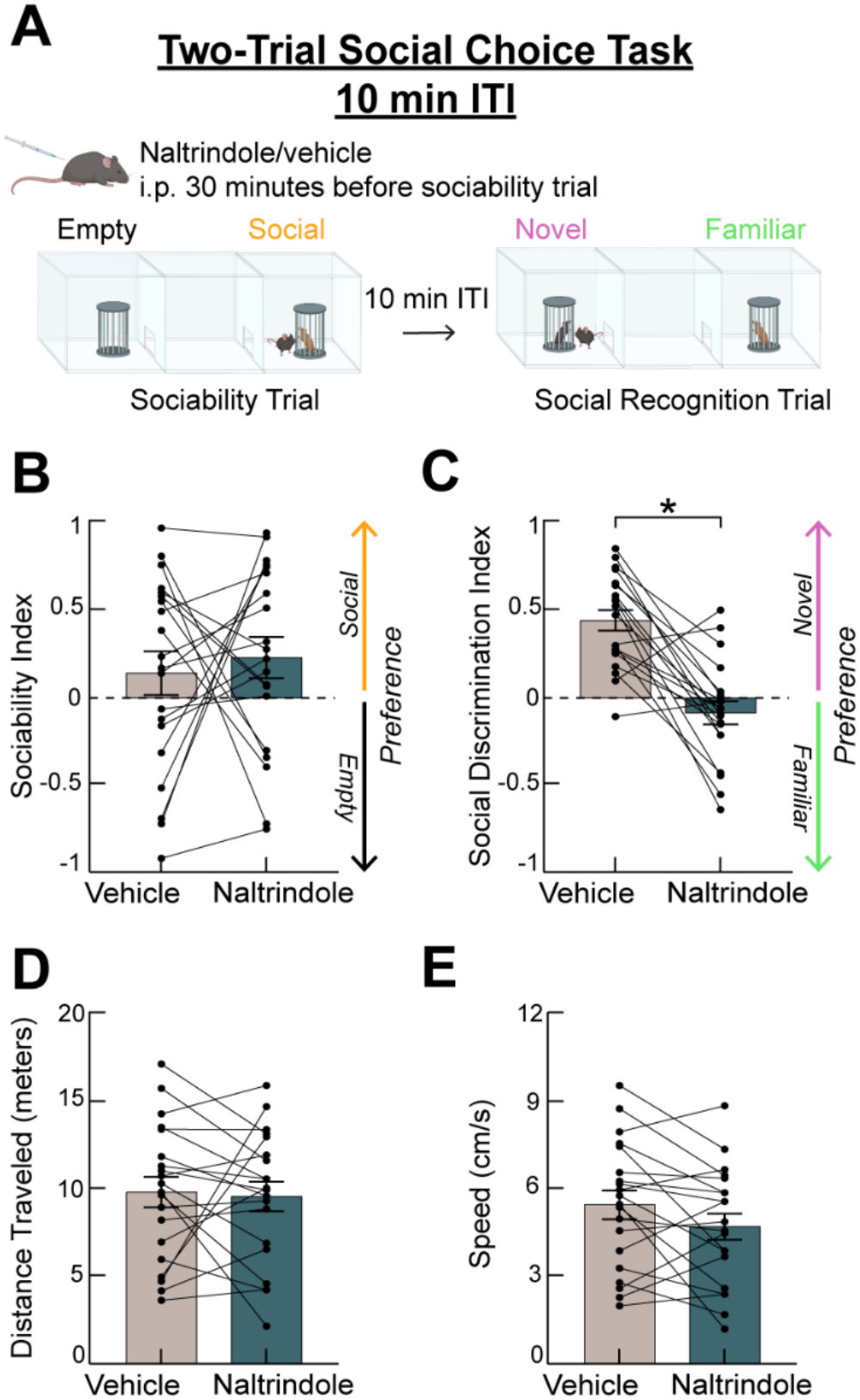
DOR blockade impairs short-term social recognition without affecting locomotion. **A.** Timeline of naltrindole treatment and testing for short-term social recognition with a two-trial social choice task (10-minute ITI). **B.** DOR blockade did not affect overall sociability (n = 20). **C.** DOR blockade impaired discrimination between novel and familiar social stimuli (n = 20). **D.** DOR blockade had no effect on total distance traveled during habituation trials (n = 20). **E.** DOR blockade had no effect on locomotion speed during habituation trials (n = 20). Data points represent individual mice, and lines connect repeated measures from the same mouse. Significant comparisons are indicated with asterisks (*p<0.05). Data are presented as mean ± SEM. See also Table S2.

**Figure S10.**
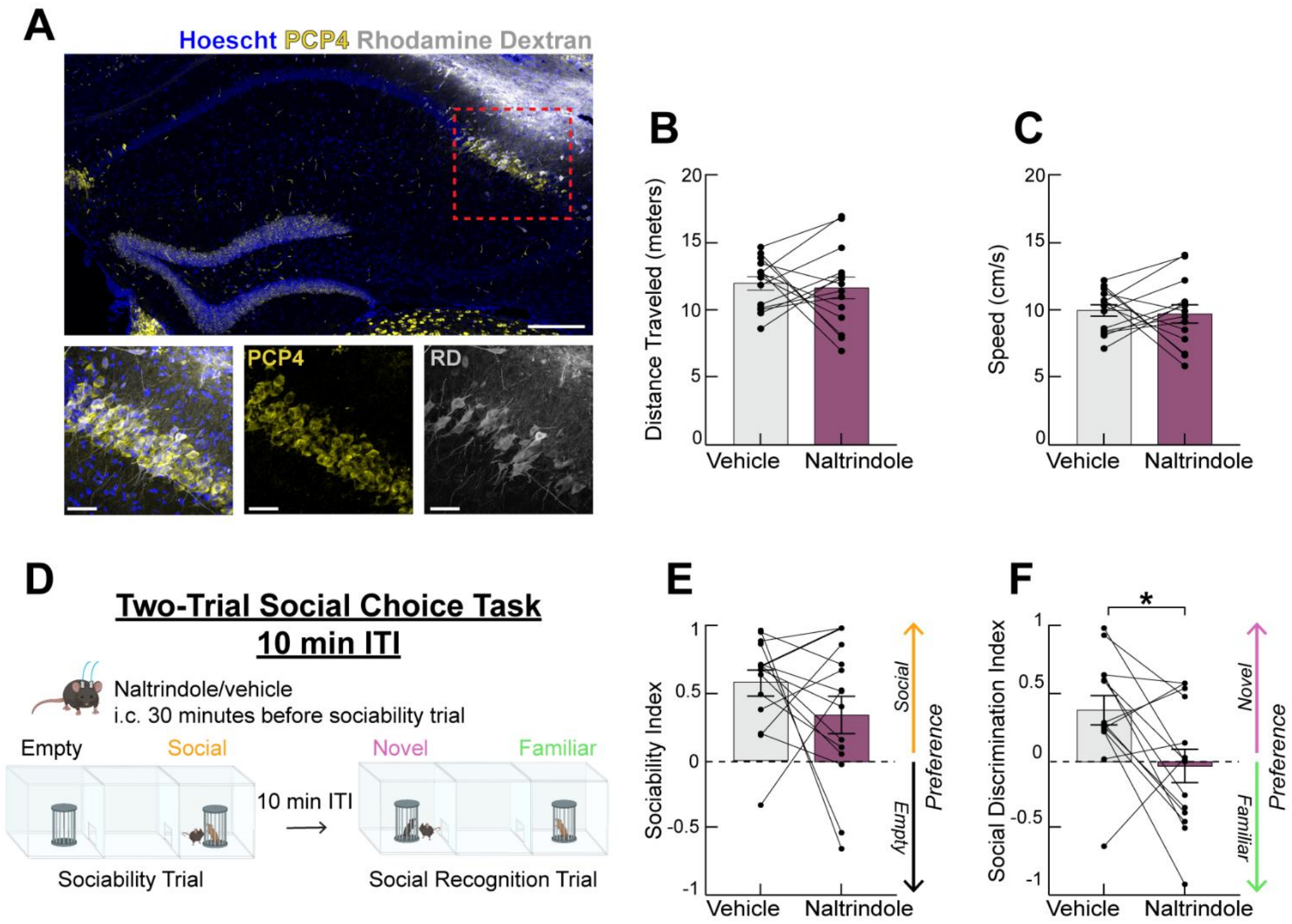
dCA2 DOR blockade impairs short-term social recognition without affecting locomotion. **A.** Top: Confocal image shows labeling for the CA2 marker PCP4 and rhodamine dextran (RD). RD labeling was localized to dCA2. Scale bar = 200 µm. Bottom: Confocal image of RD in dCA2. Scale bar = 50 µm. **B.** dCA2 DOR blockade did not affect total distance traveled during habituation trials (n = 14). **C.** dCA2 DOR blockade did not affect locomotion speed during habituation trials (n = 14). **D.** Timeline of intracranial naltrindole infusion and testing for short-term social recognition with a two-trial social choice task (10-minute ITI). **E.** dCA2 DOR blockade did not affect sociability (n = 14). **F.** dCA2 DOR blockade impaired short-term social recognition (n = 14). Data points represent individual mice, and lines connect repeated measures from the same mouse. Significant comparisons are indicated with asterisks (*p<0.05). Data are presented as mean ± SEM. See also Table S2.

**Figure S11.**
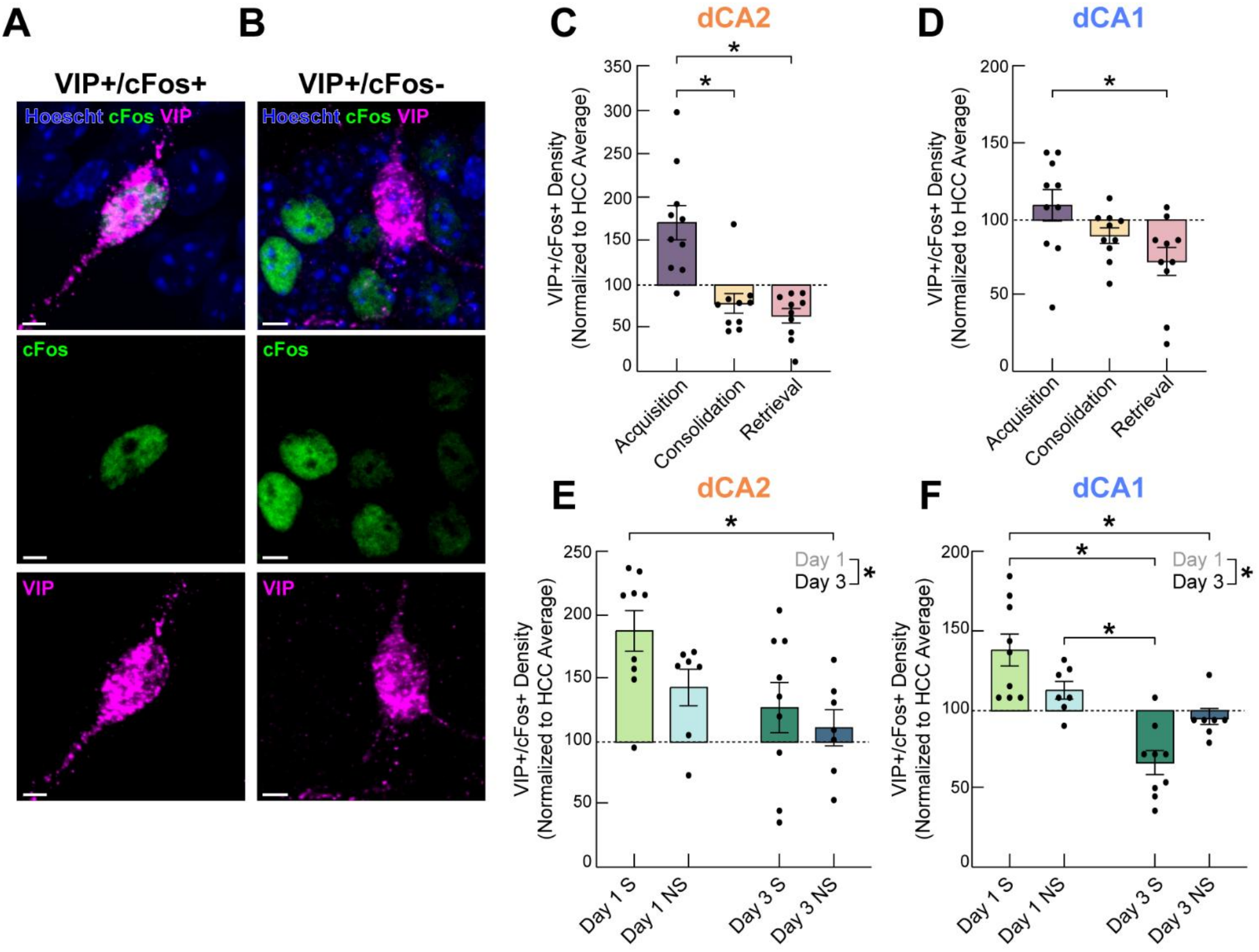
cFos labeling in dCA2 and dCA1 VIP+ cells is sensitive to novel social information. **A.** High-magnification confocal image of a dCA1 VIP+/cFos+ cell. Scale bar = 5 µm. **B.** High-magnification confocal image of a dCA1 VIP+/cFos- cell. Scale bar = 5 µm. **C.** dCA2, VIP+/cFos+ density was highest during presumptive social memory acquisition. (homecage control mean = 100%). (Acquisition n = 10; Consolidation n = 10; Retrieval n = 10). **D.** dCA1 VIP+/cFos+ density is lowest during presumptive social memory retrieval. (Acquisition n = 10; Consolidation n = 10; Retrieval n = 10). **E.** dCA2 VIP+/cFos+ cell density was highest after a single social training session. (Day 1 Social group n = 9; Day 1 Nonsocial n = 7; Day 3 Social n = 9; Day 3 Nonsocial = 7). **F.** dCA1 VIP+/cFos+ cell density was highest after a single social training session, but this effect was mediated by a significant training chamber:training day interaction. Data points represent individual mice. Significant main effects are indicated in E and F. Significant post hoc comparisons are indicated with asterisks (*p<0.05). Data are presented as mean ± SEM. See also Tables S3 and S4.

**Figure S12.**
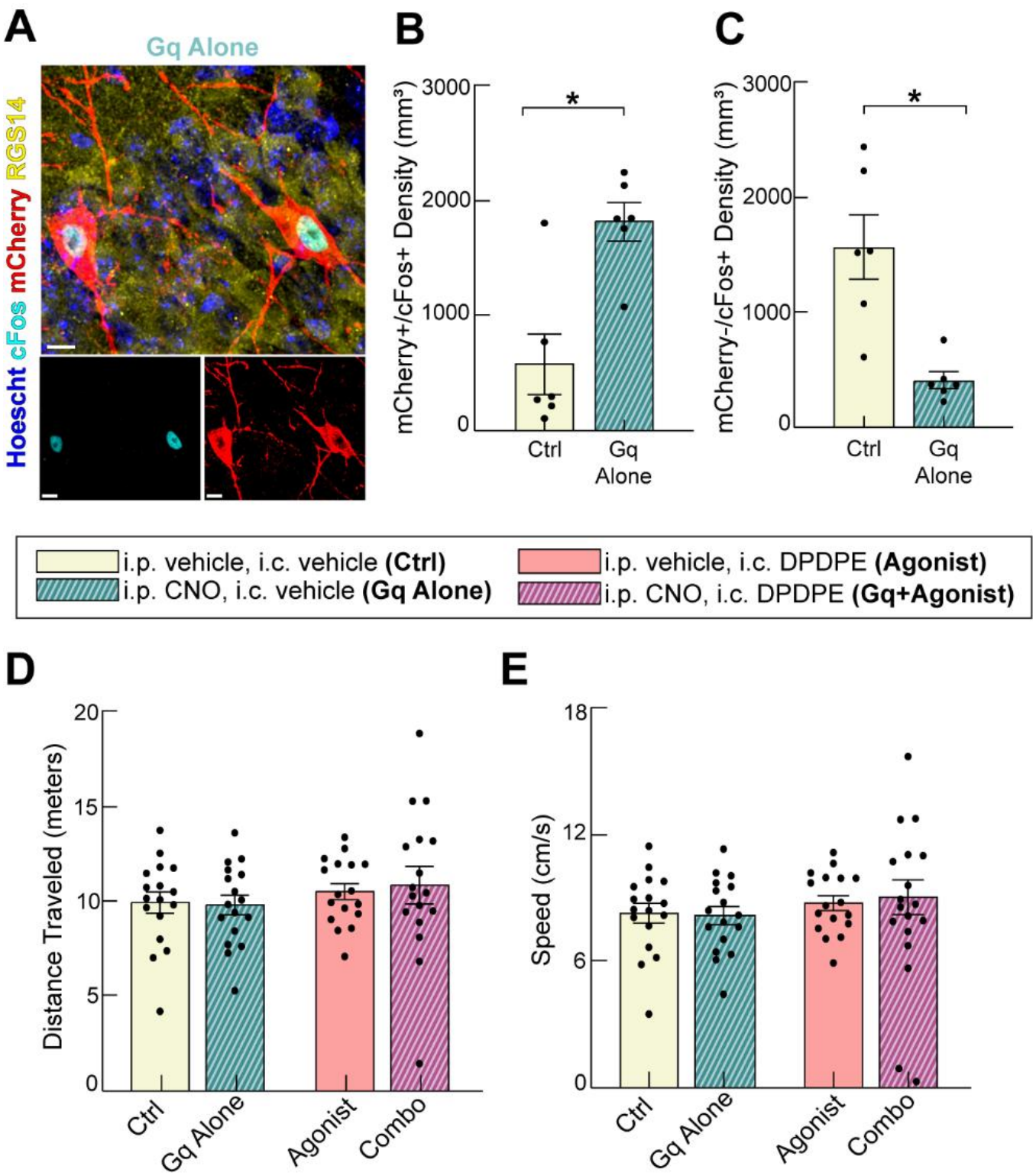
Assessment of CNO efficacy and locomotor behavior in dCA2 Gq mice. **A.** Confocal image of cFos+ labeling in dCA2 mCherry+ cells in a dCA2-Gq mouse after CNO administration. Scale bar = 10 µm. **B.** mCherry+/cFos+ density was higher in dCA2-Gq mice administered CNO (Gq Alone; n = 6), compared to vehicle (Ctrl; n = 6). **C.** mCherry-/cFos+ density was significantly lower in dCA2 Gq-mice administered CNO. **D.** Distance traveled during habituation was not different across manipulations (n = 17). **E.** Locomotion speed during habituation was not different across manipulations (n = 17). Data points represent individual mice, and lines connect repeated measures from the same mouse. Significant comparisons are indicated with asterisks (*p<0.05). Data are presented as mean ± SEM. See also Table S2.

**Table S1.** Summary of statistical analyses and significant post hoc comparisons for dCA2 PV+ Cre inhibition experiments, including corresponding figure references, effects/comparisons evaluated, test-statistics and p-values. See Table S4 for significant post hoc comparison p-values. N/A: not applicable; statistical analysis discussed in text but not shown.

| **Experiment** | **Outcome Measure** | **Relevant Figure** | **Statistical Test** | **Effect/Comparison** | **Test Statistic** |
|---|---|---|---|---|---|
| dCA2-Gi DREADD | mCherry+ Cell Density (mm<sup>3</sup>) | N/A | Unpaired t-test | dCA2 Ctrl+CNO vs. dCA2 Gi+CNO | t(10) = 0.80, p = 0.44 |
| dCA2-Gi DREADD | mCherry+/cFos+ Density (mm<sup>3</sup>) | Fig. S1B | Unpaired t-test | **dCA2 Ctrl+CNO vs. dCA2 Gi+CNO** | **t(10) = 4.26, p = 0.001** |
| dCA2-Gi DREADD | mCherry-/cFos+ Density (mm<sup>3</sup>) | Fig. S1C | Unpaired t-test | **dCA2 Ctrl+CNO vs. dCA2 Gi+CNO** | **t(10) = 5.54, p = 0.0002** |
| dCA2-Gi DREADD | mCherry+/pPDH+ Density (mm<sup>3</sup>) | Fig. S1E | Unpaired t-test | **dCA2 Ctrl+CNO vs. dCA2 Gi+CNO** | **t(10) = 11.47, p < 0.0001** |
| dCA2-Gi DREADD | Distance Traveled | Fig. S1F | 2-Way RM ANOVA | Treatment Effect (CNO vs. Vehicle) | F(1,38) = 0.10, p = 0.76 |
|  |  |  |  | Virus Effect (Ctrl vs. Gi) | F(1,38) = 0.04, p = 0.84 |
|  |  |  |  | Treatment x Virus Interaction | F(1,38) = 0.09, p = 0.76 |
| dCA2-Gi DREADD | Speed | Fig. S1G | 2-Way RM ANOVA | Treatment Effect (CNO vs. Vehicle) | F(1,38) = 0.13, p = 0.73 |
|  |  |  |  | Virus Effect (Ctrl vs. Gi) | F(1,38) = 0.02, p = 0.90 |
|  |  |  |  | Treatment x Virus Interaction | F(1,38) = 0.10, p = 0.75 |
| dCA2-Gi DREADD | DSIT Social Discrimination Index – Trial 1 Injections | Fig. 1C | 2-Way RM ANOVA | **Virus Effect (Ctrl vs. Gi)** | **F(1,18) = 10.43, p = 0.005** |
|  |  |  |  | **Treatment Effect (CNO vs. Vehicle)** | **F(1,18) = 12.03, p = 0.003** |
|  |  |  |  | **Treatment x Virus Interaction** | **F(1,18) = 23.25, p = 0.0001** |
| dCA2-Gi DREADD | DSIT Investigation Times – Trial 1 Injections | Fig. S2A | 3-Way RM ANOVA | **Trial Effect (Trial 1 vs. Trial 2)** | **F(1,18) = 43.97, p < 0.0001** |
|  |  |  |  | Virus Effect (Ctrl vs. Gi) | F(1,18) = 0.02, p = 0.89 |
|  |  |  |  | Treatment Effect (CNO vs. Vehicle) | F(1,18) = 2.12, p = 0.16 |
|  |  |  |  | Trial x Virus Interaction | F(1,18) = 3.78, p = 0.07 |
|  |  |  |  | **Trial x Treatment Interaction** | **F(1,18) = 7.41, p = 0.01** |
|  |  |  |  | **Virus x Treatment Interaction** | **F(1,18) = 5.95, p = 0.02** |
|  |  |  |  | **Trial x Virus x Treatment Interaction** | **F(1,18) = 12.61, p = 0.002** |
| dCA2-Gi DREADD | DSIT Social Discrimination Index – Both Trial Injections | N/A | 2-Way RM ANOVA | **Virus Effect (Ctrl vs. Gi)** | **F(1,23) = 13.01, p = 0.001** |
|  |  |  |  | **Treatment Effect (CNO vs. Vehicle)** | **F(1,23) = 6.27, p = 0.02** |
|  |  |  |  | Treatment x Virus Interaction | F(1,23) = 3.42, p = 0.07 |
| dCA2-Gi DREADD | DSIT Investigation Times – Both Trial Injections | Fig. S2B | 3-Way RM ANOVA | **Trial Effect (Trial 1 vs. Trial 2)** | **F(1,23) = 111.3, p < 0.0001** |
|  |  |  |  | Virus Effect (Ctrl vs. Gi) | F(1,23) = 3.84, p = 0.06 |
|  |  |  |  | **Treatment Effect (CNO vs. Vehicle)** | **F(1,23) = 7.35, p = 0.01** |
|  |  |  |  | Trial x Virus Interaction | F(1,23) = 1.96, p = 0.17 |
|  |  |  |  | Trial x Treatment Interaction | F(1,23) = 1.53, p = 0.22 |
|  |  |  |  | Virus x Treatment Interaction | F(1,23) = 1.87, p = 0.18 |
|  |  |  |  | Trial x Virus x Treatment Interaction | F(1,23) = 3.22, p = 0.08 |
| dCA2-Gi DREADD | DSIT Social Discrimination Index – Trial 2 Injections | N/A | 2-Way RM ANOVA | Virus Effect (Ctrl vs. Gi) | F(1,18) = 0.05, p = 0.81 |
|  |  |  |  | Treatment Effect (CNO vs. Vehicle) | F(1,18) = 1.26, p = 0.28 |
|  |  |  |  | Treatment x Virus Interaction | F(1,18) = 0.58, p = 0.46 |
| dCA2-Gi DREADD | DSIT Investigation Times – Trial 2 Injections | Fig. S2C | 3-Way RM ANOVA | **Trial Effect (Trial 1 vs. Trial 2)** | **F(1,18) = 68.26, p < 0.0001** |
|  |  |  |  | Virus Effect (Ctrl vs. Gi) | F(1,18) = 0.02, p = 0.90 |
|  |  |  |  | Treatment Effect (CNO vs. Vehicle) | F(1,18) = 0.13, p = 0.72 |
|  |  |  |  | Trial x Virus Interaction | F(1,18) = 0.002, p = 0.96 |
|  |  |  |  | Trial x Treatment Interaction | F(1,18) = 0.02, p = 0.90 |
|  |  |  |  | Virus x Treatment Interaction | F(1,18) = 0.01, p = 0.92 |
|  |  |  |  | Trial x Virus x Treatment Interaction | F(1,18) = 0.61, p = 0.44 |
| dCA2-Gi DREADD | NORT Trial 1 Object Discrimination Index | N/A | 2-Way RM ANOVA | Virus Effect (Ctrl vs. Gi) | F(1,18) = 2.80, p = 0.11 |
|  |  |  |  | Treatment Effect (CNO vs. Vehicle) | F(1,18) = 3.27, p = 0.08 |
|  |  |  |  | Treatment x Virus Interaction | F(1,18) = 0.33, p = 0.57 |
| dCA2-Gi DREADD | NORT Trial 2 Object Discrimination Index | Fig. 1D | 2-Way RM ANOVA | Virus Effect (Ctrl vs. Gi) | F(1,18) = 6.67, p = 0.99 |
|  |  |  |  | Treatment Effect (CNO vs. Vehicle) | F(1,18) = 0.15, p = 0.70 |
|  |  |  |  | Treatment x Virus Interaction | F(1,18) = 1.70, p = 0.21 |
| dCA2-Gi DREADD | NORT Trial 1 Investigation Time | N/A | 3-Way RM ANOVA | Object Effect (Top vs. Bottom) | F(1,18) = 1.30, p = 0.27 |
|  |  |  |  | Virus Effect (Ctrl vs. Gi) | F(1,18) = 0.61, p = 0.45 |
|  |  |  |  | Treatment Effect (CNO vs. Vehicle) | F(1,18) = 0.05, p = 0.82 |
|  |  |  |  | Object x Virus Interaction | F(1,18) = 1.15, p = 0.30 |
|  |  |  |  | Object x Treatment Interaction | F(1,18) = 0.06, p = 0.81 |
|  |  |  |  | Virus x Treatment Interaction | F(1,18) = 0.005, p = 0.95 |
|  |  |  |  | Trial x Virus x Treatment Interaction | F(1,18) = 1.23, p = 0.28 |
| dCA2-Gi DREADD | NORT Trial 2 Investigation Time | N/A | 3-Way RM ANOVA | **Object Effect (Novel vs. Familiar)** | **F(1,18) = 55.99, p < 0.0001** |
|  |  |  |  | Virus Effect (Ctrl vs. Gi) | F(1,18) = 0.02, p = 0.90 |
|  |  |  |  | Treatment Effect (CNO vs. Vehicle) | F(1,18) = 0.05, p = 0.82 |
|  |  |  |  | Object x Virus Interaction | F(1,18) = 0.03, p = 0.88 |
|  |  |  |  | Object x Treatment Interaction | F(1,18) = 0.21, p = 0.65 |
|  |  |  |  | Virus x Treatment Interaction | F(1,18) = 0.01, p = 0.93 |
|  |  |  |  | Trial x Virus x Treatment Interaction | F(1,18) = 1.37, p = 0.26 |
| dCA2-Gi DREADD | Two-Trial Social Choice (10 min ITI) Sociability Index | Fig. S3B | 2-Way RM ANOVA | Virus Effect (Ctrl vs. Gi) | F(1,14) = 0.13, p = 0.72 |
|  |  |  |  | Treatment Effect (CNO vs. Vehicle) | F(1,14) = 0.01, p = 0.91 |
|  |  |  |  | Virus x Treatment Interaction | F(1,14) = 3.09, p = 0.10 |
| dCA2-Gi DREADD | Two-Trial Social Choice (10 min ITI) Social Discrimination Index | Fig. S3C | 2-Way RM ANOVA | **Virus Effect (Ctrl vs. Gi)** | **F(1,14) = 11.95, p = 0.004** |
|  |  |  |  | **Treatment Effect (CNO vs. Vehicle)** | **F(1,14) = 14.12, p = 0.002** |
|  |  |  |  | Virus x Treatment Interaction | F(1,14) = 2.40, p = 0.14 |
| dCA2-Gi DREADD | Five-Trial Task: Investigation Time | Fig. S4B | 3-Way RM ANOVA | **Trial Effect (Trials 1-5)** | **F(4,92) = 44.50, p < 0.0001** |
|  |  |  |  | Virus Effect (Ctrl vs. Gi) | F(1,23) = 1.80, p = 0.19 |
|  |  |  |  | Treatment Effect (CNO vs. Vehicle) | F(1,23) = 0.90, p = 0.35 |
|  |  |  |  | Trial x Virus Interaction | F(4,92) = 0.72, p = 0.58 |
|  |  |  |  | **Trial x Treatment Interaction** | **F(4,92) = 3.13, p = 0.02** |
|  |  |  |  | Virus x Treatment Interaction | F(1,23) = 0.44, p = 0.51 |
|  |  |  |  | Trial x Virus x Treatment Interaction | F(4,92) = 1.73, p = 0.15 |
| dCA2-Gi DREADD | Five-Trial Task: T1 vs. T4 Discrimination Index | Fig. S4C | 2-Way RM ANOVA | Virus Effect (Ctrl vs. Gi) | F(1,23) = 2.60, p = 0.12 |
|  |  |  |  | Treatment Effect (CNO vs. Vehicle) | F(1,23) = 0.50, p = 0.49 |
|  |  |  |  | Trial x Virus Interaction | F(1,23) = 0.77, p = 0.39 |
| dCA2-Gi DREADD | Five-Trial Task: T5 vs. T4 Discrimination Index | Fig. S4D | 2-Way RM ANOVA | **Virus Effect (Ctrl vs. Gi)** | **F(1,23) = 8.82, p = 0.007** |
|  |  |  |  | **Treatment Effect (CNO vs. Vehicle)** | **F(1,23) = 4.71, p = 0.04** |
|  |  |  |  | Trial x Virus Interaction | F(1,23) = 1.68, p = 0.21 |
| dCA2-Gi DREADD | Five-Trial Task: T1 vs. T5 Discrimination Index | Fig. S4E | 2-Way RM ANOVA | Virus Effect (Ctrl vs. Gi) | F(1,23) = 0.82, p = 0.37 |
|  |  |  |  | **Treatment Effect (CNO vs. Vehicle)** | **F(1,23) = 7.51, p = 0.01** |
|  |  |  |  | **Trial x Virus Interaction** | **F(1,23) = 4.41, p = 0.04** |
| dCA2-Gi DREADD | Three-Trial Task: Investigation Time | Fig. S4G | 3-Way RM ANOVA | **Trial Effect (Trials 1-3)** | **F(2,28) = 51.83, p < 0.0001** |
|  |  |  |  | Virus Effect (Ctrl vs. Gi) | F(1,14) = 0.89, p = 0.36 |
|  |  |  |  | Treatment Effect (CNO vs. Vehicle) | F(1,14) = 0.35, p = 0.56 |
|  |  |  |  | Trial x Virus Interaction | F(2,28) = 3.17, p = 0.05 |
|  |  |  |  | Trial x Treatment Interaction | F(2,28) = 1.87, p = 0.17 |
|  |  |  |  | **Virus x Treatment Interaction** | **F(1,14) = 5.08, p = 0.04** |
|  |  |  |  | **Trial x Virus x Treatment Interaction** | **F(2,28) = 6.07, p = 0.007** |
| dCA2-Gi DREADD | Three-Trial Task: T1 vs. T2 Discrimination Index | Fig. S4H | 2-Way RM ANOVA | Virus Effect (Ctrl vs. Gi) | F(1,14) = 0.19, p = 0.67 |
|  |  |  |  | Treatment Effect (CNO vs. Vehicle) | F(1,14) = 0.64, p = 0.44 |
|  |  |  |  | Trial x Virus Interaction | F(1,14) = 2.26, p = 0.15 |
| dCA2-Gi DREADD | Three-Trial Task: T1 vs. T2 Discrimination Index | Fig. S4I | 2-Way RM ANOVA | Virus Effect (Ctrl vs. Gi) | F(1,14) = 1.66, p = 0.22 |
|  |  |  |  | **Treatment Effect (CNO vs. Vehicle)** | **F(1,14) = 6.37, p = 0.02** |
|  |  |  |  | **Trial x Virus Interaction** | **F(1,14) = 13.30, p = 0.003** |
| dCA2-Gi DREADD | dCA2 Gi+Veh: Change in Social Chamber Preference (%) | Fig. 2C | Paired t-test | **Pretraining Social Chamber Percentage vs. Posttraining Social Chamber Percentage** | **t(11) = 14.33, p < 0.0001** |
| dCA2-Gi DREADD | Pretraining Chamber Occupancy Time (CNO During Training) | Fig. 2D | 3-Way RM ANOVA | Chamber Effect (Social vs. Nonsocial) | F(1,49) = 1.22, p = 0.27 |
|  |  |  |  | Virus Effect (Ctrl vs. Gi) | F(1,49) = 3.01, p = 0.05 |
|  |  |  |  | Treatment Effect (CNO vs. Vehicle) | F(1,49) = 0.32, p = 0.58 |
|  |  |  |  | Chamber x Virus Interaction | F(1,49) = 0.45, p = 0.51 |
|  |  |  |  | Chamber x Treatment Interaction | F(1,49) = 0.27, p = 0.60 |
|  |  |  |  | Virus x Treatment Interaction | F(1,49) = 0.06, p = 0.81 |
|  |  |  |  | Chamber x Virus x Treatment Interaction | F(1,49) = 0.19, p = 0.66 |
| dCA2-Gi DREADD | Posttraining Chamber Occupancy Time (CNO During Training) | Fig. 2F | 3-Way RM ANOVA | **Chamber Effect (Social vs. Nonsocial)** | **F(1,49) = 14.35, p = 0.0004** |
|  |  |  |  | Virus Effect (Ctrl vs. Gi) | F(1,49) = 0.04, p = 0.83 |
|  |  |  |  | Treatment Effect (CNO vs. Vehicle) | F(1,49) = 0.0004, p = 0.98 |
|  |  |  |  | **Chamber x Virus Interaction** | **F(1,49) = 5.49, p = 0.02** |
|  |  |  |  | **Chamber x Treatment Interaction** | **F(1,49) = 10.66, p = 0.002** |
|  |  |  |  | Virus x Treatment Interaction | F(1,49) = 0.85, p = 0.36 |
|  |  |  |  | **Chamber x Virus x Treatment Interaction** | **F(1,49) = 6.56, p = 0.01** |
| dCA2-Gi DREADD | Pretraining Chamber Occupancy Time (CNO During Posttraining) | Fig. S5A | 3-Way RM ANOVA | Chamber Effect (Social vs. Nonsocial) | F(1,20) = 0.92, p = 0.35 |
|  |  |  |  | Virus Effect (Ctrl vs. Gi) | F(1,20) = 0.03, p = 0.87 |
|  |  |  |  | Treatment Effect (CNO vs. Vehicle) | F(1,20) = 0.12, p = 0.73 |
|  |  |  |  | Chamber x Virus Interaction | F(1,20) = 2.66, p = 0.12 |
|  |  |  |  | Chamber x Treatment Interaction | F(1,20) = 0.86, p = 0.36 |
|  |  |  |  | Virus x Treatment Interaction | F(1,20) = 2.01, p = 0.17 |
|  |  |  |  | Chamber x Virus x Treatment Interaction | F(1,20) = 4.01, p = 0.06 |
| dCA2-Gi DREADD | Posttraining Chamber Occupancy Time (CNO During Posttraining) | Fig. S5B | 3-Way RM ANOVA | **Chamber Effect (Social vs. Nonsocial)** | F(1,20) = 77.70, p < 0.0001 |
|  |  |  |  | Virus Effect (Ctrl vs. Gi) | F(1,20) = 0.69, p = 0.41 |
|  |  |  |  | Treatment Effect (CNO vs. Vehicle) | F(1,20) = 2.81, p = 0.10 |
|  |  |  |  | Chamber x Virus Interaction | F(1,20) = 3.49, p = 0.07 |
|  |  |  |  | Chamber x Treatment Interaction | F(1,20) = 0.000003, p = 0.99 |
|  |  |  |  | Virus x Treatment Interaction | F(1,20) = 0.17, p = 0.68 |
|  |  |  |  | **Chamber x Virus x Treatment Interaction** | **F(1,20) = 7.20, p = 0.01** |
| dCA2-Gi DREADD | Posttraining Chamber Index (CNO During Training) | N/A | 2-Way ANOVA | **Virus Effect (Ctrl vs. Gi)** | **F(1,49) = 6.18, p = 0.01** |
|  |  |  |  | **Treatment Effect (CNO vs. Vehicle)** | **F(1,49) = 11.04, p = 0.002** |
|  |  |  |  | **Virus x Treatment Interaction** | **F(1,49) = 5.95, p = 0.02** |
| dCA2-Gi DREADD | Posttraining Chamber Index (CNO During Posttraining Testing) | N/A | 2-Way ANOVA | Virus Effect (Ctrl vs. Gi) | F(1,20) = 3.61, p = 0.07 |
|  |  |  |  | Treatment Effect (CNO vs. Vehicle) | F(1,20) = 0.02, p = 0.88 |
|  |  |  |  | **Virus x Treatment Interaction** | **F(1,20) = 6.97, p = 0.02** |
| dCA2-Gi DREADD | Social Chamber Index (CNO During Training) | Fig. S5C | 2-Way ANOVA | Virus Effect (Ctrl vs. Gi) | F(1,49) = 1.42, p = 0.24 |
|  |  |  |  | **Treatment Effect (CNO vs. Vehicle)** | **F(1,49) = 6.53, p = 0.01** |
|  |  |  |  | Virus x Treatment Interaction | F(1,49) = 3.84, p = 0.05 |

**Table S2.** Summary of statistical analyses and significant post hoc comparisons for dCA1 PV+ Cre inhibition, systemic naltrindole, dCA2-naltrindole, and Gq/DOR Agonist experiments, including corresponding figure references, effects/comparisons evaluated, test-statistics and p-values. See Table S4 for significant post hoc comparison p-values. N/A: not applicable; statistical analysis discussed in text but not shown. *Main Effect /Interaction reached statistical significance, but there were no significant post hoc comparisons after correcting for multiple comparisons.

| **Experiment** | **Outcome Measure** | **Relevant Figure** | **Statistical Test** | **Effect/Comparison** | **Test Statistic** |
|---|---|---|---|---|---|
| dCA1-Gi DREADD | DSIT Investigation Times | N/A | 3-Way RM ANOVA | **Trial Effect (Trial 1 vs. Trial 2)** | **F(1,21) = 147.2, p < 0.0001** |
|  |  |  |  | Virus Effect (Ctrl vs. Gi) | F(1,21) = 0.02, p = 0.90 |
|  |  |  |  | Treatment Effect (CNO vs. Vehicle) | F(1,21) = 0.13, p = 0.72 |
|  |  |  |  | Trial x Virus Interaction | F(1,21) = 0.21, p = 0.65 |
|  |  |  |  | Trial x Treatment Interaction | F(1,21) = 1.51, p = 0.23 |
|  |  |  |  | Virus x Treatment Interaction | F(1,21) = 0.51, p = 0.48 |
|  |  |  |  | Trial x Virus x Treatment Interaction | F(1,21) = 0.25, p = 0.62 |
| dCA1-Gi DREADD | DSIT Social Discrimination Indices | Fig. 1F | 2-Way RM ANOVA | Virus Effect (Ctrl vs. Gi) | F(1,21) = 0.84, p = 0.37 |
|  |  |  |  | Treatment Effect (CNO vs. Vehicle) | F(1,21) = 0.41, p = 0.53 |
|  |  |  |  | Treatment x Virus Interaction | F(1,21) = 0.58, p = 0.45 |
| dCA1-Gi DREADD | NORT Trial 1 Investigation Time | N/A | 3-Way RM ANOVA | Object Effect (Top vs. Bottom) | F(1,23) = 0.02, p = 0.87 |
|  |  |  |  | Virus Effect (Ctrl vs. Gi) | F(1,23) = 0.0000001, p > 0.99 |
|  |  |  |  | **Treatment Effect (CNO vs. Vehicle)\*** | **F(1,23) = 5.16, p = 0.03** |
|  |  |  |  | Object x Virus Interaction | F(1,23) = 0.77, p = 0.38 |
|  |  |  |  | Object x Treatment Interaction | F(1,23) = 0.007, p = 0.93 |
|  |  |  |  | **Virus x Treatment Interaction\*** | **F(1,23) = 9.13, p = 0.006** |
|  |  |  |  | **Trial x Virus x Treatment Interaction\*** | **F(1,23) = 2.29, p = 0.14** |
| dCA1-Gi DREADD | NORT Trial 1 Object Discrimination Index | N/A | 2-Way RM ANOVA | Object Effect (Top vs. Bottom) | F(1,23) = 0.03, p = 0.87 |
|  |  |  |  | Virus Effect (Ctrl vs. Gi) | F(1,23) = 0.05, p = 0.82 |
|  |  |  |  | Treatment Effect (CNO vs. Vehicle) | F(1,23) = 0.39, p = 0.54 |
| dCA1-Gi DREADD | NORT Trial 2 Investigation Time | N/A | 3-Way RM ANOVA | **Object Effect (Novel vs. Familiar)** | **F(1,23) = 21.84, p = 0.0001** |
|  |  |  |  | Virus Effect (Ctrl vs. Gi) | F(1,23) = 3.09, p = 0.09 |
|  |  |  |  | Treatment Effect (CNO vs. Vehicle) | F(1,23) = 2.46, p = 0.13 |
|  |  |  |  | **Trial x Virus Interaction** | **F(1,23) = 14.86, p = 0.0008** |
|  |  |  |  | **Trial x Treatment Interaction** | **F(1,23) = 19.52, p = 0.0002** |
|  |  |  |  | Virus x Treatment Interaction | F(1,23) = 0.40, p = 0.53 |
|  |  |  |  | **Trial x Virus x Treatment Interaction** | **F(1,23) = 12.62, p = 0.002** |
| dCA1-Gi DREADD | NORT Trial 2 Object Discrimination Index | N/A | 2-Way RM ANOVA | **Virus Effect (Ctrl vs. Gi)** | **F(1,23) = 25.41, p < 0.0001** |
|  |  |  |  | **Treatment Effect (CNO vs. Vehicle)** | **F(1,23) = 17.01, p = 0.0004** |
|  |  |  |  | **Treatment x Virus Interaction** | **F(1,23) = 9.60, p = 0.005** |
| dCA1-Gi DREADD | Pretraining Chamber Occupancy Time | Fig. 2E | 3-Way RM ANOVA | Chamber Effect (Social vs. Nonsocial) | F(1,19) = 2.15, p = 0.16 |
|  |  |  |  | Virus Effect (Ctrl vs. Gi) | F(1,19) = 0.004, p = 0.95 |
|  |  |  |  | Treatment Effect (CNO vs. Vehicle) | F(1,19) = 0.32, p = 0.58 |
|  |  |  |  | Chamber x Virus Interaction | F(1,19) = 0.08, p = 0.78 |
|  |  |  |  | Chamber x Treatment Interaction | F(1,19) = 0.27, p = 0.61 |
|  |  |  |  | Virus x Treatment Interaction | F(1,19) = 0.37, p = 0.55 |
|  |  |  |  | Chamber x Virus x Treatment Interaction | F(1,19) = 2.78, p = 0.11 |
| dCA1-Gi DREADD | Posttraining Chamber Occupancy Time | Fig. 2G | 3-Way RM ANOVA | **Chamber Effect (Social vs. Nonsocial)** | F(1,19) = 10.72, p = 0.004 |
|  |  |  |  | Virus Effect (Ctrl vs. Gi) | F(1,19) = 2.10, p = 0.16 |
|  |  |  |  | Treatment Effect (CNO vs. Vehicle) | F(1,19) = 3.30, p = 0.08 |
|  |  |  |  | Chamber x Virus Interaction | F(1,19) = 0.29, p = 0.60 |
|  |  |  |  | Chamber x Treatment Interaction | F(1,19) = 1.13, p = 0.30 |
|  |  |  |  | Virus x Treatment Interaction | F(1,19) = 0.05, p = 0.82 |
|  |  |  |  | Chamber x Virus x Treatment Interaction | F(1,19) = 2.21, p = 0.15 |
| dCA1-Gi DREADD | Posttraining Chamber Index | N/A | 2-Way ANOVA | Virus Effect (Ctrl vs. Gi) | F(1,19) = 0.15, p = 0.70 |
|  |  |  |  | Treatment Effect (CNO vs. Vehicle) | F(1,19) = 1.31, p = 0.27 |
|  |  |  |  | Virus x Treatment Interaction | F(1,19) = 2.02, p = 0.17 |
| dCA1-Gi DREADD | Social Chamber Index | N/A | 2-Way ANOVA | Virus Effect (Ctrl vs. Gi) | F(1,19) = 0.60, p = 0.45 |
|  |  |  |  | Treatment Effect (CNO vs. Vehicle) | F(1,19) = 0.38, p = 0.55 |
|  |  |  |  | Virus x Treatment Interaction | F(1,19) = 4.28, p = 0.05 |
| Systemic Naltrindole | DSIT – Investigation Time | Fig. 4B | 2-Way RM ANOVA | **Trial Effect (Trial 1 vs. Trial 2)** | **F(1,19) = 22.54, p = 0.0001** |
|  |  |  |  | Treatment Effect (Vehicle vs. Naltrindole) | F(1,19) = 0.22, p = 0.64 |
|  |  |  |  | **Trial x Treatment Interaction** | **F(1,19) = 38.23, p < 0.0001** |
| Systemic Naltrindole | DSIT – Discrimination Indices | Fig. 4C | Paired t-test | **Vehicle vs. Naltrindole** | **t(19) = 7.56, p < 0.0001** |
| Systemic Naltrindole | NORT – Trial 1 Object Discrimination Indices | Fig. 4E | Paired t-test | Vehicle vs. Naltrindole | t(19) = 0.52, p = 0.61 |
| Systemic Naltrindole | NORT – Trial 2 Object Discrimination Indices | Fig. 4F | Paired t-test | **Vehicle vs. Naltrindole** | **t(19) = 5.81, p < 0.0001** |
| Systemic Naltrindole | Pretraining Chamber Occupancy Times* | Fig. 4H | 2-Way RM ANOVA | Chamber Effect (Social vs. Nonsocial) | F(1,9) = 0.08, p = 0.77 |
|  |  |  |  | **Treatment Effect (Vehicle vs. Naltrindole)** | **F(1,9) = 7.83, p = 0.02** |
|  |  |  |  | Chamber x Treatment Interaction | F(1,9) = 0.000001, p = 0.99 |
| Systemic Naltrindole | Pretraining Chamber Index | Fig. 4I | Unpaired t-test | Vehicle vs. Naltrindole | t(18) = 0.02, p = 0.99 |
| Systemic Naltrindole | Posttraining Chamber Occupancy Times | Fig. 4J | 2-Way RM ANOVA | **Chamber Effect (Social vs. Nonsocial)** | **F(1,9) = 5.74, p = 0.04** |
|  |  |  |  | Treatment Effect (Vehicle vs. Naltrindole) | F(1,9) = 0.007, p = 0.93 |
|  |  |  |  | **Chamber x Vehicle Interaction** | **F(1,9) = 25.40, p = 0.0007** |
| Systemic Naltrindole | Posttraining Chamber Index | Fig. 4K | Unpaired t-test | **Vehicle vs. Naltrindole** | **t(18) = 3.66, p = 0.002** |
| Systemic Naltrindole | Two-Trial Social Choice (10 min ITI): Sociability Index | Fig. S9B | Paired t-test | Vehicle vs. Naltrindole | t(19) = 0.47, p = 0.65 |
| Systemic Naltrindole | Two-Trial Social Choice (10 min ITI): Social Recognition Index | Fig. S9C | Paired t-test | **Vehicle vs. Naltrindole** | **t(19) = 5.84, p < 0.0001** |
| Systemic Naltrindole | Distance Traveled | Fig. S9D | Paired t-test | Vehicle vs. Naltrindole | t(19) = 0.28, p = 0.78 |
| Systemic Naltrindole | Speed | Fig. S9E | Paired t-test | Vehicle vs. Naltrindole | t(19) = 1.95, p = 0.07 |
| dCA2 Naltrindole | Distance Traveled | Fig. S10B | Paired t-test | Vehicle vs. Naltrindole | t(13) = 0.34, p = 0.74 |
| dCA2 Naltrindole | Speed | Fig. S10C | Paired t-test | Vehicle vs. Naltrindole | t(13) = 0.32, p = 0.75 |
| dCA2 Naltrindole | Two-Trial Social Choice (10 min ITI): Sociability Index | Fig. S10E | Paired t-test | Vehicle vs. Naltrindole | t(13) = 1.28, p = 0.22 |
| dCA2 Naltrindole | Two-Trial Social Choice (10 min ITI): Social Recognition Index | Fig. S10F | Paired t-test | **Vehicle vs. Naltrindole** | **t(13) = 2.69, p = 0.02** |
| dCA2 Naltrindole | Two-Trial Social Choice (24 hr ITI): Sociability Index | Fig. 5B | Paired t-test | Vehicle vs. Naltrindole | t(13) = 0.97, p = 0.35 |
| dCA2 Naltrindole | Two-Trial Social Choice (24 hr ITI): Social Recognition Index | Fig. 5C | Paired t-test | **Vehicle vs. Naltrindole** | **t(13) = 4.31, p = 0.0008** |
| dCA2 Naltrindole | NORT Trial 1 Object Discrimination Index | Fig. 5E | Paired t-test | Vehicle vs. Naltrindole | t(13) = 0.55, p = 0.59 |
| dCA2 Naltrindole | NORT Trial 2 Object Discrimination Index | Fig. 5F | Paired t-test | Vehicle vs. Naltrindole | t(13) = 0.39, p = 0.71 |
| dCA2 Naltrindole | Pretraining Chamber Occupancy | Fig. 5H | 2-Way RM ANOVA | Chamber Effect (Social vs. Nonsocial) | F(1,12) = 4.54, p = 0.05 |
|  |  |  |  | Treatment Effect (Vehicle vs. Naltrindole) | F(1,12) = 0.005, p = 0.95 |
|  |  |  |  | Chamber x Treatment Interaction | F(1,12) = 0.03, p = 0.85 |
| dCA2 Naltrindole | Pretraining Chamber Index | Fig. 5I | Unpaired t-test | Vehicle vs. Naltrindole | t(12) = 1.23, p = 0.24 |
| dCA2 Naltrindole | Posttraining Chamber Occupancy | Fig. 5J | 2-Way RM ANOVA | **Chamber Effect (Social vs. Nonsocial)** | **F(1,12) = 6.14, p = 0.03** |
|  |  |  |  | Treatment Effect (Vehicle vs. Naltrindole) | F(1,12) = 0.60, p = 0.45 |
|  |  |  |  | Chamber x Treatment Interaction | F(1,12) = 4.70, p = 0.05 |
| dCA2 Naltrindole | Posttraining Chamber Index | Fig. 5K | Unpaired t-test | **Vehicle vs. Naltrindole** | **t(12) = 2.27, p = 0.04** |
| Gq/DOR Agonist | mCherry+/cFos+ Cell Density (mm<sup>3</sup>) | Fig. S12B | Unpaired t-test | **dCA2 Gq+Veh vs. dCA2 Gq+CNO** | **t(10) = 3.98, p = 0.003** |
| Gq/DOR Agonist | mCherry-/cFos+ Cell Density (mm<sup>3</sup>) | Fig. S12C | Unpaired t-test | **dCA2 Gq+Veh vs. dCA2 Gq+CNO** | **t(10) = 3.99, p = 0.003** |
| Gq/DOR Agonist | Distance Traveled | Fig. S12D | 2-Way RM ANOVA | i.p. Treatment Effect (Vehicle vs. CNO) | F(1,16) = 0.02, p = 0.86 |
|  |  |  |  | i.c. Treatment Effect (DPDPE vs. Vehicle) | F(1,16) = 1.68, p = 0.21 |
|  |  |  |  | i.p. x i.c. Interaction | F(1,16) = 0.11, p = 0.74 |
| Gq/DOR Agonist | Speed | Fig. S12E | 2-Way RM ANOVA | i.p. Treatment Effect (Vehicle vs. CNO) | F(1,16) = 0.03, p = 0.87 |
|  |  |  |  | i.c. Treatment Effect (DPDPE vs. Vehicle) | F(1,16) = 1.68, p = 0.21 |
|  |  |  |  | i.p. x i.c. Interaction | F(1,16) = 0.11, p = 0.74 |
| Gq/DOR Agonist | Two-Trial Social Choice (24 hr ITI): Sociability Trial Investigation Time | Fig. 6D | 3-Way RM ANOVA | **Stimulus Effect (Social vs. Empty)** | **F(1,16) = 115.8, p < 0.0001** |
|  |  |  |  | i.p. Treatment Effect (Vehicle vs. CNO) | F(1,16) = 0.61, p = 0.44 |
|  |  |  |  | i.c. Treatment Effect (DPDPE vs. Vehicle) | F(1,16) = 1.56, p = 0.23 |
|  |  |  |  | Stimulus x i.p. Treatment Interaction | F(1,16) = 1.99, p = 0.29 |
|  |  |  |  | **Stimulus x i.c. Treatment Interaction** | **F(1,16) = 6.35, p = 0.02** |
|  |  |  |  | i.p. Treatment x i.c. Treatment Interaction | F(1,16) = 2.10, p = 0.17 |
|  |  |  |  | Stimulus x i.p. x i.c. Interaction | F(1,16) = 0.98, p = 0.34 |
| Gq/DOR Agonist |  | Fig. 6E | 2-Way RM ANOVA | i.p. Treatment Effect (Vehicle vs. CNO) | F(1,16) = 4.24, p = 0.05 |
|  |  |  |  | i.c. Treatment Effect (DPDPE vs. Vehicle) | F(1,16) = 0.95, p = 0.34 |
|  | Two-Trial Social Choice (24 hr ITI): Sociability Index |  |  | i.p. x i.c. Interaction | F(1,16) = 0.58, p = 0.46 |
| Gq/DOR Agonist | Two-Trial Social Choice (24 hr ITI): Social Recognition Trial Investigation Time | Fig. 6F | 3-Way RM ANOVA | Stimulus Effect (Novel vs. Familiar) | F(1,16) = 0.25, p = 0.62 |
|  |  |  |  | i.p. Treatment Effect (Vehicle vs. CNO) | F(1,16) = 1.53, p = 0.23 |
|  |  |  |  | i.c. Treatment Effect (DPDPE vs. Vehicle) | F(1,16) = 4.13, p = 0.06 |
|  |  |  |  | Stimulus x i.p. Treatment Interaction | F(1,16) = 3.54, p = 0.08 |
|  |  |  |  | Stimulus x i.c. Treatment Interaction | F(1,16) = 0.41, p = 0.53 |
|  |  |  |  | i.p. Treatment x i.c. Treatment Interaction | F(1,16) = 0.97, p = 0.34 |
|  |  |  |  | **Stimulus x i.p. x i.c. Interaction** | **F(1,16) = 53.10, p < 0.0001** |
| Gq/DOR Agonist | Two-Trial Social Choice (24 hr ITI): Social Discrimination Index | Fig. 6G | 2-Way RM ANOVA | i.p. Treatment Effect (Vehicle vs. CNO) | F(1,16) = 0.49, p = 0.49 |
|  |  |  |  | i.c. Treatment Effect (DPDPE vs. Vehicle) | F(1,16) = 2.59, p = 0.12 |
|  |  |  |  | **i.p. x i.c. Interaction** | **F(1,16) = 50.41, p < 0.0001** |
| Gq/DOR Agonist | Pretraining Chamber Occupancy | Fig. 6I | 2-Way RM ANOVA | Chamber Effect (Social vs. Nonsocial) | F(1,31) = 1.50, p = 0.23 |
|  |  |  |  | Group Effect (dCA2-Ctrl,Gq Alone, Agonist, Gq+Agonist) | F(3,31) = 2.97, p = 0.05 |
|  |  |  |  | Chamber x Group Interaction | F(3,31) = 0.50, p = 0.69 |
| Gq/DOR Agonist | Pretraining Chamber Index | Fig. 6J | 1-Way ANOVA | Group Effect (dCA2-Ctrl,Gq Alone, Agonist, Gq+Agonist) | F(3,31) = 1.88, p = 0.15 |
| Gq/DOR Agonist | Posttraining Chamber Occupancy | Fig. 6K | 2-Way RM ANOVA | Chamber Effect (Social vs. Nonsocial) | F(1,31) = 1.94, p = 0.17 |
|  |  |  |  | **Group Effect (dCA2-Ctrl,Gq Alone, Agonist, Gq+Agonist)** | **F(3,31) = 3.72, p = 0.02** |
|  |  |  |  | **Chamber x Group Interaction** | **F(3,31) = 6.91, p = 0.001** |
| Gq/DOR Agonist | Posttraining Chamber Index | Fig. 6L | 1-Way ANOVA | **Group Effect (dCA2-Ctrl,Gq Alone, Agonist, Gq+Agonist)** | **F(3,31) = 6.45, p = 0.002** |

**Table S3.** Summary of statistical analyses and significant post hoc comparisons for cFos labeling experiments, including corresponding figure references, effects/comparisons evaluated, test-statistics and p-values. See Table S4 for significant post hoc comparison p-values. N/A: not applicable; statistical analysis discussed in text but not shown.

| **Experiment** | **Outcome Measure** | **Relevant Figure** | **Statistical Test** | **Effect/Comparison** | **Test Statistic** |
|---|---|---|---|---|---|
| PV+/cFos+ Labeling | dCA2 SRM Normalized Density | Fig. 3F | 1-Way ANOVA | **dCA2 PV+/cFos+ Cell Density - SRM** | **F(2,27) = 10.34, p = 0.0005** |
| PV+/cFos+ Labeling | dCA1 SRM Normalized Density | Fig. 3G | 1-Way ANOVA | dCA1 PV+/cFos+ Cell Density - SRM | F(2,27) = 0.51, p = 0.60 |
| PV+/cFos+ Labeling | dCA2 SPP Normalized Density | Fig. 3H | 2-Way ANOVA | Chamber Effect (Social vs. Nonsocial) | F(1,28) = 0.84, p = 0.37 |
|  |  |  |  | **Day Effect (Day 1 vs. Day 3)** | **F(1,28) = 10.09, p = 0.004** |
|  |  |  |  | **Chamber x Day Interaction** | **F(1,28) = 4.83, p = 0.04** |
| PV+/cFos+ Labeling | dCA1 SPP Normalized Density | Fig. 3I | 2-Way ANOVA | Chamber Effect (Social vs. Nonsocial) | F(1,28) = 3.13, p = 0.08 |
|  |  |  |  | **Day Effect (Day 1 vs. Day 3)** | **F(1,28) = 7.24, p = 0.01** |
|  |  |  |  | Chamber x Day Interaction | F(1,28) = 1.00, p = 0.33 |
| PV+/cFos+ Labeling | dCA2 SRM Raw Density | Fig. S6G | 1-Way ANOVA | dCA2 PV+/cFos+ Density – HCC vs. Novel Place vs. SRM Acquisition | F(2,23) = 2.70, p = 0.08 |
| PV+/cFos+ Labeling | dCA1 SRM Raw Density | Fig. S6H | 1-Way ANOVA | dCA1 PV+/cFos+ Density – HCC vs. Novel Place vs. SRM Acquisition | F(2,23) = 1.35, p = 0.28 |
| PV+/cFos+ Labeling | dCA2 SPP Raw Density | Fig. S7A | 1-Way ANOVA | **dCA2 PV+/cFos+ Density – HCC vs. Novel Place vs. Day 1 Social vs. Day 1 Nonsocial** | **F(3,28) = 6.06, p = 0.003** |
| PV+/cFos+ Labeling | dCA1 SPP Raw Density | Fig. S7B | 1-Way ANOVA | **dCA1 PV+/cFos+ Density – HCC vs. Novel Place vs. Day 1 Social vs Day 1 Nonsocial** | **F(3,28) = 5.05, p = 0.006** |
| PV-/cFos+ Labeling | dCA2 SRM Normalized Density | Fig. S8B | 1-Way ANOVA | **dCA2 PV-/cFos+ Cell Density – SRM** | **F(2,27) = 16.26, p < 0.0001** |
| PV-/cFos+ Labeling | dCA1 SRM Normalized Density | Fig. S8E | 1-Way ANOVA | **dCA1 PV-/cFos+ Cell Density – SRM** | **F(2,27) = 17.03, p < 0.0001** |
| PV-/cFos+ Labeling | dCA2 SRM Raw Density | Fig. S6I | 1-Way ANOVA | **dCA2 PV+/cFos+ Density – HCC vs. Novel Place vs. SRM Acquisition** | **F(2,23) = 45.91, p < 0.0001** |
| PV-/cFos+ Labeling | dCA1 SRM Raw Density | Fig. S6J | 1-Way ANOVA | **dCA1 PV+/cFos+ Density – HCC vs. Novel Place vs. SRM Acquisition** | **F(2,23) = 21.64, p < 0.0001** |
| PV-/cFos+ Labeling | dCA2 SPP Normalized Density | Fig. S8C | 2-Way ANOVA | **Chamber Effect (Social vs. Nonsocial)** | **F(1,28) = 20.50, p = 0.0001** |
|  |  |  |  | Day Effect (Day 1 vs. Day 3) | F(1,28) = 1.67, p = 0.21 |
|  |  |  |  | Chamber x Day Interaction | F(1,28) = 3.53, p = 0.07 |
| PV-/cFos+ Labeling | dCA1 SPP Normalized Density | Fig. S8F | 2-Way ANOVA | Chamber Effect (Social vs. Nonsocial) | F(1,28) = 0.21, p = 0.65 |
|  |  |  |  | **Day Effect (Day 1 vs. Day 3)** | **F(1,28) = 29.63, p < 0.0001** |
|  |  |  |  | **Chamber x Day Interaction** | **F(1,28) = 4.23, p = 0.04** |
| PV-/cFos+ Labeling | dCA2 SPP Raw Density | Fig. S7C | 1-Way ANOVA | **dCA2 PV-/cFos+ Density – HCC vs. Novel Place vs. Day 1 Social vs. Day 1 Nonsocial** | **F(3,28) = 21.15, p < 0.0001** |
| PV-/cFos+ Labeling | dCA1 SPP Raw Density | Fig. S7D | 1-Way ANOVA | **dCA1 PV-/cFos+ Density – HCC vs. Novel Place vs. Day 1 Social vs. Day 1 Nonsocial** | **F(3,28) = 15.69, p < 0.0001** |
| VIP+/cFos+ Labeling | dCA2 SRM Normalized Cell Density | Fig. S11C | 1-Way ANOVA | **dCA2 VIP+/cFos+ Cell Density - SRM** | **F(2,27) = 17.45, p = < 0.0001** |
| VIP+/cFos+ Labeling | dCA1 SRM Normalized Cell Density | Fig. S11D | 1-Way ANOVA | **dCA1 VIP+/cFos+ Cell Density – SRM** | **F(2,27) = 4.73, p = 0.01** |
| VIP+/cFos+ Labeling | dCA2 SPP Normalized Cell Density | Fig. S11E | 2-Way ANOVA | Chamber Effect (Social vs. Nonsocial) | F(1,28) = 3.15, p = 0.08 |
|  |  |  |  | **Day Effect (Day 1 vs. Day 3)** | F(1,28) = 7.37, p = 0.01 |
|  |  |  |  | Chamber x Day Interaction | F(1,28) = 0.71, p = 0.41 |
| VIP+/cFos+ Labeling | dCA1 SPP Normalized Cell Density | Fig. S11F | 2-Way ANOVA | Chamber Effect (Social vs. Nonsocial) | F(1,28) = 0.02, p = 0.88 |
|  |  |  |  | **Day Effect (Day 1 vs. Day 3)** | **F(1,28) = 31.52, p < 0.0001** |
|  |  |  |  | **Chamber x Day Interaction** | **F(1,28) = 11.28, p = 0.002** |

**Table S4.** Summary of significant post hoc comparisons, corresponding with Tables S1, S2, and S3.

| **Experiment** | **Outcome Measure** | **Relevant Figure** | **Post Hoc Test** | **Post Hoc Comparison** | **Adjusted p-value** |
|---|---|---|---|---|---|
| dCA2-Gi DREADD | DSIT Social Discrimination Index – Trial 1 Injections | Fig. 1C | Holm-Šidák Correction | dCA2 Gi+Veh vs. dCA2 Gi+CNO | p < 0.0001 |
|  |  |  |  | dCA2 Ctrl+CNO vs. dCA2 Gi+CNO | p < 0.0001 |
| dCA2-Gi DREADD | DSIT Investigation Time –<br>Trial 1 Injections | Fig. S2A | Holm-Šidák Correction | dCA2 Ctrl+Veh: Trial 1 vs. Trial 2 | p = 0.0006 |
|  |  |  |  | dCA2 Ctrl+CNO: Trial 1 vs. Trial 2 | p = 0.001 |
|  |  |  |  | dCA2 Gi+Veh: Trial 1 vs. Trial 2 | p < 0.0001 |
|  |  |  |  | dCA2 Gi+Veh vs. dCA2 Gi+CNO: Trial 2 | p < 0.0001 |
| dCA2-Gi DREADD | DSIT Investigation Time –<br>Both Trials Injections | Fig. S2B | Holm-Šidák Correction | dCA2 Ctrl+Veh: Trial 1 vs. Trial 2 | p < 0.0001 |
|  |  |  |  | dCA2 Ctrl+CNO: Trial 1 vs. Trial 2 | p < 0.0001 |
|  |  |  |  | dCA2 Gi+Veh: Trial 1 vs. Trial 2 | p = 0.0002 |
|  |  |  |  | dCA2 Gi+Veh vs. dCA2 Gi+CNO: Trial 2 | p = 0.01 |
|  |  |  |  | dCA2 Ctrl+CNO vs. dCA2 Gi+CNO: Trial 2 | p = 0.02 |
| dCA2-Gi | DSIT Discrimination Index – Both Trials Injections | N/A | Holm-Šidák Correction | dCA2 Gi+Veh vs. dCA2 Gi+CNO | p = 0.02 |
|  |  |  |  | dCA2 Ctrl+CNO vs. dCA2 Gi+CNO | p = 0.003 |
| dCA2-Gi DREADD | DSIT Investigation Time –<br>Trial 2 Injections | Fig. S2C | Holm-Šidák Correction | dCA2 Ctrl+Veh: Trial 1 vs. Trial 2 | p = 0.003 |
|  |  |  |  | dCA2 Ctrl+CNO: Trial 1 vs. Trial 2 | p = 0.0004 |
|  |  |  |  | dCA2 Gi+Veh: Trial 1 vs. Trial 2 | p = 0.0001 |
|  |  |  |  | dCA2 Gi+CNO: Trial 1 vs. Trial 2 | p = 0.0008 |
| dCA2-Gi DREADD | NORT Trial 2 Object Investigation Time | N/A | Holm-Šidák Correction | dCA2 Ctrl+Veh: Novel vs. Familiar | p = 0.002 |
|  |  |  |  | dCA2 Ctrl+CNO: Novel vs. Familiar | p = 0.01 |
|  |  |  |  | dCA2 Gi+Veh: Novel vs. Familiar | p = 0.02 |
|  |  |  |  | dCA2 Gi+CNO: Novel vs. Familiar | p = 0.0003 |
| dCA1-Gi DREADD | DSIT Investigation Time | N/A | Holm-Šidák Correction | dCA1 Ctrl+Veh: Trial 1 vs. Trial 2 | p < 0.0001 |
|  |  |  |  | dCA1 Ctrl+CNO: Trial 1 vs. Trial 2 | p = 0.001 |
|  |  |  |  | dCA1 Gi+Veh: Trial 1 vs. Trial 2 | p < 0.0001 |
|  |  |  |  | dCA1 Gi+CNO: Trial 1 vs. Trial 2 | p < 0.0001 |
| dCA1-Gi DREADD | NORT Trial 2 Object Discrimination Index | Fig. 1G | Holm-Šidák Correction | dCA1 Ctrl+CNO vs. dCA1 Gi+CNO | p < 0.0001 |
|  |  |  |  | dCA1 Gi+Veh vs. dCA1 Gi+CNO | p = 0.0001 |
| dCA1-Gi DREADD | NORT Trial 2 Object Investigation Time | N/A | Holm-Šidák Correction | Novel vs. Familiar: dCA1 Ctrl+Veh | p < 0.0001 |
|  |  |  |  | Novel vs. Familiar: Ctrl+CNO | p = 0.0005 |
|  |  |  |  | Novel vs. Familiar: Gi+Veh | p = 0.004 |
|  |  |  |  | Novel vs. Familiar: Gi+CNO | p = 0.04 |
|  |  |  |  | Familiar: Gi+Veh vs. Gi+CNO | p = 0.01 |
|  |  |  |  | Novel: Ctrl+CNO vs. Gi+CNO | p = 0.001 |
| dCA2-Gi DREADD | Two-Trial Social Choice (10 min ITI) – Sociability Investigation Time | N/A | Holm-Šidák Correction | dCA2 Ctrl+CNO: Social vs. Empty | p = 0.01 |
|  |  |  |  | dCA1 Gi+Veh: Social vs. Empty | p = 0.04 |
| dCA2-Gi DREADD | Two-Trial Social Choice (10 min ITI) – Social Discrimination Index | Fig. S3C | Holm-Šidák Correction | dCA2 Ctrl+CNO vs. dCA2 Gi+CNO | p = 0.001 |
|  |  |  |  | dCA2 Gi+Veh vs. dCA2 Gi+CNO | p = 0.001 |
| dCA2-Gi DREADD | Five-Trial Task:<br>Investigation Times | Fig. S4A | Holm-Šidák Correction | Trial 1 vs. Trial 2: dCA2 Ctrl+Veh | p = 0.0001 |
|  |  |  |  | Trial 1 vs. Trial 3: dCA2 Ctrl+Veh | p < 0.0001 |
|  |  |  |  | Trial 1 vs. Trial 4: dCA2 Ctrl+Veh | p < 0.0001 |
|  |  |  |  | Trial 1 vs. Trial 2: dCA2 Ctrl+CNO | p = 0.001 |
|  |  |  |  | Trial 1 vs. Trial 3: dCA2 Ctrl+CNO | p < 0.0001 |
|  |  |  |  | Trial 1 vs. Trial 4: dCA2 Ctrl+CNO | p < 0.0001 |
|  |  |  |  | Trial 1 vs. Trial 4: dCA2 Gi+Veh | p < 0.0001 |
|  |  |  |  | Trial 1 vs. Trial 2: dCA2 Gi+CNO | p < 0.0001 |
|  |  |  |  | Trial 1 vs. Trial 3: dCA2 Gi+CNO | p < 0.0001 |
|  |  |  |  | Trial 1 vs. Trial 4: dCA2 Gi+CNO | p < 0.0001 |
|  |  |  |  | Trial 1 vs. Trial 5: dCA2 Gi+CNO | p < 0.0001 |
|  |  |  |  | Trial 4 vs. Trial 5: dCA2 Ctrl+Veh | p = 0.0001 |
|  |  |  |  | Trial 3 vs. Trial 5: dCA2 Ctrl+Veh | p = 0.004 |
| dCA2-Gi DREADD | Five-Trial Task:<br>T5 vs. T4 Discrimination Indices | Fig. S4D | Holm-Šidák Correction | dCA2 Ctrl+CNO vs. dCA2 Gi+CNO | p = 0.004 |
|  |  |  |  | dCA2 Gi+Veh vs. dCA2 Gi+CNO | p = 0.03 |
| dCA2-Gi DREADD | Five-Trial Task:<br>T5 vs. T4 Discrimination Indices | Fig. S4E | Holm-Šidák Correction | dCA2 Ctrl+CNO vs. dCA2 Gi+CNO | p = 0.04 |
|  |  |  |  | dCA2 Gi+Veh vs. dCA2 Gi+CNO | p = 0.005 |
| dCA2-Gi DREADD | Three-Trial Task:<br>Investigation Times | Fig. S4G | Holm-Šidák Correction | Trial 1 vs. Trial 2: dCA2 Ctrl+Veh | p < 0.0001 |
|  |  |  |  | Trial 1 vs. Trial 3: dCA2 Ctrl+Veh | p = 0.03 |
|  |  |  |  | Trial 1 vs. Trial 2: dCA2 Ctrl+CNO | p < 0.0001 |
|  |  |  |  | Trial 1 vs. Trial 3: dCA2 Ctrl+CNO | p = 0.0003 |
|  |  |  |  | Trial 1 vs. Trial 2: dCA2 Gi+Veh | p < 0.0001 |
|  |  |  |  | Trial 1 vs. Trial 3: dCA2 Gi+Veh | p = 0.008 |
|  |  |  |  | Trial 1 vs. Trial 2: dCA2 Gi+CNO | p = 0.0009 |
|  |  |  |  | Trial 1 vs. Trial 3: dCA2 Gi+CNO | p = 0.0002 |
|  |  |  |  | Trial 3: dCA2 Ctrl+CNO vs. dCA2 Gi+CNO | p = 0.02 |
|  |  |  |  | Trial 3: dCA2 Gi+Veh vs. dCA2 Gi+CNO | p = 0.01 |
| dCA2-Gi DREADD | Three-Trial Task:<br>T1 vs. T3 Discrimination Indices | Fig. S4I | Holm-Šidák Correction | dCA2 Ctrl+CNO vs. dCA2 Gi+CNO | p = 0.01 |
|  |  |  |  | dCA2 Gi+Veh vs. dCA2 Gi+CNO | p = 0.0007 |
| dCA2-Gi DREADD | Posttraining Chamber Occupancy Time (CNO During Training) | Fig. 2F | Holm-Šidák Correction | Social vs. Nonsocial: dCA2 Ctrl+Veh | p = 0.01 |
|  |  |  |  | Social vs. Nonsocial: dCA2 Gi+Veh | p = 0.01 |
|  |  |  |  | Social: dCA2 Gi+Veh vs. dCA2 Gi+CNO | p = 0.009 |
|  |  |  |  | Social: dCA2 Ctrl+CNO vs. dCA2 Gi+CNO | p = 0.03 |
| dCA1-Gi DREADD | Posttraining Chamber Occupancy Time | Fig. 2G | Holm-Šidák Correction | Social vs. Nonsocial: dCA1 Ctrl+CNO | p = 0.03 |
|  |  |  |  | Social vs. Nonsocial: dCA1 Gi+Veh | p = 0.02 |
| dCA2-Gi DREADD | Posttraining Chamber Occupancy Time (CNO During Posttraining) | Fig. S5B | Holm-Šidák Correction | Social vs. Nonsocial: dCA2 Ctrl+Veh | p < 0.0001 |
|  |  |  |  | Social vs. Nonsocial: dCA2 Ctrl+CNO | p = 0.003 |
|  |  |  |  | Social vs. Nonsocial: dCA2 Gi+CNO | p = 0.001 |
| dCA2-Gi DREADD | Posttraining Chamber Index (CNO During Training) | N/A | Tukey’s HSD | dCA2 Ctrl+Veh vs. dCA2 Gi+CNO | p = 0.0007 |
|  |  |  |  | dCA2 Gi+Veh vs. dCA2 Gi+CNO | p = 0.001 |
|  |  |  |  | dCA2 Ctrl+CNO vs. dCA2 Gi+CNO | p = 0.004 |
| dCA2-Gi DREADD | Posttraining Chamber Index (CNO During Posttraining) | N/A | Tukey’s HSD | dCA2 Ctrl+Veh vs. dCA2 Gi+Veh | p = 0.03 |
| dCA2-Gi DREADD | Social Chamber Index<br>(CNO During Training) | Fig. S5C | Tukey’s HSD | dCA2 Ctrl+CNO vs. dCA2 Gi+CNO | p = 0.02 |
|  |  |  |  | dCA2 Gi+Veh vs. dCA2 Gi+CNO | p = 0.003 |
| PV+/cFos+ Labeling | dCA2 SRM Normalized Density | Fig. 3F | Tukey’s HSD | Acquisition vs. Consolidation | p = 0.03 |
|  |  |  |  | Consolidation vs. Retrieval | p = 0.0003 |
| PV+/cFos+ Labeling | dCA2 SPP Normalized Density | Fig. 3H | Tukey’s HSD | Day 1 Social vs. Day 1 Nonsocial | p = 0.03 |
|  |  |  |  | Day 1 Social vs. Day 3 Social | p = 0.002 |
|  |  |  |  | Day 1 Social vs. Day 3 Nonsocial | p = 0.01 |
| PV+/cFos+ Labeling | dCA1 SPP Normalized Density | Fig. 3I | Tukey’s HSD | Day 1 Social vs. Day 3 Social | p = 0.04 |
|  |  |  |  | Day 1 Social vs. Day 3 Nonsocial | p = 0.02 |
| PV+/cFos+ Labeling | dCA2 Novel Place vs. SPP | Fig. S7A | Tukey’s HSD | HCC vs. Day 1 Nonsocial | p = 0.02 |
|  |  |  |  | Novel Place vs. Day 1 Nonsocial | p = 0.002 |
| PV+/cFos+ Labeling | dCA1 Novel Place vs. SPP | Fig. S7B | Tukey’s HSD | HCC vs. Day 1 Nonsocial | p = 0.04 |
|  |  |  |  | Novel Place vs. Day 1 Nonsocial | p = 0.004 |
| PV-/cFos+ Labeling | dCA2 SRM Normalized Density | Fig. S8B | Tukey’s HSD | Acquisition vs. Consolidation | p < 0.0001 |
|  |  |  |  | Acquisition vs. Retrieval | p = 0.0001 |
| PV-/cFos+ Labeling | dCA1 SRM Normalized Density | Fig. S8E | Tukey’s HSD | Acquisition vs. Consolidation | p < 0.0001 |
|  |  |  |  | Acquisition vs. Retrieval | p = 0.0002 |
| PV-/cFos+ Labeling | dCA2 Novel Place vs. SRM | Fig. S6I | Tukey’s HSD | HCC vs. Acquisition | p < 0.0001 |
|  |  |  |  | Novel Apparatus vs. Acquisition | p < 0.0001 |
| PV-/cFos+ Labeling | dCA1 Novel Place vs. SRM | Fig. S6J | Tukey’s HSD | HCC vs. Novel Apparatus | p = 0.0011 |
|  |  |  |  | HCC vs. Acquisition | p < 0.0001 |
| PV-/cFos+ Labeling | dCA2 SPP Normalized Density | Fig. S8C | Tukey’s HSD | Day 1 Social vs. Day 3 Nonsocial | p = 0.002 |
|  |  |  |  | Day 3 Social vs. Day 3 Nonsocial | p = 0.0005 |
| PV-/cFos+ Labeling | dCA1 SPP Normalized Density | Fig. S8F | Tukey’s HSD | Day 1 Social vs. Day 3 Social | p < 0.0001 |
|  |  |  |  | Day 1 Social vs. Day 3 Nonsocial | p = 0.008 |
|  |  |  |  | Day 1 Nonsocial vs. Day 3 Social | p = 0.001 |
| PV-/cFos+ Labeling | dCA2 Novel Place vs. SPP | Fig. S7C | Tukey’s HSD | HCC vs. Day 1 Social | p < 0.0001 |
|  |  |  |  | HCC vs. Day 1 Nonsocial | p < 0.0003 |
|  |  |  |  | Novel Place vs. Day 1 Social | p < 0.0001 |
|  |  |  |  | Novel Place vs. Day 1 Nonsocial | p < 0.005 |
| PV-/cFos+ Labeling | dCA1 Novel Place vs. SPP | Fig. S7D | Tukey’s HSD | HCC vs. Novel Place | p < 0.0001 |
|  |  |  |  | HCC vs. Day 1 Social | p < 0.0001 |
|  |  |  |  | HCC vs. Day 1 Nonsocial | p = 0.0008 |
| Systemic Naltrindole | DSIT – Investigation Time | Fig. 4B | Holm-Šidák Correction | Trial 1 (Novel): Vehicle vs. Naltrindole | p = 0.006 |
|  |  |  |  | Trial 1 (Novel) vs. Trial 2 (Familiar): Vehicle | p < 0.0001 |
|  |  |  |  | Trial 2 (Familiar) Vehicle vs.<br>Trial 1 (Novel) Naltrindole | p = 0.007 |
|  |  |  |  | Trial 2 (Familiar): Vehicle vs. Naltrindole | p = 0.0005 |
| Systemic Naltrindole | SPP Posttraining Occupancy Time | Fig. 4J | Holm-Šidák Correction | Social Chamber: Vehicle vs. Naltrindole | p = 0.03 |
|  |  |  |  | Social vs. Nonsocial: Vehicle | p = 0.0008 |
|  |  |  |  | Nonsocial Chamber: Vehicle vs. Naltrindole | p = 0.02 |
| dCA2 Naltrindole | SPP Posttraining Occupancy Time | Fig. 5J | Holm-Šidák Correction | Social vs. Nonsocial: Vehicle | p = 0.01 |
|  |  |  |  | Nonsocial: Vehicle vs. Naltrindole | p = 0.03 |
| VIP+/cFos+ Labeling | dCA2 SRM Normalized Density | Fig. S11C | Tukey’s HSD | Acquisition vs. Consolidation | p = 0.0002 |
|  |  |  |  | Acquisition vs. Retrieval | p < 0.0001 |
| VIP+/cFos+ Labeling | dCA1 SRM Normalized Density | Fig. S11D | Tukey’s HSD | Acquisition vs. Retrieval | p = 0.01 |
| VIP+/cFos+ Labeling | dCA2 SPP Normalized Density | Fig. S11E | Tukey’s HSD | Day 1 Social vs. Day 3 Nonsocial | p = 0.02 |
| VIP+/cFos+ Labeling | dCA1 SPP Normalized Density | Fig. S11F | Tukey’s HSD | Day 1 Social vs. Day 3 Social | p < 0.0001 |
|  |  |  |  | Day 1 Social vs. Day 3 Nonsocial | p = 0.003 |
|  |  |  |  | Day 3 Social vs. Day 1 Nonsocial | p = 0.002 |
| Gq/ DOR Agonist | Two-Trial Social Choice Task: Sociability Investigation Time | Fig. 6D | Holm-Šidák Correction | Empty vs. Social: Ctrl | p < 0.0001 |
|  |  |  |  | Empty vs. Social: Gq Alone | p = 0.0009 |
|  |  |  |  | Empty vs. Social: Agonist | p = 0.0001 |
|  |  |  |  | Empty vs. Social: Gq+Agonist | p = 0.0004 |
| Gq/DOR Agonist | Two-Trial Social Choice Task: Social Recognition Investigation Time | Fig. 6F | Holm-Šidák Correction | Empty vs. Social: Ctrl | p = 0.005 |
|  |  |  |  | Empty vs. Social: Gq Alone | p = 0.0006 |
|  |  |  |  | Empty vs. Social: Gq+Agonist | p = 0.0008 |
|  |  |  |  | Novel: Ctrl vs. Gq Alone | p = 0.02 |
|  |  |  |  | Novel: Agonist vs. Gq+Agonist | p = 0.001 |
|  |  |  |  | Novel: Ctrl vs. Gq+Agonist | p = 0.006 |
|  |  |  |  | Novel: Gq Alone vs. Gq+Agonist | p = 0.02 |
|  |  |  |  | Familiar: Ctrl vs. Gq Alone | p = 0.01 |
|  |  |  |  | Familiar: Gq Alone vs. Gq+Agonist | p = 0.01 |
| Gq/DOR Agonist | Posttraining Chamber Occupancy | Fig. 6K | Holm-Šidák Correction | Social vs. Nonsocial: dCA2 Ctrl+CNO | p = 0.01 |
|  |  |  |  | Social vs. Nonsocial: Gq Alone | p = 0.004 |
|  |  |  |  | Nonsocial: dCA2 Ctrl+CNO vs. Agonist | p = 0.02 |
|  |  |  |  | Nonsocial: dCA2 Ctrl+CNO vs. Gq+Agonist | p = 0.0006 |
|  |  |  |  | Nonsocial: Gq Alone vs. Gq+Agonist | p = 0.01 |
| Gq/DOR Agonist | Posttraining Chamber Index | Fig. 6L | Tukey’s HSD | dCA2 Ctrl+CNO vs. Gq+Agonist | p = 0.02 |
|  |  |  |  | Gq Alone vs. Agonist | p = 0.01 |
|  |  |  |  | Gq Aone vs. Gq+Agonist | p = 0.008 |

